# Constant-pH Molecular Dynamics of Membrane Lipids with the prosECCo75 Force Field

**DOI:** 10.64898/2026.12.24.776635

**Authors:** Paolo Rossetti, Marius F.W. Trollmann, Rainer A. Böckmann

## Abstract

The protonation state of a lipid depends on its molecular environment, which can itself change upon protonation. Capturing this coupling in atomistic simulations requires transferable parameters for ionizable lipids. Here, we extend the charge-scaled prosECCo75 force field to constant-pH molecular dynamics of phospholipids and free fatty acids using continuous *λ*-dynamics. We derive correction potentials for phosphate, carboxyl, and primary amine groups by thermodynamic integration in water and assess their transferability between lipids with different acyl chains. Without fitting to bilayer titrations, the resulting model reproduces experimental apparent p*K*_a_ values across 17 membrane systems with a root-mean-square error of 0.38 pH units. The simulations attribute membrane-induced shifts in lipid acidity to differences in hydration, hydrogen bonding, and burial of ionizable groups. Conversely, changes in protonation affect membrane phase behavior and water permeation. The simulations reproduce the experimentally observed pH dependence of the phase transition temperature of dipalmitoylphosphatidylcholine/palmitic acid bilayers and reveal how protonation-dependent reorientation of oxidized lipid chains modulates water permeation. The parameterization enables simultaneous sampling of lipid protonation and membrane organization across chemically diverse lipid mixtures, providing an atomistic description of their mutual dependence on pH and membrane composition.

## Introduction

Electrostatic interactions at membrane interfaces regulate the recruitment of peripheral proteins, lateral lipid organization, and membrane curvature [1–5]. For lipids with ionizable groups, these interactions depend on protonation states that are affected by the (local) pH and the molecular environment. Here, the intrinsic 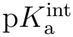 denotes the aqueous reference value used to calibrate a titratable site, whereas the apparent 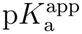 denotes its titration midpoint in a defined membrane under specified conditions. The difference between these values reflects contributions from the interfacial electrostatic potential, hydration, hydrogen bonding, counterion association, and lipid packing [6–9]. Changes in protonation can in turn alter these interactions and reorganize the membrane. This coupling links lipid acid–base equilibria to pH-dependent changes in membrane phase behavior and permeability [10, 11].

In classical molecular dynamics (MD) simulations, the protonation states of lipids are chosen during setup and stay fixed irrespective of changes in their molecular environment. In turn, in constant-pH MD (CpHMD) simulations molecular configurations and protonation states are sampled together. In continuous *λ*-dynamics, an auxiliary coordinate for each titratable site interpolates between its protonated and deprotonated states and evolves alongside the atomic coordinates [12, 13]. Pioneering constant-pH simulations of lipids examined phosphatidic acid in mixed bilayers and oleic acid bilayers [7, 14] using the stocastic titration method [15, 16]. Our recent CpHMD studies connected aminolipid deprotonation to the formation of a hydrophobic core in lipid nanoparticle formulations [8] and quantified how membrane composition changes aminolipid titration and lateral segregation [9]. Its broader application to biologically realistic membranes, however, remains limited by the availability of transferable and systematically validated parameters for ionizable lipids. To address this limitation, we parametrized and studied a diverse set of chemically distinct lipids, including phosphatidic acids (PA), pyrophosphate (PP), phosphoinositides (PI_x_P), free fatty acids (FFAs), phosphatidylserine (PS), phosphatidylethanolamine (PE), oxidized phosphatidylcholine and bis(monoacylglycero)phosphate (BMP). Together, these lipids provide a broad framework for investigating complex lipid mixtures, pH-dependent membrane remodeling, and membrane–biomolecule interactions. An overview of the corresponding headgroup structures is presented in Figure 1.

**Figure 1:**
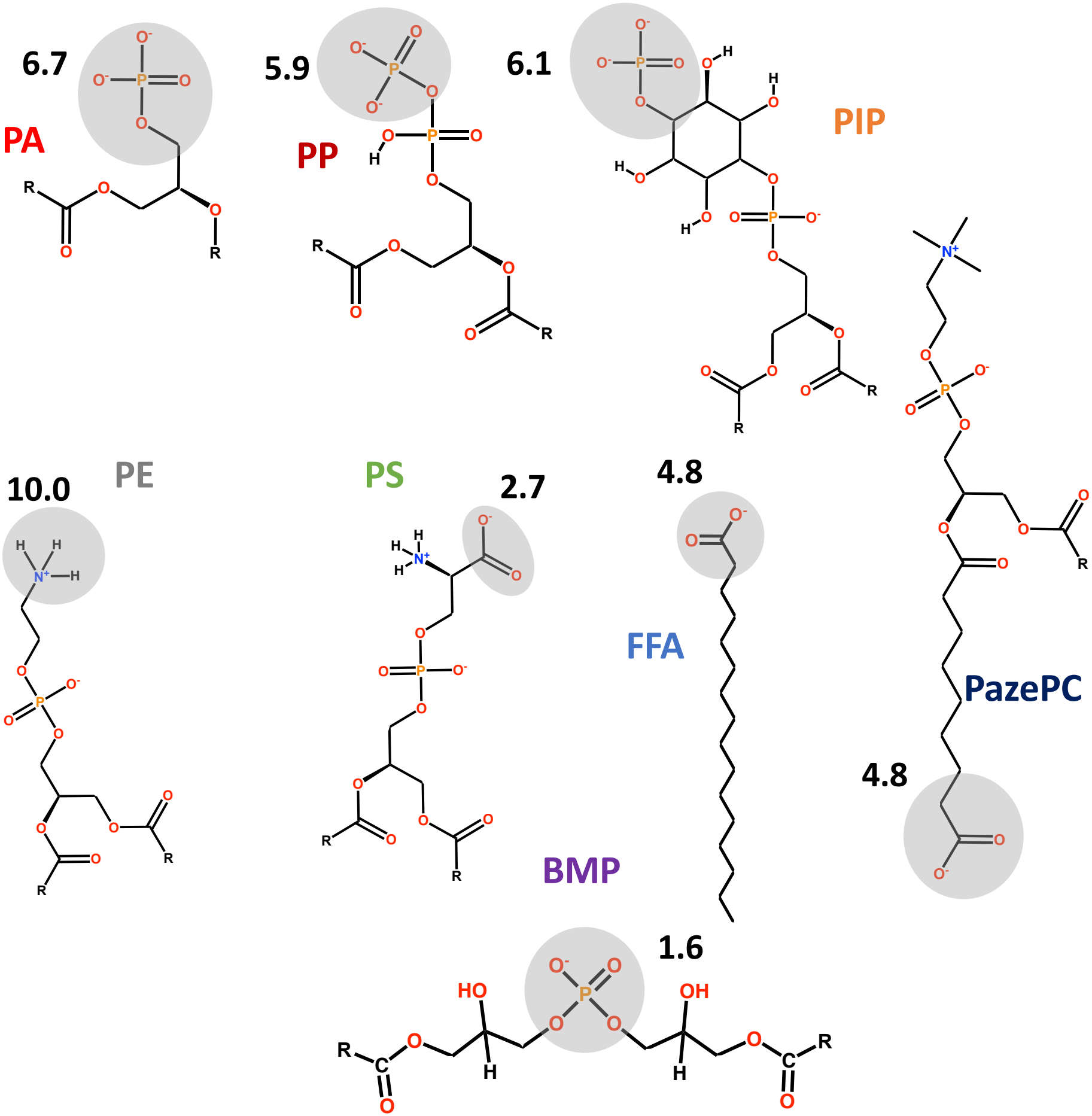
Ionizable groups of the lipids studied by CpHMD. Gray shading marks the titratable sites. The labels give the aqueous reference 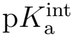 values used for parameterization (Table 3). For phosphate monoesters, these values correspond to the second deprotonation step. All other ionizable sites were held in the protonation states shown. Their aqueous reference 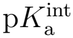 values lie at least about 2.5 pH units outside the range sampled for the corresponding lipid.

The phosphate lipids considered here comprise a phosphatidic acid (1,2-dioleoyl-*sn*-glycero-3-phosphate, DOPA), lysophosphatidic acid (1-acyl-*sn*-glycerol 3-phosphate, LPA), diacylglycerol pyrophosphate (DOPP), and phosphatidylinositol monophosphates (POPI3P, POPI4P, POPI5P). For PA, PP and PIP lipids, we model the second dissociation of the titratable phosphate monoester site, changing the formal charge of that site from −1 to −2. Other ionizable sites remain fixed. The 3,3’ acylated form of Bis(monoacylglycero)phosphate (BMP) was modeled with its phosphate diester group as the titratable site, switching from the protonated neutral form to the deprotonated mono-anionic state.

Carboxyl and primary amine groups extend these comparisons to different acid–base chemistries and locations within the bilayer. PS lipids (DMPS, POPS) present a carboxyl group at the membrane interface, while PE lipids (POPE, DOPE) contribute a titratable primary amine [17]. FFAs (here palmitic, arachidic, arachidonic acids) can bury their carboxyl group upon protonation and move between leaflets, a process that can generate transmembrane pH gradients [18, 19]. The oxidized phospholipid 1-palmitoyl-2-azelaoyl-*sn*-glycero-3-phosphocholine (PazePC) instead carries a terminal carboxyl group on a truncated acyl chain. FFAs and PazePC permit comparisons between mobile and tethered carboxyl groups, linking protonation to the distribution of polar groups within the hydrophobic membrane core.

Accurate titration calculations also require an electrostatic model that describes interactions between charged lipids, ions, and water. We use prosECCo75, a CHARMM36-based force field that approximates electronic screening by scaling charges on ions and charged molecular groups by a factor of 0.75. This treatment improves agreement with experimental ion-binding measurements for lipid membranes and other biomolecules [20]. Combining it with CpHMD requires titration correction potentials calibrated consistently with the charge-scaled protonation states.

Here, we derive these correction potentials by thermodynamic integration in water, validate protonation sampling, and assess parameter transferability between lipids with identical headgroups and different acyl chains. We calculate apparent p*K*_a_ values in 18 membrane systems and compare them with available experimental measurements. The simulations resolve how hydration, hydrogen bonding, and burial of ionizable groups accompany the observed p*K*_a_ shifts. We further test the pH dependence of the phase transition in dipalmitoylphosphatidylcholine (DPPC) bilayers containing palmitic acid [21], building on our earlier analysis of membrane melting [22]. In oxidized membranes, we examine how PazePC protonation couples chain reorientation to water permeation, revealing that increased host-lipid disorder can coincide with fewer water crossings.

## Results

### Benchmarking Lipid Titration in Bilayers

We evaluated the CpHMD parameters for the prosECCo75 force field by calculating apparent p*K*_a_ values of the studied titratable lipids embedded in lipid bilayer systems and comparing them with available experimental estimates (Figure 2 and Table 1).

**Figure 2:**
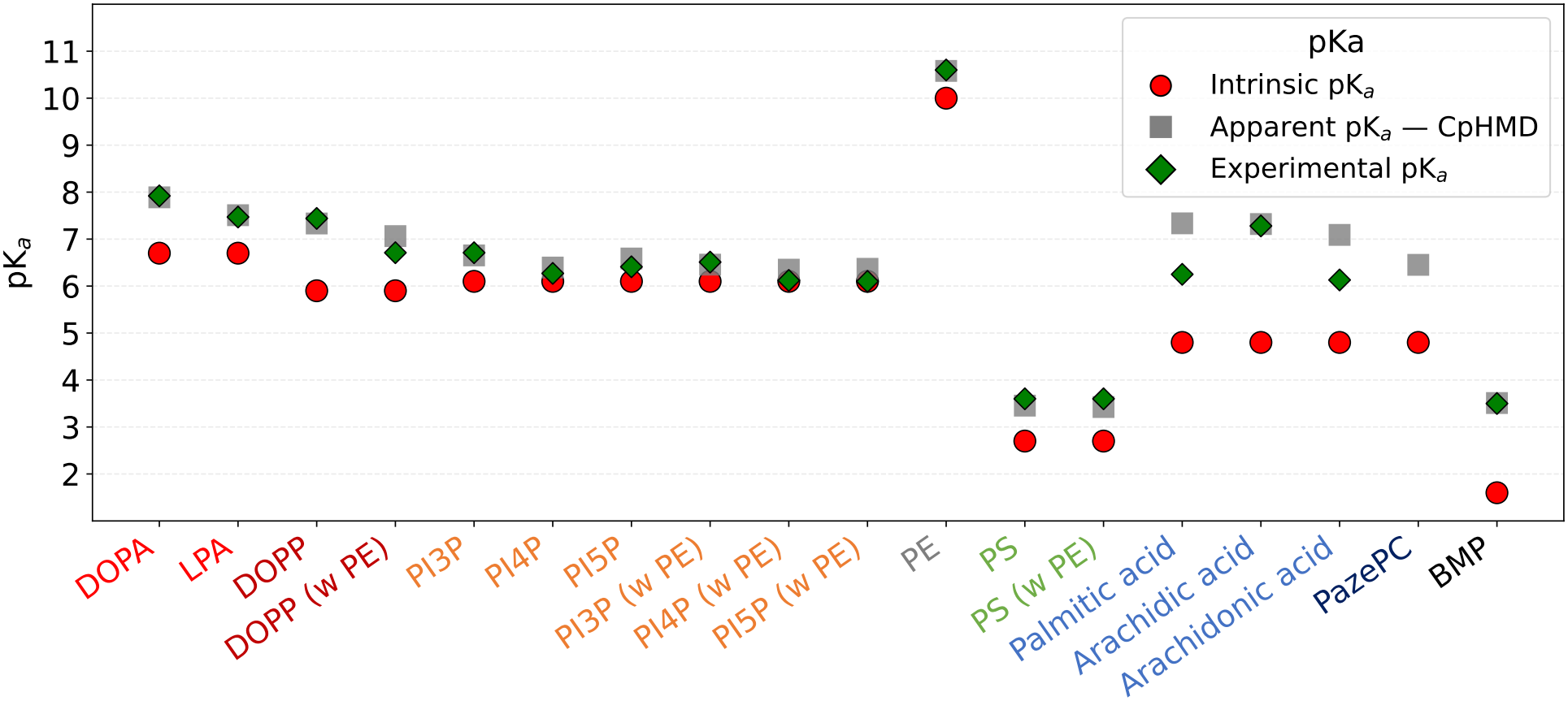
Intrinsic (red circles) and apparent p*K*_a_values, with the latter obtained either from CpHMD simulations (black squares) from this paper, or experiments (green diamonds) from literature, references, including experimental details in Methods section.

**Table 1:** Apparent p*K*_a_ values from CpHMD simulations and experimental reference data. Ratios give mole percentages in the order listed. The first lipid in each simulated mixture is the titration target. An asterisk marks host lipids allowed to titrate. All other host lipids had fixed protonation states. CpHMD uncertainties are 95% confidence intervals. Experimental uncertainties are given as reported. Extensive details regarding experimental techniques, ion composition and other details for the experimental benchmarks are available in Table 4

| **Simulated mixture** | **CpHMD** p*K*<sub>a</sub><sup>app</sup> | **Experimental mixture** | **Reported** p*K*<sub>a</sub> | **Ref.** |
|---|---|---|---|---|
| DOPA/DOPC (10:90) | 7.89 ± 0.01 | DOPA/DOPC (10:90) | 7.92 ± 0.03 | [23] |
| LPA/DOPC (10:90) | 7.51 ± 0.02 | 1-oleoyl-LPA/DOPC (10:90) | 7.47 ± 0.03 | [23] |
| DOPP/DOPC (5:95) | 7.33 ± 0.03 | DOPP/DOPC (5:95) | 7.44 ± 0.02 | [24] |
| DOPP/DOPC/DOPE<sup>*</sup> (5:48:47) | 7.06 ± 0.02 | DOPP/DOPC/DOPE (5:47.5:47.5) | 6.71 ± 0.02 | [24] |
| POPI3P/DOPC (5:95) | 6.65 ± 0.03 | PI3P/DOPC (5:95) | 6.71 ± 0.06 | [25] |
| POPI4P/DOPC (5:95) | 6.39 ± 0.01 | PI4P/DOPC (5:95) | 6.27 ± 0.04 | [25] |
| POPI5P/DOPC (5:95) | 6.59 ± 0.02 | PI5P/DOPC (5:95) | 6.41 ± 0.07 | [25] |
| POPI3P/DOPC/DOPE<sup>*</sup> (5:47:48) | 6.46 ± 0.02 | PI3P (5 mol%) in DOPC/DOPE | 6.51 ± 0.06 | [25] |
| POPI4P/DOPC/DOPE<sup>*</sup> (5:47:48) | 6.35 ± 0.03 | PI4P (5 mol%) in DOPC/DOPE | 6.12 ± 0.02 | [25] |
| POPI5P/DOPC/DOPE<sup>*</sup> (5:47:48) | 6.37 ± 0.04 | PI5P (5 mol%) in DOPC/DOPE | 6.10 ± 0.02 | [25] |
| POPE/POPC (30:70) | 10.58 ± 0.01 | Egg PE/PC (30:70) | 10.6 ± 0.1 | [17] |
| POPS/POPC (14:86) | 3.45 ± 0.02 | Egg PS/PC (14:86) | 3.6 ± 0.1 | [17] |
| POPS/POPE<sup>*</sup>/POPC (15:30:55) | 3.42 ± 0.02 | Egg PS/PE/PC (15:30:55) | 3.6 ± 0.1 | [17] |
| Palmitic acid/DOPC (40:60) | 7.34 ± 0.01 | Palmitic acid/DOPC (40:60) | 6.25 ± 0.07<sup>†</sup> | [19] |
| Arachidic acid/DOPC (40:60) | 7.32 ± 0.01 | Arachidic acid/DOPC (40:60) | 7.28 ± 0.09<sup>†</sup> | [19] |
| Arachidonic acid/DOPC (40:60) | 7.09 ± 0.01 | Arachidonic acid/DOPC (40:60) | 6.13 ± 0.08<sup>†</sup> | [19] |
| PazePC/POPC (30:70) | 6.64 ± 0.02 | PazePC/POPC (30:70) | < 7 | [26–28] |
| BMP (100) | 3.51 ± 0.13 | BMP (100) | ≈ 3.5 | [29] |

Across the 17 systems for which an experimental 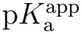 value was available, a mean absolute error (MAE) of 0.23 was obtained (RMSE of 0.38), equivalent to a free energy shift Δ*G* ≈ 1.37 kJ/mol. Notably, the error was very low for phosphate monoester lipids (RMSE of 0.18), whereas larger for FFAs (0.84). For the latter, surface-only 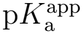 values improved agreement with vesicle electrophoresis experiments (see below, Figure 5A) suggesting some lipid classes and experimental designs may require tailored approaches for improved *wet-to-dry* lab comparison.

The p*K*_a_-shift, i.e. 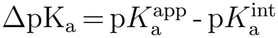, as a measure of to which degree the membrane environment modifies the acidity/basicity of the lipid headgroup, was positive for all 17 investigated systems, and ranged from 0.25 pH units for PI4P in a DOPC/DOPE lipid bilayer to 2.54 pH units for palmitic acid in DOPC. This equates to energy differences ranging from ≈ 1.5 to ≈ 15 kJ/mol. Thus, acidic lipids behaved as weaker acids compared to the fully-solvated infinite dilution counterpart, whereas the only basic lipid (PE) behaved as a slightly stronger base (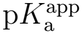 of 10.6 *vs*. 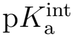 of 10) when inserted in a lipid bilayer system. PE as a host lipid resulted in increased acidity of phosphate lipids, whereas the effect was not significant for PS, highlighting non-universal effects of host-lipids on titratable lipids.

### Hydrogen Bonding and Hydration in PA, LPA, and DGPP

At 10 mol% in DOPC, LPA titrated at a lower pH than DOPA (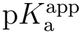 of 7.51 and 7.89, respectively; Figure 3A). The calculated difference of 0.38 pH units was close to the 0.45 pH units measured by NMR [23]. Most hydrogen bonds between LPA groups were intramolecular, and the midpoint of the change in hydrogen bond count was close to the apparent p*K*_a_ (Figure 3B). This correspondence supports the proposed stabilization of the dianionic phosphate by hydrogen bonding to the free glycerol hydroxyl of LPA.

**Figure 3:**
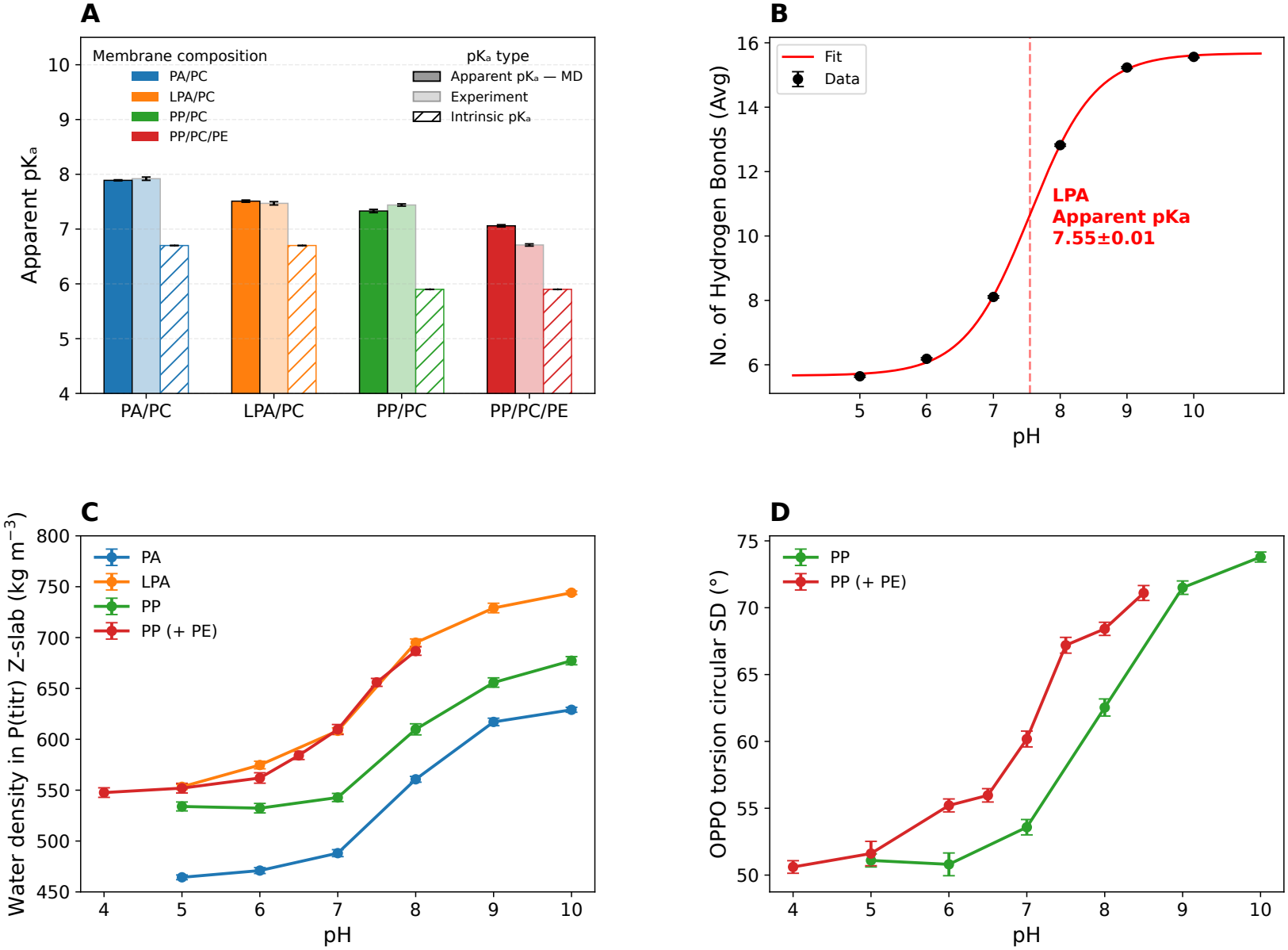
A Apparent p*K*_a_ values obtained from simulations and experimental liposome measurements, together with the intrinsic p*K*_a_ values for PA and PP lipids. B LPA forms hydrogen bonds, predominantly intramolecularly, that stabilize its deprotonated state. Fitting the Henderson-Hasselbalch equation using the number of LPA–LPA hydrogen bonds as the observable yields a similar 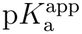 as fitting based on the protonation state. C Water mass density within the *Z*-slab corresponding to the titratable phosphate group, used as a proxy for headgroup hydration, plotted as a function of pH. Error bars represent the SEM calculated using block-averaging. D Circular Standard Deviation of the OPPO pseudo-dihedral in the pyrophosphate group, determines how broad the *anti* conformation peak is in the two systems, at the different pH levels tested. Error bars represent the SEM calculated using block-averaging.

For bilayers containing 5 mol% dioleoyl-DGPP (DOPP), replacing approximately half of the DOPC with DOPE lowered the calculated 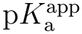 from 7.33 to 7.06 (Figure 2). The decrease of 0.27 pH units was smaller than the 0.73 pH units measured by NMR. Strawn *et al*. [24] proposed that hydrogen bond donation by the protonated amine of DOPE stabilizes the dianionic phosphate.

As pH increased through the titration range, the titratable phosphates shifted toward bulk water relative to the DOPC phosphorus plane, with accordingly increased water density at their depth (SI Figure 58). The resulting increase in solvent exposure (Figure 3C) is consistent with preferential hydration of the dianionic state. For DOPP, the O–P–P–O pseudodihedral favored the *anti* conformation across the pH range in both bilayers (Figures 58 and 59 in the Supporting Information). The angular distribution broadened with increasing pH, and this broadening occurred at lower pH in the presence of DOPE, consistent with the shift in 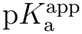 (Figure 3D).

### Phosphate Position and Hydration in Phosphoinositide Titration

The phosphate position on the inositol ring affected both the apparent acidity and the response to DOPE. We simulated PI3P, PI4P, and PI5P at 5 mol% in DOPC and DOPC/DOPE membranes, using the same reference 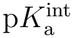 of 6.1 for all three isomers. In DOPC, the calculated 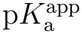 values were 6.65, 6.39, and 6.59, respectively, reproducing the experimental order PI3P*>*PI5P*>*PI4P (Fig. 4 A). Adding DOPE lowered these values by 0.19, 0.04, and 0.22 pH units. The smaller response of PI4P and the larger responses of PI3P and PI5P agree with the trends measured by NMR in multilamellar vesicles [25].

**Figure 4:**
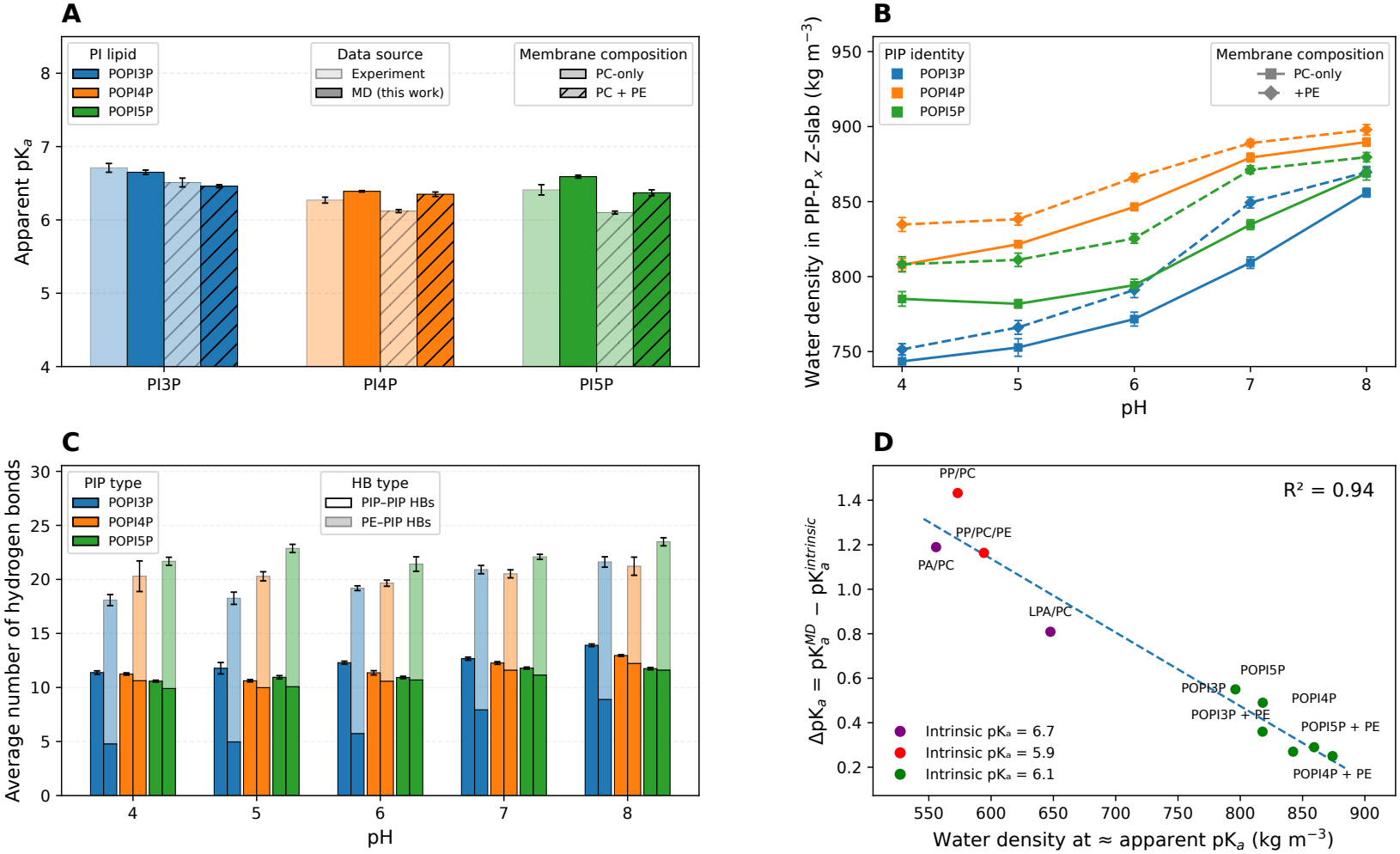
A Comparison between 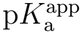 values estimated from CpHMD simulations and 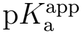values measured in liposomes by Owusu-Kwarteng *et al*. [25], PIxP always at 5%, host lipids are either DOPC (PC) or 1:1 ratio of DOPE and DOPC (PC+PE); B Water mass density at the Z-slab corresponding to the titratable Phosphate group, as a proxy of headgroup hydration, plotted along the pH values, C Average number of PIP-PIP and PIP-PE hydrogen bonds during the simulations, error bars calculated using bootstrapping from the HB number distribution; D Correlation between the water mass density at the Z-slab corresponding to the titratable Phosphate group and the p*K*_a_ shift (defined as 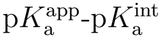 from our simulations), water density is a proxy of headgroup hydration and the p*K*_a_ shift determines how much the titratable group in the membrane has become less acidic (all positive values) compared to its fully solvated counterpart

**Figure 5:**
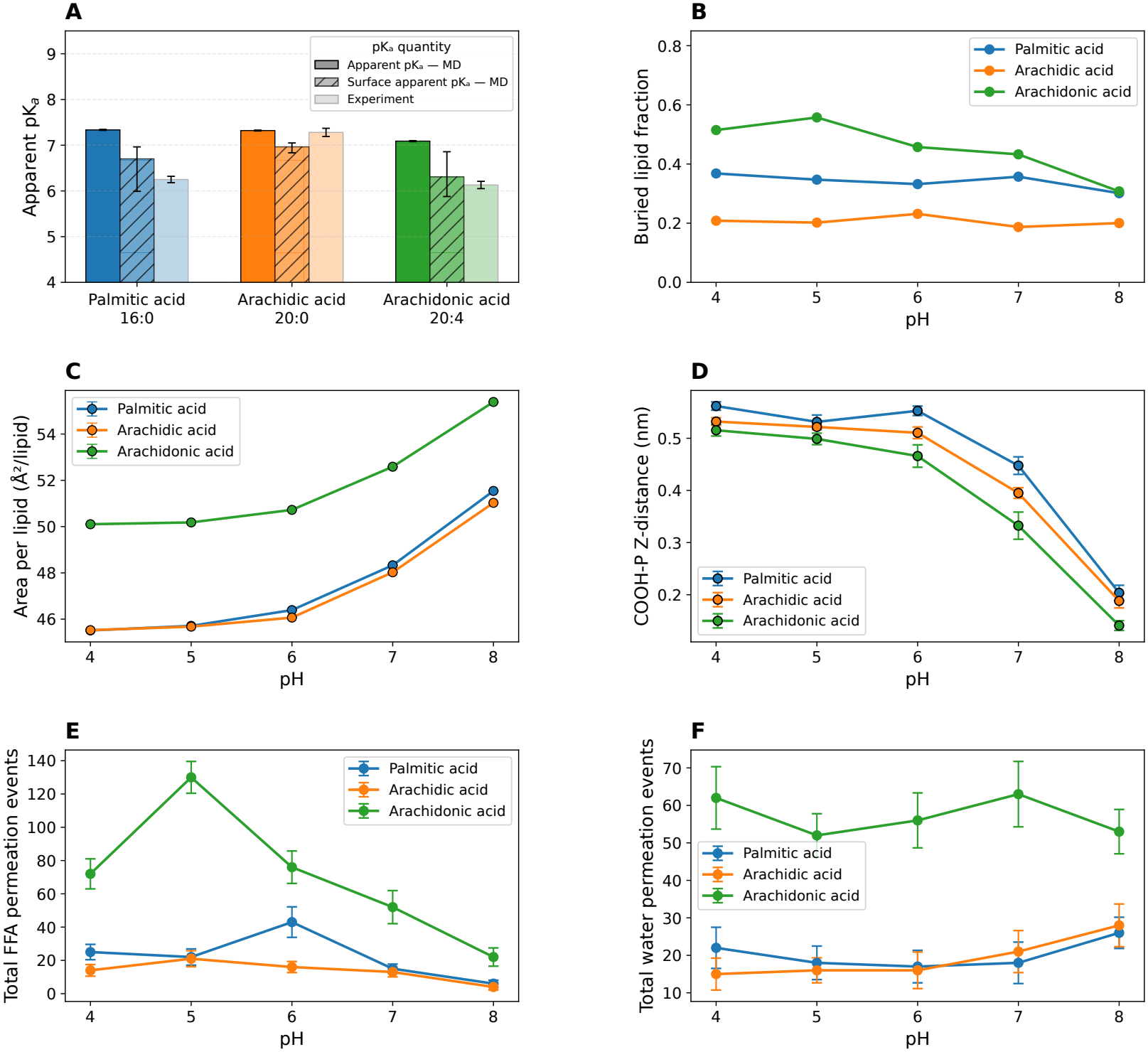
A Apparent p*K*_a_ values obtained from simulations including either all or only surface exposed titratable sites compared to the experimental GUV measurements from Pashkovskaya *et al*. [19]. B Fraction of poorly solvent-accessible (i.e., buried) FFAs with carboxylic acid headgroups within ±1.5 nm of the membrane center. The surface 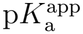is calculated from the remaining lipid fraction (i.e., 1-buried lipid fraction);C Average area per lipid, defined as the membrane surface area divided by the number of lipids (DOPC and FFAs) in one leaflet. D Distance along the membrane normal between the FFA carboxylic acid carbon and the DOPC phosphorus atom, derived from the mass density profile. E FFA and F water permeation events during the final 950 ns of the simulations. Error bars in D, E, F represent the SEM obtained from block averaging the simulation data.

These differences in acidity were associated with differences in phosphate hydration. We quantified solvent exposure using the water mass density in the membrane-normal slab containing the titratable phosphate group (Fig. 4 B). PI4P occupied a region with water density approaching that of bulk water, consistent with its small shift from the reference 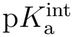. PI3P was the least hydrated isomer and exhibited the largest shift. Increasing pH enhanced phosphate hydration and displaced the titratable group toward the aqueous phase (SI Fig. 62). Near their respective 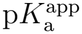, adding DOPE increased hydration more strongly for PI3P and PI5P than for PI4P, paralleling the differences in their 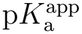 shifts.

The inositol orientation provides a structural connection between phosphate position and solvent exposure. Analysis of the ring tilt and twist angles [30] showed that PI3P sampled the largest changes in orientation upon addition of DOPE (SI Figs. 63-66). The twist angle, elegantly compared to the roll of a plane by Li *et al*. [30], maximizes phosphate solvent exposure: envisioning PIPs inositol ring as an airplane, PI4P lies over the central body and does not require roll, whereas PI3P and PI5P lie toward opposite wingtips and require the plane to roll, in order to increase solvent exposure.

Hydrogen-bond counts showed little systematic variation with pH (Fig. 4 C). Hydrogen bonds within individual PIP headgroups predominated over those between PIP molecules, and their numbers were similar across the three isomers. Adding DOPE introduced PIP–PE contacts. For PI4P and PI5P, these contacts formed without a corresponding decrease in PIP hydrogen bonding. For PI3P, their formation coincided with fewer intramolecular hydrogen bonds, consistent with the larger change in its sampled headgroup conformations.

Interestingly, across the phosphate-containing lipids analyzed, the shift ΔpK_a_ (defined as 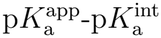) linearly decreased with increasing water density in the membrane-normal slab containing the titratable phosphate group at 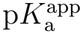, with a correlation coefficient *R*^2^ = 0.94 (Fig. 4 D). This correlation is consistent with increased solvent exposure stabilizing the more highly charged, deprotonated state. The correlation reflects coupled changes in headgroup position, hydration, and protonation.

### Titration of the PE Amine and the PS Carboxyl Group

For POPE at 30 mol% in POPC, the primary amine exhibited a 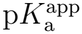 of 10.58 ± 0.01, close to the experimental value of 10.6 ± 0.1 [17] (Fig. 2). The upward shift of 0.58 pH units from the reference 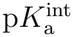 of 10.0 indicates stabilization of the protonated amine in the membrane. Below 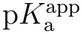, the amine formed more than one hydrogen bond per group on average (SI Fig. 67). Fitting the pH dependence of this hydrogen-bond count yielded a 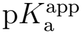 of 10.8 (SI Fig. 68), linking amine protonation to the formation of these contacts.

The PS carboxyl group showed little dependence on host composition. POPS at 14 mol% in POPC yielded a 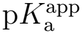 of 3.45 ± 0.02, compared with 3.42 ± 0.02 in a mixture containing 15 mol% POPS, 30 mol% POPE, and 55 mol% POPC. Both values were slightly below the experimental value of 3.6±0.1 reported for PS in PC and PC/PE vesicles [17]. The simulated values correspond to upward shifts of approximately 0.7 pH units from the reference 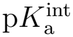 of 2.7.

POPE significantly altered the PS environment: The PS carboxyl group became more hydrated and formed hydrogen bonds with POPE (SI Figs. 70 and 71). The ternary membrane also exhibited a smaller average area per lipid and greater PS acyl-chain order, particularly at pH 2–4 (SI Figs. 69 and 72). These concurrent changes suggest that increased headgroup hydration and tighter lipid packing may make compensating contributions to PS protonation, accounting for the weak dependence of its 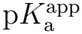 on host composition.

### Free Fatty Acid Titration and Burial in the Bilayer

We investigated the titration of palmitic (C16:0), arachidic (C20:0), and arachidonic acid (C20:4, four *cis* double bonds) at 40 mol% in DOPC. These compositions correspond to those used by Pashkovskaya *et al*. [19] to examine the effects of FFA chain length and unsaturation. The whole-bilayer 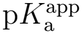 values of palmitic and arachidic acid were nearly identical, at 7.34 and 7.32, respectively, whereas the experiments showed an increase with chain length. Polyunsaturation lowered the 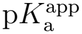, although the difference between arachidic and arachidonic acid was only 0.23 pH units, compared with the experimentally reported difference of 1.15 pH units.

Substantial FFA burial in the membrane core was observed. The surface 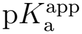 determined by excluding buried, predominantly protonated molecules from the titration analysis is expected to more closely reproduce the p*K*_a_ determined from GUV *ζ*-potential measurements [19]. Palmitic acid exhibited a surface 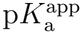 of 6.74, compared with the experimental value of 6.25, i.e. 0.60 pH units below the whole-bilayer 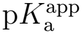. Arachidic acid had the highest surface 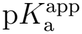, at 6.97 (experimental value 7.28), while arachidonic acid had the lowest, at 6.31 (experimental value 6.13).

Arachidonic acid exhibited the largest buried fraction, followed by palmitic acid, while arachidic acid showed the smallest fraction (Fig. 5 B). The buried fraction of arachidonic acid decreased markedly with increasing pH, whereas those of the saturated FFAs remained largely unchanged. For all FFAs, increasing deprotonation was accompanied by expansion of the average area per lipid (Fig. 5 C).

Carboxyl-group depth plays a central role in the protonation mechanism proposed by Pashkovskaya *et al*. [19]. We therefore measured the separation between the dominant interfacial carboxyl-density peak and the DOPC phosphate plane, excluding the smaller buried population. Upon deprotonation, this separation decreased by approximately 0.35 nm for all three FFAs, with arachidonic acid showing the smallest separation at pH 8 (Fig. 5 D). Protonation-resolved density profiles showed that protonated carboxyl groups occupied deeper positions, while carboxylates are localized at or just below the phosphate plane (SI Figs. 83-85). Membrane-normal position and the *λ* coordinate were strongly correlated near the 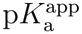 (SI Fig. 86).

Arachidonic acid showed the largest numbers of FFA translocation and water permeation events (Fig. 5 E,F), consistent with its larger buried population. For all three FFAs, the average number of water molecules within 0.5 nm of the carboxyl carbon of buried molecules increased from approximately 2.7 at pH 4 to 3.7 at pH 8 (SI Figs. 79 and 80). During FFA translocation, the carboxyl groups were weakly hydrated (SI Fig. 81). Nevertheless, most permeating water molecules contacted FFA carboxyl groups during passage through the membrane core (SI Fig. 82). These observations suggest that buried, protonated FFAs facilitate water permeation by providing polar ‘bridges’ within the hydrophobic core rather than co-permeating with water molecules themselves.

The calculated FFA flip-flop rates ranged from 0.033 to 0.53 *µ*s^−1^, comparable to those obtained in previous atomistic simulations of protonated oleic acid (0.2–0.3 *µ*s^−1^) [31] and docosahexaenoic acid (0.2–1.3 *µ*s^−1^) [32]. The calculated free energy barriers for FFA translocation ranged from 3.7 to 5.7 kcal mol^−1^, encompassing the barrier of 4.2 kcal mol^−1^ reported for protonated oleic acid in POPC [31].

Replacing one-third of the DOPC with cholesterol (40 mol% DOPC, 40 mol% FFA, and 20 mol% cholesterol) lowered the 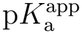 of palmitic, arachidic, and arachidonic acids by 0.15, 0.07, and 0.12 pH units, respectively. Despite these small shifts in protonation equilibria, cholesterol markedly reduced water permeation in all three bilayers (SI Fig. 87) and, to a lesser extent, FFA flip-flop (SI Fig. 88).

### pH-Dependent Melting of DPPC/Palmitic Acid Bilayers

Palmitic acid alters lipid packing and increases the phase-transition temperature of DPPC [21, 33]. For bilayers containing 10 mol% palmitic acid, the experimental melting temperatures (*T*_*m*_) are approximately 318.7 K, 318.5 K, 317.9 K, and 315.3 K at pH 5.1, 7.0, 8.0, and 9.0, respectively [21]. These values exceed the melting temperature of approximately 314 K for pure DPPC [21, 22, 34].

We estimated *T*_*m*_ from CpHMD simulations in which the bilayers were cooled from 333 K to 303 K at 0.1 K ns^−1^. Fitting Eq. 1 to the acyl-chain order parameter ⟨*S*_*CC*_⟩, averaged across 10 replicas, yielded melting temperatures of 320.2 K, 318.8 K, 317.0 K, and 316.4 K at the corresponding pH values (Fig. 6 A,C). The simulations reproduced the overall decrease in *T*_*m*_ with increasing pH, with deviations from experiment of 0.3–1.5 K. Fits to the average area per lipid yielded similar transition temperatures (Fig. 6 B,C).

**Figure 6:**
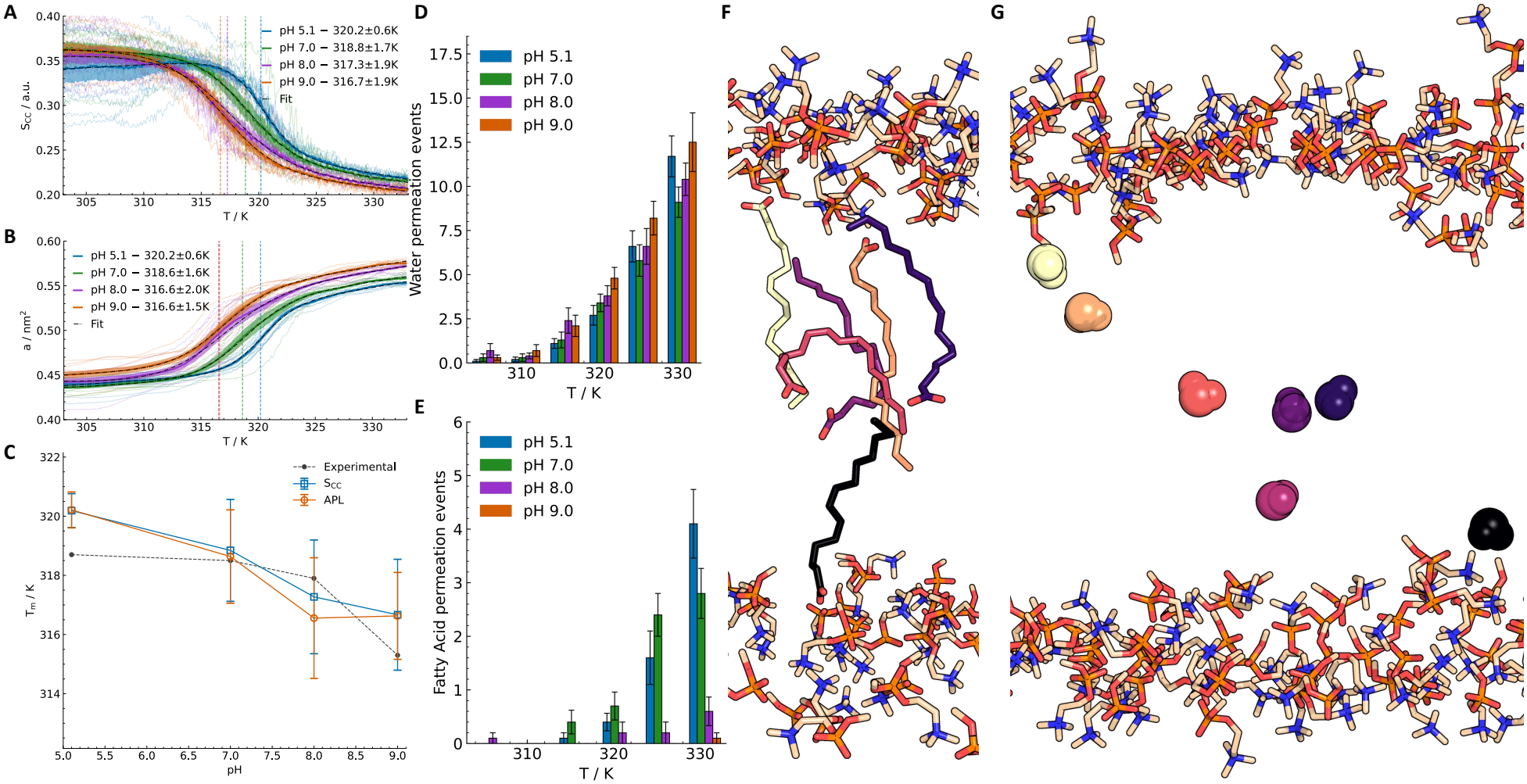
A Average S_CC_ order parameters and B area per lipid of 10:90 mol% palmitic acid:DPPC membranes as a function of temperature in the simulated annealing simulations, shown for each pH level. Individual replica curves are shown with reduced opacity; bold curves denote the average across 10 replicas, with shaded areas representing the standard error of the mean. Melting temperatures (T_m_), fitted using Eq. 1, are given in the plot legends with their 95 % confidence intervals estimated by bootstrapping entire simulations replicas (*N* = 50,000 resamples) and are reported symmetrically around the fitted values. C T_m_ values derived from either the order parameter or average area per lipid as a function of pH, compared with the experimental values reported by Fernandez *et al*. [21]. Average number of D water and E Palmitic acid permeation events (see Materials and Methods) for each pH level. Each trajectory was divided into six blocks; for each block, the number of permeation events and the mean temperature were computed. Error bars denote the standard error of the mean across 10 replicas. Representative snapshots of a F fatty acid and G water permeation event.

The fraction of deprotonated palmitic acid increased with pH, consistent with the 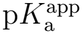 of 7.33 obtained at 333 K for 10 mol% palmitic acid in DPPC. This value closely matches the 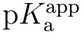 of 7.34 obtained for 40 mol% palmitic acid in DOPC at 298 K. Both membranes were fluid under the conditions used for these titrations, despite differences in host composition, FFA concentration, and temperature.

Water permeation increased at higher pH, while its pH dependence became less pronounced at temperatures well above *T*_*m*_ (Fig. 6 D). Palmitic acid flip-flop increased with temperature and retained a pronounced pH dependence, with the largest number of events observed at pH 5.1 (Fig. 6 E). Water permeation and FFA flip-flop provide molecular mechanisms invoked in models of fatty-acid-facilitated proton transport, including water-mediated proton transport and FFA-coupled proton pathways [35].

### PazePC Chain Reversal and Water Permeation

PazePC was simulated at 30 mol% in its non-oxidized precursor POPC. Fitting the fraction of deprotonated molecules yielded a 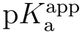 of 6.64±0.02 (Fig. 7 A), consistent with experimental evidence describing PazePC as predominantly anionic in bilayers near neutral pH [26–28]. Fits to the average APL and azelaoyl-chain order parameter yielded 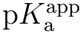 values between approximately 6.3 and 7.0 (Fig. 7 B,C), linking the structural response to protonation.

**Figure 7:**
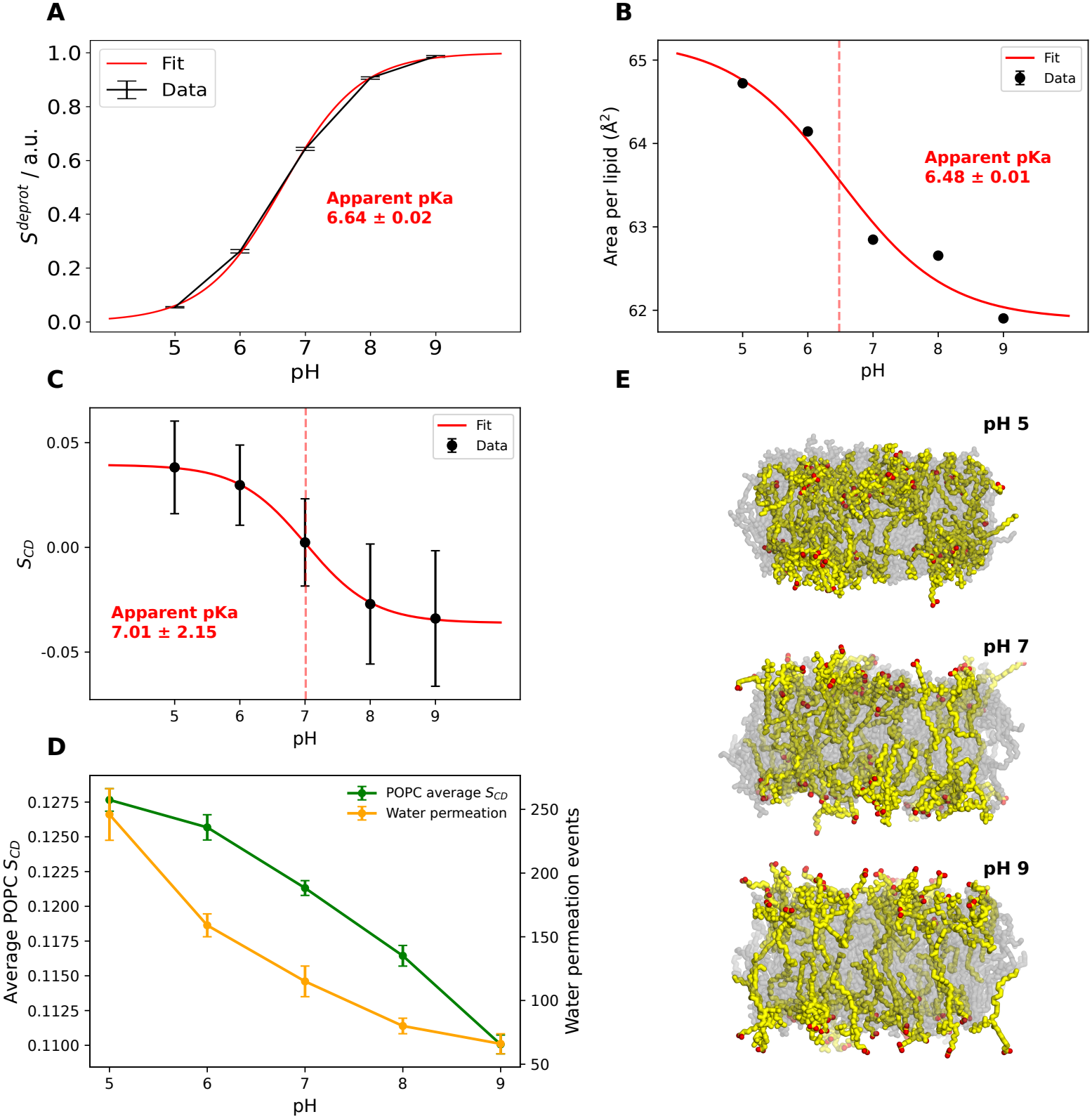
pH dependence of PazePC protonation, membrane structure, and water permeation in bilayers containing 30 mol% PazePC and 70 mol% POPC. A Fraction of deprotonated PazePC molecules (*S*^deprot^) as a function of pH. B Average area per lipid (APL). C Average *S*_CD_ of the PazePC azelaoyl chain. Fits in panels A–C include fitted 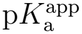 with 95% confidence intervals. D Average *S*_CD_ of the POPC acyl chains and the number of water permeation events during the final 990 ns. Error bars indicate the SEM calculated by block averaging. E Representative snapshots at pH 5, 7, and 9. PazePC is shown in yellow, its carboxyl oxygen atoms are red, and POPC is shown in semitransparent gray. The carboxylic group undergoes a pronounced change in localization, from predominantly buried at pH 5 to approximately parallel to the membrane surface at pH 7 and fully protruding toward the solvent at pH 9.

Deprotonation was accompanied by reversal of the azelaoyl chain, allowing the carboxyl group to protrude into the aqueous phase. The carboxyl group was predominantly buried at pH 5, approximately at the membrane surface at pH 7, and extended toward the solvent at pH 9 (Fig. 7 E). This rearrangement coincided with a decrease in APL and an approximately 30% reduction in the area compressibility modulus (Fig. 7B and SI Fig. 94). POPC acyl chains also became less ordered with increasing pH (Fig. 7 D). The simultaneous decrease in APL and chain order is consistent with azelaoyl-chain reversal reducing lipid occupancy of the membrane core.

Water permeation decreased as the membrane became less ordered (Fig. 7 D). This behavior was associated with changes in protonation density of the carboxyl groups and changes in their hydration (SI Figs. 96 and 97). At acidic pH, buried carboxyl groups may provide polar contacts that facilitate water passage through the hydrophobic core. Their displacement toward the aqueous interface upon deprotonation reduces the availability of these contacts. Water crossings nevertheless occurred at every pH studied. For comparison, pure POPC showed 28 permeation events, whereas a bilayer containing 30 mol% of the aldehyde oxidized lipid PoxnoPC (hosted by POPC) showed 64 water permeation events during 1 *µ*s of simulation, a level similar to de-protonated PazePC but lower compared to protonated PazePC.

Replacing part of the host POPC with cholesterol, giving a 30:40:30 mol% PazePC:POPC: cholesterol mixture, reduced water permeation (Median across ph values: 16 events, maximum 17 events at pH 5) even below the pure POPC benchmark. The 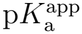 shifted modestly downward to 6.47 ± 0.03, indicating a smaller effect on titration than on water permeation.

To examine the contribution of the nonoxidized chain linkage, we simulated azelaoyl-PAF in a corresponding POPC mixture. In this lipid, the ester linkage of the nonoxidized chain is replaced by an ether linkage. Its 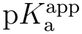 of 6.45 ± 0.02 was 0.19 pH units below that of PazePC, consistent with a possible contribution from the ester carbonyl to stabilization of the protonated carboxyl group. Indeed PazePC formed approximately two carboxyl–carbonyl hydrogen bonds across the 60 oxidized lipids on average at pH 5 and 6, suggesting that this contribution is weak.

We next examined PGPC (1-palmitoyl-2-glutaryl-sn-glycero-3-phosphocholine), an oxidation product of PAPC that is an abundant component of the extracellular leaflets of plasma membranes [36, 37]. Its shorter oxidized chain places the terminal carboxyl group closer to the glycerol backbone. PGPC exhibited a lower 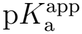 of 5.87±0.02 (SI Fig. 99) and reduced water permeation under both acidic and neutral-to-basic conditions (SI Fig. 102). The reduced permeation is consistent with the shorter chain having less conformational freedom to position its carboxyl group deep within the membrane.

### BMP Titration and Bilayer Expansion

Bis(monoacylglycero)phosphate (BMP) is an anionic lipid of late endosomes and lysosomes. We simulated pure bilayers of 3,3^*′*^-BMP containing two oleoyl chains per lipid to compare their titration behavior with the experiments of Tsubone *et al*. [29]. The calculated 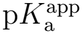 of 3.51 ± 0.13 (Figure 8A) agreed with the experimental value of 3.5. No salt was added to the simulations, and the experimental *ζ*-potential measurements were performed in Milli-Q water. Similarly to phosphate monoester lipids, deprotonation coincides with increased headgroup hydration, shown by the water density at the corresponding membrane slab shown in Figure 8 B. Extrapolating the linear relationship shown in Figure 4 D between headgroup hydration and 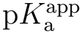 shifts yields a water density 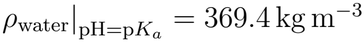, in very good agreement with Figure 8 B.

**Figure 8:**
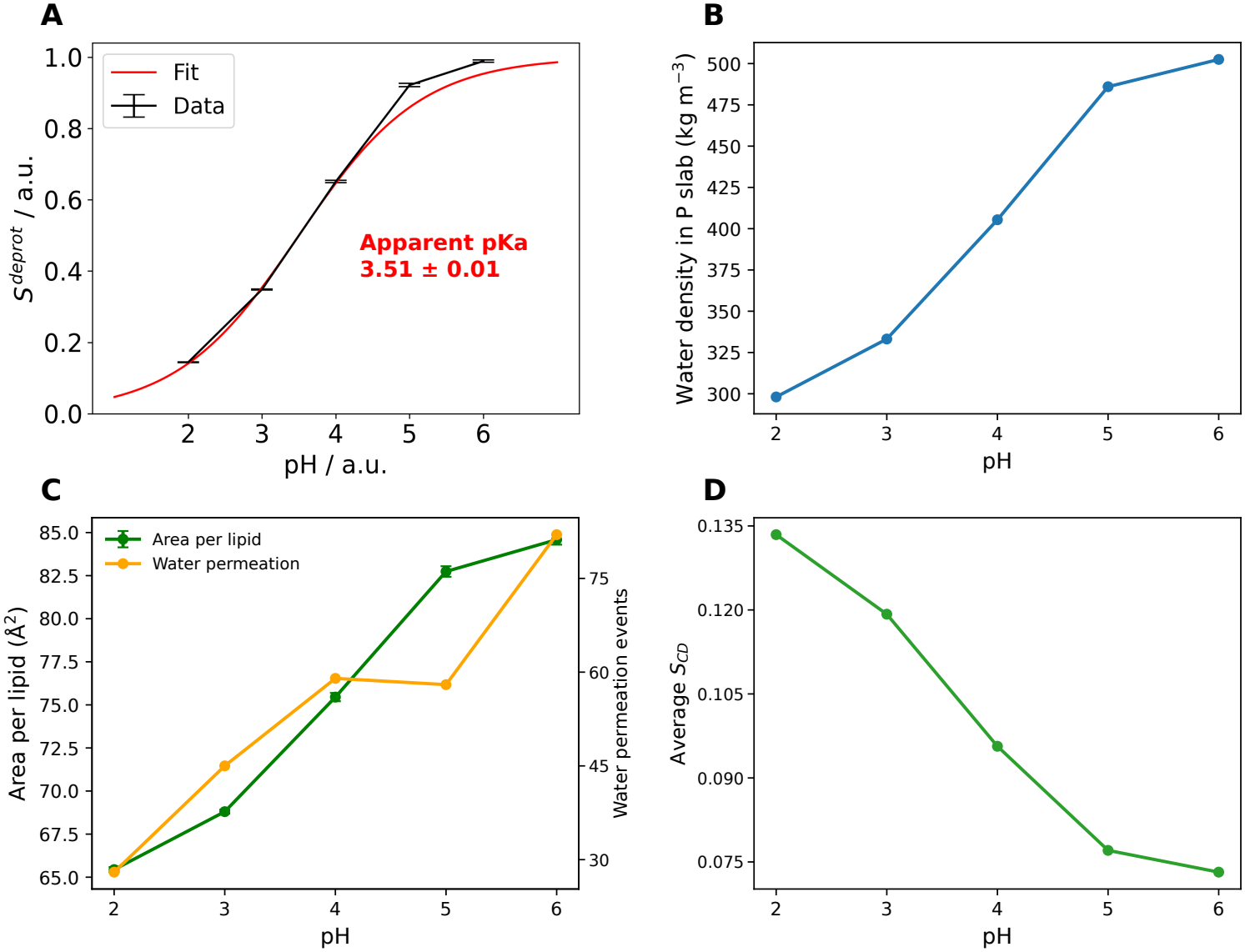
pH dependence of lipid protonation, hydration, bilayer structure, and water permeation in a pure 3,3^*′*^-BMP bilayer. A Fraction of deprotonated BMP molecules (*S*^deprot^, black) and fitted titration curve (red), yielding a 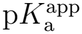 of 3.51. B Water mass density at the depth of the titratable phosphate diester groups. C Average area per lipid (green, left axis) and number of water permeation events (orange, right axis). D Deuterium order parameter (*S*_CD_) averaged over both oleoyl chains of BMP. Progressive deprotonation of BMP is accompanied by increased phosphate hydration, bilayer expansion, reduced acyl chain order, and increased water permeation.

BMP deprotonation was accompanied by pronounced bilayer expansion. The average APL increased from approximately 65 Å^2^ at pH 2, where BMP was predominantly protonated, to above 80 Å^2^ at pH 6 (Figure 8 C). The membrane remained in the fluid phase throughout the investigated pH range, consistent with Laurdan GP experiments [29] (BMP acyl chain order in Figure 8 D). The extent of area per lipid (APL) expansion also agrees well with Langmuir monolayer experiments, which reported a 9% increase in APL between pH 4.5 and 7.4. In our simulations, we observed an approximately 7% increase in APL between the interpolated value at pH 4–5 and that at pH 6. The titration curve indicates that deprotonation is nearly complete by pH 6 (Figure 8 A), suggesting that the APL is likely to plateau at higher pH values. Water permeation also increased with pH, consistent with deprotonation promoting looser lipid packing and facilitating water passage through the bilayer.

## Discussion

The CpHMD simulations reproduced the apparent acidity of phosphate groups across eleven bilayer systems with an RMSE of 0.17 pH units (Table 1). This agreement extends across chemically distinct headgroups, including phosphate monoesters, pyrophosphates, and the phosphate diester of BMP. The sensitivity of the model to the molecular environment of the titratable group is particularly evident for the phosphoinositides. Despite identical aqueous reference 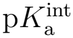 values, the simulations reproduced the experimental order of their 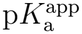 values in DOPC (PI3P *>* PI5P *>* PI4P) and their distinct responses to the addition of DOPE [25]. These differences in acidity reflect the influence of phosphate position and headgroup orientation on solvent exposure.

Across the phosphate lipids, increased hydration of the titratable group correlated with smaller shifts in p*K*_a_ relative to the aqueous reference (*R*^2^ = 0.94, Fig. 4 D). This observation extends our earlier findings for ionizable aminolipids in lipid nanoparticles, where increased solvent exposure favored protonation [8, 9, 38]. In both lipid classes, hydration favors the more highly charged state. The coupling between protonation and solvent exposure is reciprocal. Deprotonation increases the affinity of phosphate groups for water and promotes their displacement toward the aqueous phase, further stabilizing the dianionic state.

Hydrogen bonding and lipid packing modulate this relationship. The lower 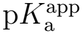 of LPA relative to DOPA supports the proposed stabilization of the dianionic phosphate by an intramolecular hydrogen bond to the free glycerol hydroxyl [23]. Intermolecular hydrogen bonding with PE has been proposed to account for the increased acidity of DOPP in PE-containing membranes [24]. The simulations reproduced the direction of this effect but underestimated its magnitude (0.27 versus 0.73 pH units). Such differences between host membranes provide a particularly sensitive test of the force field because the aqueous reference 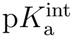 cancels. For PS, increased hydration and hydrogen bonding upon addition of POPE coincided with tighter lipid packing. These opposing contributions may account for the weak dependence of PS protonation on membrane composition.

Protonation favors burial of the neutral FFA carboxyl group in the hydrophobic membrane core. Palmitic and arachidonic acids exhibited the largest buried fractions and the largest deviations from experiment across all 17 systems (Table 1). Restricting the titration analysis to surface-exposed molecules reproduced the experimental order of FFA acidity and reduced the RMSE for the three FFAs from 0.84 to 0.35 pH units. This improved agreement is consistent with the sensitivity of *ζ*-potential measurements to interfacial charge, as the *ζ* potential reflects the electrostatic potential at the shear plane [39]. The distinction between surface charge and the overall degree of protonation also applies to the interpretation of experimental p*K*_a_ values of ionizable lipids in lipid nanoparticles [8, 38].

Burial of protonated FFAs also facilitates their translocation between membrane leaflets. The calculated flip-flop rates agree with previous atomistic simulations [31, 32] but exceed estimates from vesicle acidification experiments by several orders of magnitude [18, 40, 41]. Differences in FFA concentration, membrane composition, and the experimental observable complicate a quantitative comparison. Moreover, the present CpHMD model describes protonation equilibria without explicit proton transfer and therefore cannot directly predict the kinetics of transmembrane proton transport.

The agreement between simulated and experimental shifts in the phase transition temperature of DPPC/palmitic acid bilayers provides an independent test of the coupling between lipid protonation and membrane packing. The decrease in *T*_*m*_ with increasing pH suggests that protonated palmitic acid preferentially stabilizes the ordered phase. The magnitude of this effect is sufficient to induce a phase transition at constant temperature. At 318 K, for example, both the simulated and experimental transition temperatures predict an ordered bilayer at pH 5.1 and a fluid bilayer at pH 9.0 (Fig. 6 C) [21].

PazePC shares with FFAs the ability to bury its protonated carboxyl group, although its attachment to the glycerol backbone restricts translational motion. The calculated 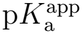 of 6.64 ± 0.02 is consistent with the pH-dependent binding of cytochrome *c* and basic drugs to PazePC-containing assemblies [26, 27] and with NMR evidence for deprotonated PazePC at physiological pH [28]. Mendes Ferreira *et al*. [42], however, inferred nearly complete protonation from NMR measurements on multilamellar samples. Their lower water content, approximately 27 water molecules per lipid compared with 45 in our simulations, may contribute to this discrepancy.

Previous simulations with fixed protonation states predicted reversal of the azelaoyl chain upon deprotonation [42]. Our simulations establish the pH dependence of this rearrangement and its consequences for water permeation. Between pH 5 and 9, the number of water crossings decreased by approximately 70% despite increasing disorder of the POPC acyl chains. The FFA simulations suggest a molecular explanation for this observation. Most permeating water molecules contacted a carboxyl group during passage through the hydrophobic core. Reversal of the azelaoyl chain removes such polar groups from the membrane interior. The lower water permeation observed for PGPC, whose shorter oxidized chain limits penetration of the terminal carboxyl group into the bilayer core, supports this interpretation.

In pure BMP bilayers, deprotonation likewise reduced acyl chain order, but water crossings nearly tripled between pH 2 and 6. The accompanying increase in area per lipid agrees qualitatively with experimental observations of pH-dependent BMP packing [29]. The opposite responses of BMP and PazePC demonstrate that acyl chain order alone is insufficient to predict water permeation. Both lipid packing and the availability of polar groups within the hydrophobic core contribute to the free energy cost of water passage.

In the bilayers studied here, the 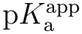 values of DOPA, LPA, DOPP, and the FFAs were within 0.5 pH units of physiological pH 7.4. Even modest pH changes may therefore alter their charge states and interactions with neighboring lipids. Local acidification toward pH 6.5 would additionally favor protonation of the phosphoinositides and PazePC, whereas the protonation states of the PE amine and PS carboxyl group should remain largely unchanged. Such differences in lipid acidity provide a molecular mechanism by which local pH variations could selectively modulate membrane electrostatics, packing, and phase behavior.

The present extension of atomistic CpHMD to chemically diverse membrane lipids enables the prediction of lipid protonation equilibria without prior knowledge of their composition-dependent 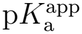 values. The accuracy achieved across different membrane environments and the transferability of correction potentials among lipids sharing the same headgroup support the application of these parameters to more complex lipid mixtures. Changes in lipid packing and membrane curvature during membrane remodeling processes such as budding and fusion may shift lipid protonation equilibria. The resulting changes in lipid charge may, in turn, promote or hinder further remodeling. By simultaneously sampling lipid protonation and membrane structure, CpHMD allows this reciprocal coupling to be investigated at atomic resolution.

## Methods

### Thermodynamic integration

Thermodynamic integration (TI) was used to determine polynomial coefficients necessary to balance out any intrinsic force field bias towards either the de- or -protonated state [13], following the procedure described by Trollmann *et al*. [43].

A protonated lipid and one buffer particle were placed in a water box containing 0.15 M Na^+^Cl^-^. One lipid reference atom was restrained at the box center, and the buffer particle was restrained at the origin, maintaining a separation greater than 3 nm. The lipid reference atom was P1 for pyrophosphate lipids, C1 for FFAs, and P for the other lipids. Restraining a single atom preserved the lipid’s internal conformational freedom. Energy minimization proceeded until the maximum force fell below 1,000 kJ mol^−1^ nm^−1^ or 5,000 steps were reached. This was followed by 10 ps of NVT equilibration and 10 ps of NPT equilibration. TI trajectories were run for 600 ns with *λ* fixed at values from −0.10 to 1.10 in increments of 0.05, resulting in a total of 25 simulations. At each value *λ*_*i*_, we calculated the mean potential derivative, 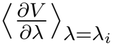. An eighth-order polynomial was fitted to the resulting mean forces to compensate for the intrinsic force-field bias toward either the protonated or deprotonated state of the molecule. The resulting coefficients were subsequently used in the membrane simulations. Transferability to substantially different temperatures can be assessed using the validation procedure described below.

### Coefficient validation

The TI-derived coefficients were validated using ten independent replicas of 300ns in length. Each system contained one lipid and three buffer particles in water with 0.15 M Na^+^Cl^-^, without positional restraints. The pH was set to the lipid’s reference 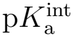. Importantly, no barrier was applied between the protonated and deprotonated states while edge barriers defined by *V* ^*bias*^(*λ*) confined the *λ* coordinate. Successful compensation of the force-field contribution was assessed by an approximately uniform *λ* distribution between 0 and 1. Where deviations persisted, the correction potential was refined by reweighting, following Jansen *et al*. [44].

### Coefficient cross-validation

Transferability was assessed between lipids with identical headgroups but different acyl chains. For example, coefficients derived and validated for DMPA were applied to DOPA, and the validation procedure was repeated for the target lipid. At least one lipid pair was examined for each headgroup type. POPS and arachidonic acid required additional reweighting of the coefficients transferred from DMPS and palmitic acid, respectively. Table 2 lists the coefficient sources and subsequent refinements.

**Table 2:** Sources of the CpHMD polynomial coefficients. TI denotes thermodynamic integration, and CV denotes transfer followed by cross-validation using coefficients from the lipid given in parentheses. Reweighting indicates subsequent refinement by Boltzmann inversion.

| **Lipid** | **Coefficient source** | **Reweighting** |
|---|---|---|
| DMPA | TI | No |
| DOPA | CV (DMPA) | No |
| POPP | TI | No |
| DOPP | CV (POPP) | No |
| POPI3P | TI | No |
| POPI4P | TI | No |
| POPI5P | TI | No |
| DMPS | TI | Yes |
| POPS | CV (DMPS) | Yes |
| POPE | TI | No |
| DOPE | CV (POPE) | No |
| Palmitic acid | TI | No |
| Arachidic acid | CV (Palmitic acid) | No |
| Arachidonic acid | CV (Palmitic acid) | Yes |
| PazePC | TI | Yes |
| Azelaoyl-PAF | CV (PazePC) | No |
| PGPC | CV (PazePC) | Yes |
| BMP | TI | No |

### Bilayer simulations with constant-pH

Lipid bilayers were constructed using CHARMM-GUI [45], with 100 lipids per leaflet. For PS, PIP, and BMP, the lipid protonation states were modified by adding one proton to the carboxyl group of PS, the phosphate monoester of PIP, or the phosphate diester of BMP. This modification was performed using a custom Python script that used a minimized structure of the corresponding protonated lipid as a reference. The systems were first neutralized and buffer particles were added in a number given by (2*n* × 0.75) + 1, where *n* is the number of titratable sites, using the `phbuilder neutralize` command [44]. The `phbuilder` `genparams` routine was then used to generate the input files for constant-pH molecular dynamics (CpHMD) simulations.

The bilayers were energy-minimized using the steepest-descent algorithm until the maximum force fell below 1000 kJ mol^−1^ nm^−1^. A short NPT equilibration (10 ps) was subsequently performed with a timestep of 2 fs while keeping the *λ*-coordinates fixed to allow water–water and water–lipid contacts to relax. The titration input files were generated using the `create_titration.py` script.

The GROMACS molecular dynamics parameters followed standard CHARMM36 settings, consistent with the derivation of the prosECCo75 force field from CHARMM36. van der Waals interactions were smoothly switched off between 1.0 and 1.2 nm. Short-range electrostatic interactions were calculated using a 1.2 nm cutoff, with long-range electrostatics treated using the particle mesh Ewald (PME) method. Pressure was controlled using the c-rescale barostat (with *τ* =5 ps) with semi-isotropic coupling. Temperature was maintained using the v-rescale thermostat (with *τ* =0.5 ps), with separate coupling groups for the membrane and solvent. The *λ*-coordinates were updated every 500 steps (1 ps). The lipid protonation barrier was set to 7.5 kJ mol^−1^, following recommended constant-pH simulation practices [46] and consistent with our previous study of ionizable aminolipids [9]. The bilayer titration simulations were carried out over 4-6 pH values (centered around the expected 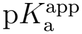), using 1 replica per pH value, with a simulation time of 1 *µ*s per replica.

### CpHMD parameterization of prosECCo75

Combining CpHMD with prosECCo75 required parameterization of the buffer particles used to maintain charge neutrality. Their Lennard-Jones parameters, *σ* and *ϵ*, were taken from the modified CHARMM36m force field of Aho *et al*. [13]. The buffer charge limits of −0.5 *e* and 0.5 *e* were retained because the accelerated weight histogram (AWH) calculations underlying the corresponding correction potentials used TIP3P water [46].

The buffer’s force-field contribution, Δ*G*^MM^(*λ*), was calibrated by TI in water containing 0.15 M Na^+^Cl^-^ at 298 K. Two buffer particles were placed at the box center and origin and restrained with harmonic potentials with a force constant of 1,000 kJ mol^-1^ nm^-2^. Parameterization and validation followed the procedures described above. A seventh-order polynomial was fitted to obtain the coefficients *P*^prosECCo75^ (Fig. 9).

**Figure 9:**
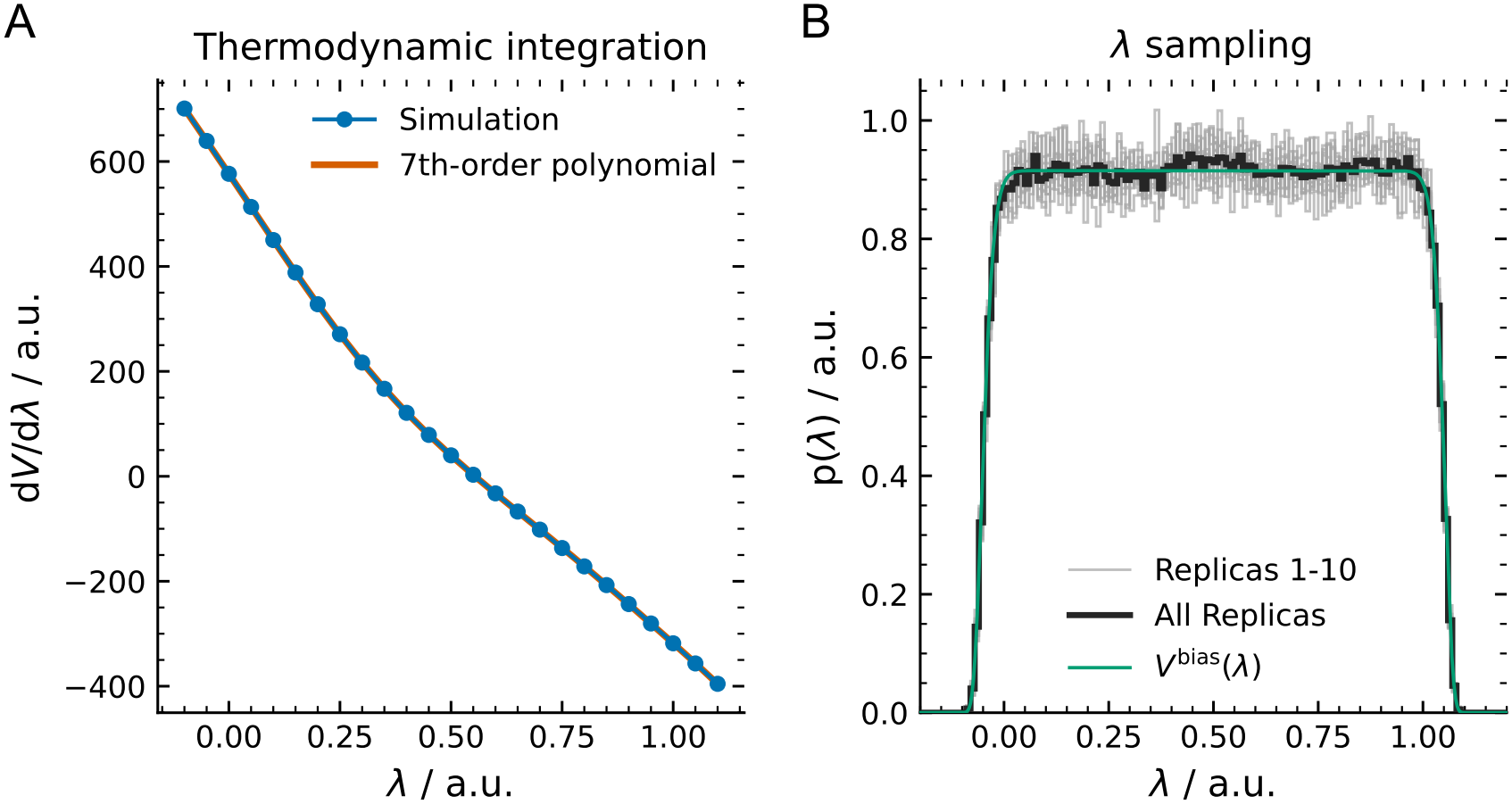
A Seventh-order polynomial fit to the mean potential derivatives from buffer-particle TI. B Distribution of the *λ* coordinate in validation simulations using the *P*^*prosECCo*75^ polynomial coefficients.

### Intrinsic p*K*_a_

Table 3 lists the aqueous reference 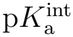 values used to calibrate the titratable groups shown in Fig. 1. Reference values for additional ionizable sites were considered when assigning their fixed protonation states. The phosphate diester has a reference p*K*_a_ of approximately 1.6 [10]. The PS primary amine has a reference p*K*_a_ of approximately 9.8 [47], while the PS/PE/PC system was simulated only up to pH 7. For pyrophosphate, the reference p*K*_a_ for the dianionic-to-trianionic transition is approximately 8.2 [48], 2.3 pH units above the monoanionic-to-dianionic transition modeled here.

**Table 3:** Aqueous reference 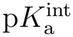 values used for CpHMD calibration. The corresponding chemical structures are shown in Fig. 1.

| **Chemical group** | **Reference** p*K*<sub>a</sub><sup>int</sup> | **Lipid** | **Reference** |
|---|---|---|---|
| Phosphate monoester p*K*<sub>a2</sub> | 6.7 | PA | [48] |
| Pyrophosphate p*K*<sub>a2</sub> | 5.9 | PP | [48] |
| Inositol monophosphate, equatorial phosphate p*K*<sub>a2</sub> | 6.1 | PIP | [49–51] |
| Phosphate diester | 1.6 | BMP | [52] |
| Primary amine | 10.0 | PE | [17, 52] |
| Carboxylic acid | 2.7 | PS | [53] |
| Carboxylic acid | 4.8 | FFA/PazePC | [54] |

### Experimental apparent p*K*_a_ reference data

Quantitative experimental reference 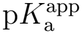 values were obtained from multilamellar lipid vesicles (MLVs), small unilamellar vesicles (SUVs), and large unilamellar vesicles (LUVs). Table 4 lists the lipid compositions, measurement technique, and added electrolytes. PazePC was assessed qualitatively using binding and NMR evidence from micellar and bilayer systems. All systems contained only monovalent cations at concentrations well below 0.2 M, suggesting that ion binding should have only a minor effect on the measured 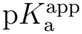 values.

**Table 4:** Experimental systems and reference data used for comparison with the CpHMD simulations. Mixture ratios are mole percentages. MAS denotes magic-angle spinning, NMR nuclear magnetic resonance, EPR electron paramagnetic resonance, and FQ fluorescence quenching. C_9_Q^+^ is a paramagnetic amphiphile used to measure membrane surface potentials [55]. PazePC references provide indirect evidence concerning protonation through protein or drug binding and NMR measurements. For the FFA systems, simulations contained 0.04 M Na^+^Cl^-^ to match the sodium concentration of experiments containing 0.02 M Na_2_SO_4_.

| **Experimental system** | **Benchmark** p*K*<sub>a</sub> | **Technique** | **Vesicles** | **Added electrolyte** | **Reference** |
|---|---|---|---|---|---|
| DOPA/DOPC (10:90) | 7.92 ± 0.03 | <sup>31</sup>P MAS NMR | MLVs | 0.10 M NaCl | [23] |
| 1-oleoyl-LPA/DOPC (10:90) | 7.47 ± 0.03 | <sup>31</sup>P MAS NMR | MLVs | 0.10 M NaCl | [23] |
| DOPP/DOPC (5:95) | 7.44 ± 0.02 | <sup>31</sup>P MAS NMR | MLVs | 0.10 M NaCl | [24] |
| DOPP/DOPC/DOPE (5:47.5:47.5) | 6.71 ± 0.02 | <sup>31</sup>P MAS NMR | MLVs | 0.10 M NaCl | [24] |
| PI3P/DOPC (5:95) | 6.71 ± 0.06 | <sup>31</sup>P MAS NMR | MLVs | 0.10 M NaCl | [25] |
| PI4P/DOPC (5:95) | 6.27 ± 0.04 | <sup>31</sup>P MAS NMR | MLVs | 0.10 M NaCl | [25] |
| PI5P/DOPC (5:95) | 6.41 ± 0.07 | <sup>31</sup>P MAS NMR | MLVs | 0.10 M NaCl | [25] |
| PI3P (5 mol%) in DOPC/DOPE | 6.51 ± 0.06 | <sup>31</sup>P MAS NMR | MLVs | 0.10 M NaCl | [25] |
| PI4P (5 mol%) in DOPC/DOPE | 6.12 ± 0.02 | <sup>31</sup>P MAS NMR | MLVs | 0.10 M NaCl | [25] |
| PI5P (5 mol%) in DOPC/DOPE | 6.10 ± 0.02 | <sup>31</sup>P MAS NMR | MLVs | 0.10 M NaCl | [25] |
| Egg PE/PC (30:70) | 10.6 ± 0.1 | EPR (C<sub>9</sub>Q<sup>+</sup>) | SUVs | 0.10 M NaCl | [17] |
| Egg PS/PC (14:86) | 3.6 ± 0.1 | EPR (C<sub>9</sub>Q<sup>+</sup>) | SUVs | 0.05 M NaCl | [17] |
| Egg PS/PE/PC (15:30:55) | 3.6 ± 0.1 | EPR (C<sub>9</sub>Q<sup>+</sup>) | SUVs | 0.10 M NaCl | [17] |
| Palmitic acid/DOPC (40:60) | 6.25 ± 0.07 | ζ-potential | LUVs | 0.02 M Na<sub>2</sub>SO<sub>4</sub> | [19] |
| Arachidic acid/DOPC (40:60) | 7.28 ± 0.09 | ζ-potential | LUVs | 0.02 M Na<sub>2</sub>SO<sub>4</sub> | [19] |
| Arachidonic acid/DOPC (40:60) | 6.13 ± 0.08 | ζ-potential | LUVs | 0.02 M Na<sub>2</sub>SO<sub>4</sub> | [19] |
| PazePC-containing systems | Qualitative | NMR, FQ | different | – | [26–28, 42] |

### Phase Transition Temperature

A bilayer containing 10 mol% palmitic acid and 90 mol% DPPC was generated with CHARMM-GUI. The recommended equilibration protocol comprised NVT and NPT stages at 333 K with progressively reduced restraints on lipid headgroup positions and improper dihedrals defining chiral centers. No salt was added.

The membrane was simulated for 200 ns at 333 K at each of four pH values, 5.1, 7.0, 8.0, and 9.0. Ten cooling trajectories per pH were initiated from snapshots at 80 ns, 85 ns, 90 ns, 95 ns, 100 ns, 180 ns, 185 ns, 190 ns, 195 ns, and 200 ns. Lipid *λ* coordinates were rounded to 0 or 1 to initialize the corresponding protonation states, and buffer-particle *λ* coordinates were reset to 0.5. Sodium counterions were added to compensate for the resulting net lipid charge.

Each trajectory was cooled from 333 K to 303 K over 300 ns at 0.1 K ns^−1^. Five trajectories per pH used a single temperature-coupling group, and five coupled the membrane and solvent separately. The two coupling schemes yielded comparable transition temperatures. The transition temperature *T*_*m*_ was estimated by fitting the average area per lipid to a sigmoidal function following Sun and Böckmann [22],

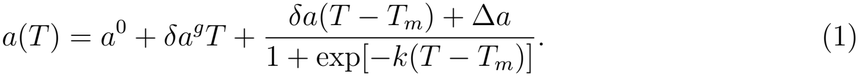

Here, *a* is the area per lipid, *T* is temperature, *δa*^*g*^ is the slope of the area per lipid with temperature in the gel phase, and *a*^0^ is its extrapolated intercept at 0 K. The fluid-phase slope is *δa*^*g*^ + *δa*, Δ*a* is the separation between the extrapolated gel- and fluid-phase lines at *T*_*m*_, and *k* controls the transition steepness. The same functional form was used to fit the average acyl-chain order parameter, with the coefficients interpreted for that observable.

### Permeation

Water permeation was quantified by dividing each frame into three regions bounded by the mean positions of the glycerol C2 atoms in the two phospholipid leaflets. Water molecules were assigned labels +1 above the upper boundary, −1 below the lower boundary, and 0 between the boundaries, using the water oxygen position. A complete passage through the sequence +1 → 0 → −1, or its reverse, counted as one permeation event. Consecutive frames with the same label did not contribute additional events.

For the DPPC cooling simulations, the membrane surface became nonplanar upon entering the gel phase. The membrane was therefore divided into lateral cells approximately 2 nm wide. Local leaflet boundaries and region labels were calculated separately in each cell and updated in every frame.

For FFA translocation, the boundaries were placed 1 nm toward the bilayer midplane from the mean C2 position of each leaflet. The FFA carboxyl carbon, C1, was used to track passage between the regions. The same boundaries were used to identify core-localized FFAs for hydration analysis. Their hydration was quantified by counting water molecules within 0.5 nm of C1.

### OPPO pseudo-dihedral analysis

The O–P–P–O pseudodihedral of the pyrophosphate group was calculated with `gmx angle`, using atoms O12, P1, P2, and O22 in CHARMM36 nomenclature. For each lipid, the mean resultant length *R* and circular standard deviation *σ*_circ_ were calculated over the analyzed frames,

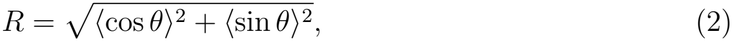

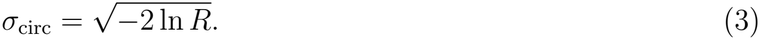

Angles in these expressions are in radians. A narrow angular distribution gives *R* close to 1 and a small *σ*_circ_, while a broad distribution gives a smaller *R* and a larger *σ*_circ_.

### PIP conformation analysis

PIP tilt and twist angles were calculated with `gmx bundle` for the five PIP molecules in each leaflet. Tilt was defined by the angle between the C11–C14 vector and the membrane normal. These atoms correspond to C1 and C4 of the inositol ring. Twist was defined using C13 and C15, corresponding to ring atoms C3 and C5. Atom and vector definitions followed Li *et al*. [30] and are illustrated in SI Fig. 91.

Angles from the two leaflets were transformed to a common reference frame,

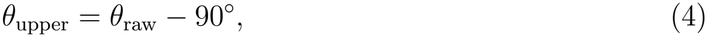

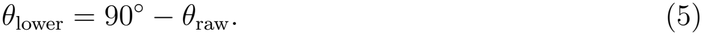

The transformed angles were pooled across leaflets at each pH to calculate distributions and median values.

For twist, negative values indicate that C5 points toward the membrane and C3 toward the aqueous phase. Positive values indicate the opposite orientation.

## Data Availability Statement

Figures and tables that could not be included in the body are provided in the Supporting Information. All parameters and files required to perform the CpHMD simulations will be made available through a Zenodo repository upon final acceptance of the manuscript.

## Supporting Information

Plots for coefficient validation; titration plots; plots on (pH-dependent) membrane structure; table with compositions of simulated membrane systems; details of the phase transition fitted model; graphical scheme for PIPs tilt and twist angles.

## Acknowledgements

This work was supported by the German Research Foundation (Deutsche Forschungsgemeinschaft, DFG) through grants 534019561 and 555589280. The authors gratefully acknowledge the scientific support and HPC resources provided by the Erlangen National High Performance Computing Center (NHR@FAU) of the Friedrich-Alexander-Universität Erlangen-Nürnberg (FAU) under the NHR project b224dc. NHR funding is provided by federal and Bavarian state authorities. The hardware is partially funded by the German Research Foundation (DFG).

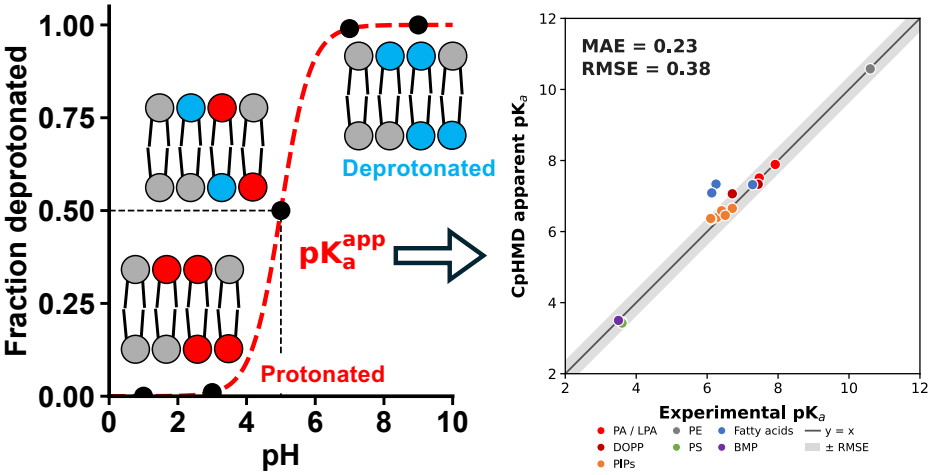

