## Supporting Information for "Constant-pH Molecular Dynamics of Membrane Lipids with the prosECCo75 Force Field"

### Supporting Information: Constant-pH Molecular Dynamics of Biological Lipids with the prosECCo75 Biomolecular Force Field


Paolo Rossetti,[†] Marius F.W. Trollmann,[†,§] and Rainer A. Böckmann[*,†,‡,¶,§]

†*Computational Biology, Department of Biology, Friedrich-Alexander-Universität Erlangen-Nürnberg, 91058 Erlangen, Germany*

‡*FAU Profile Center Immunomedicine (FAU I-MED), 91054 Erlangen, Germany*

¶*FAU Research Center New Bioactive Compounds – FAU NeW, 91058 Erlangen, Germany*

§*Erlangen National High-Perfomance Computing Center (NHR@FAU), 91058 Erlangen, Germany*

E-mail: rainer.boeckmann@fau.de


#### Lipids parametrization

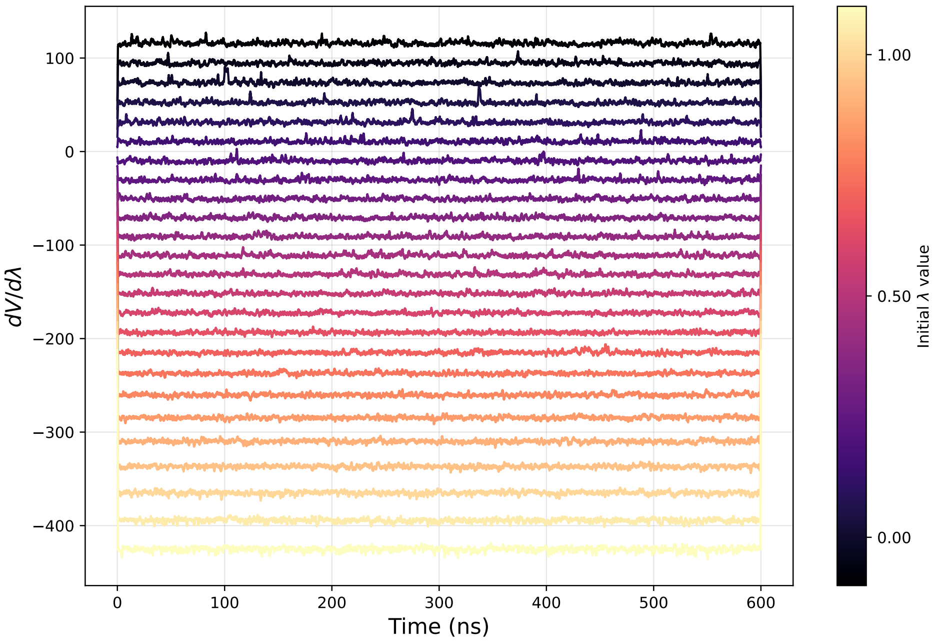


Figure 1: DMPA dvdl coefficients from thermodynamic integration

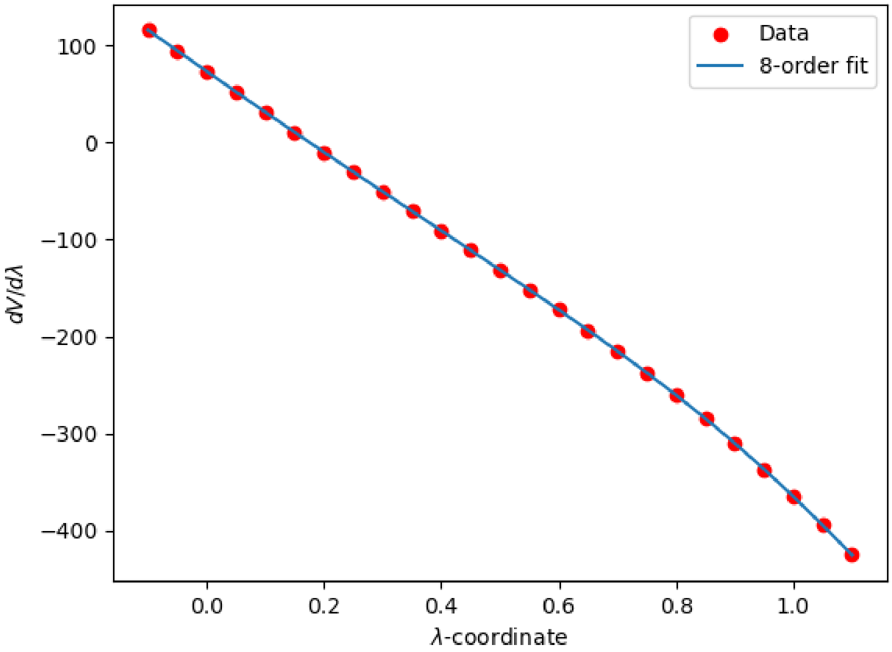


Figure 2: $8^{\text{th}}$ degree polynomial fit of DMPA dvdl coefficients

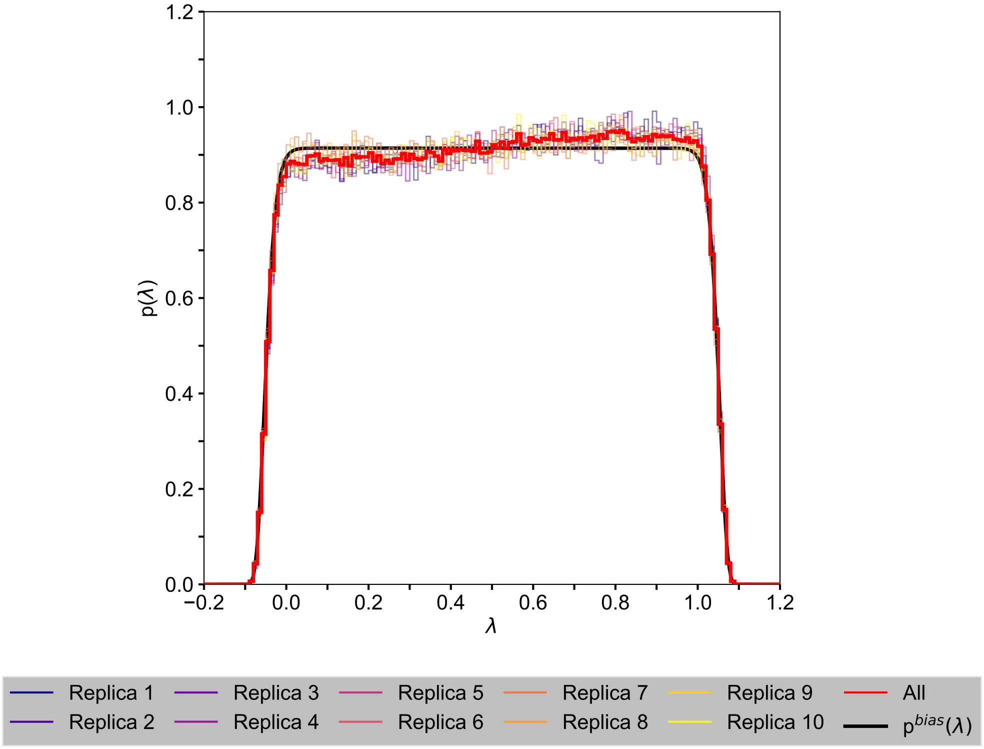


Figure 3: DMPA coefficients validation

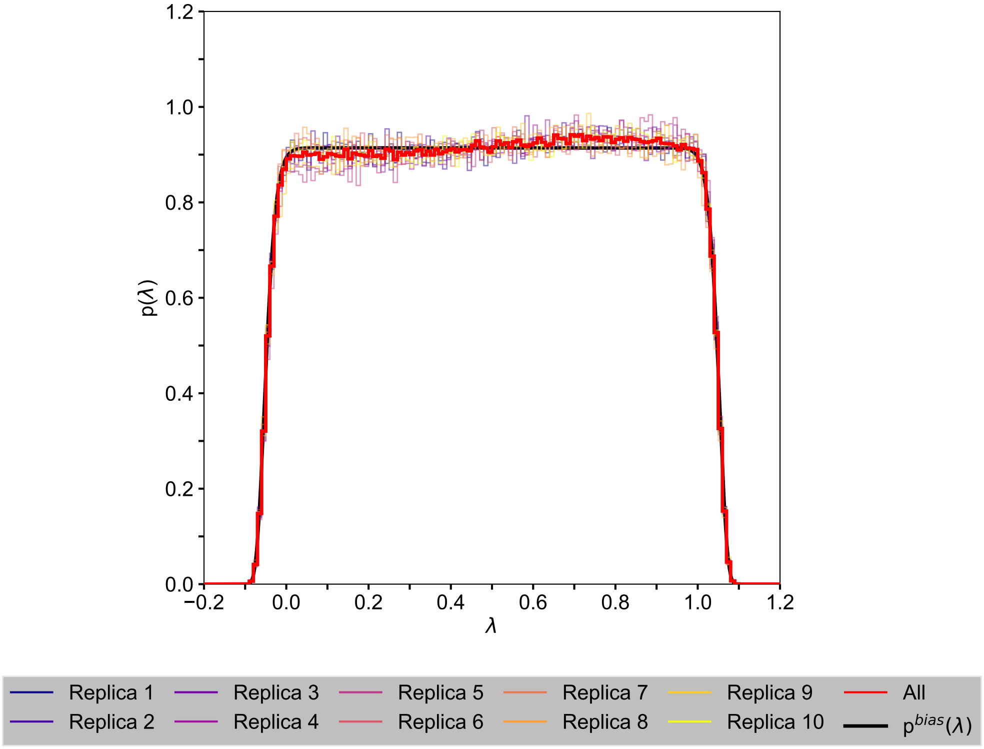


Figure 4: DOPA cross-validation using DMPA-derived coefficients

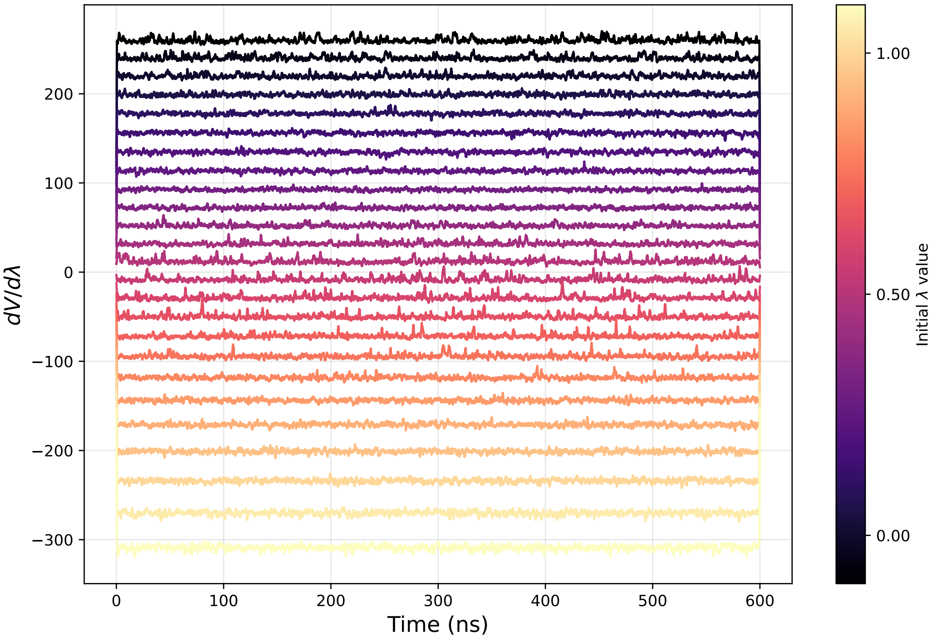


Figure 5: POPP dvdl coefficients from thermodynamic integration

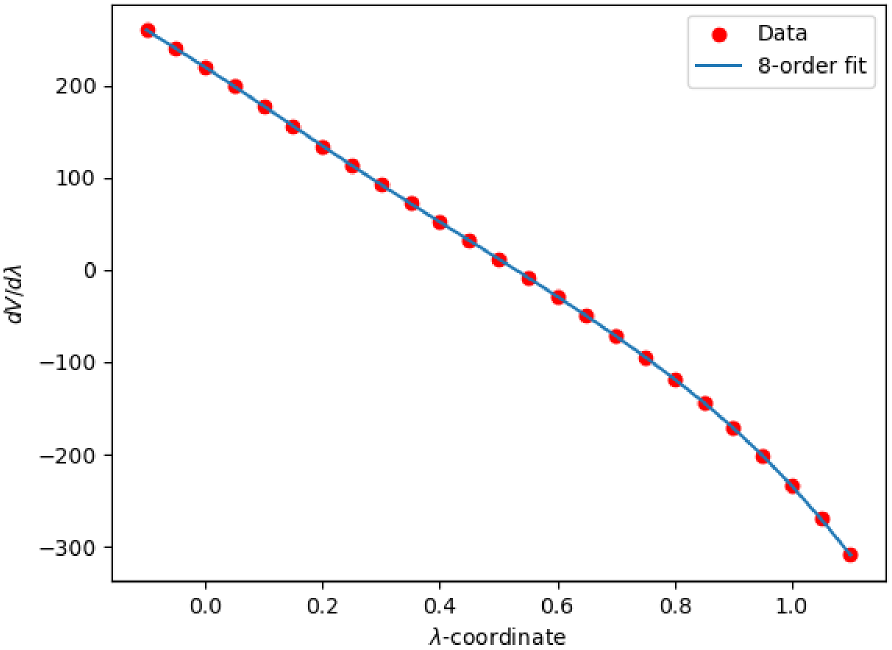


Figure 6: $8^{\text{th}}$ degree polynomial fit of POPP dvdl coefficients

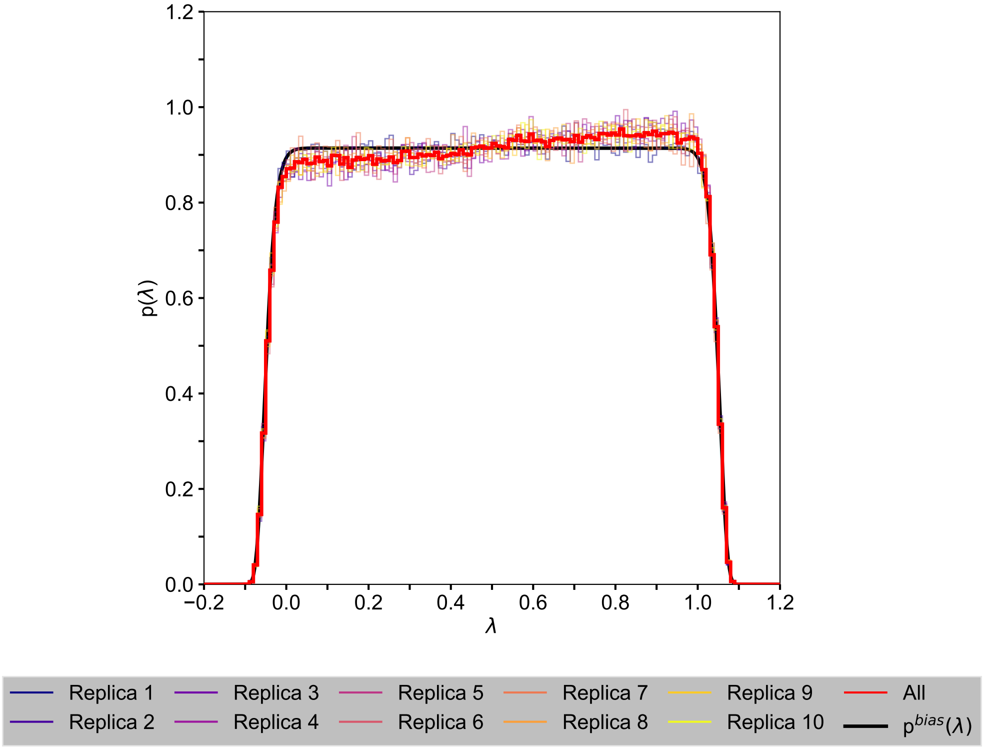


Figure 7: POPP coefficients validation

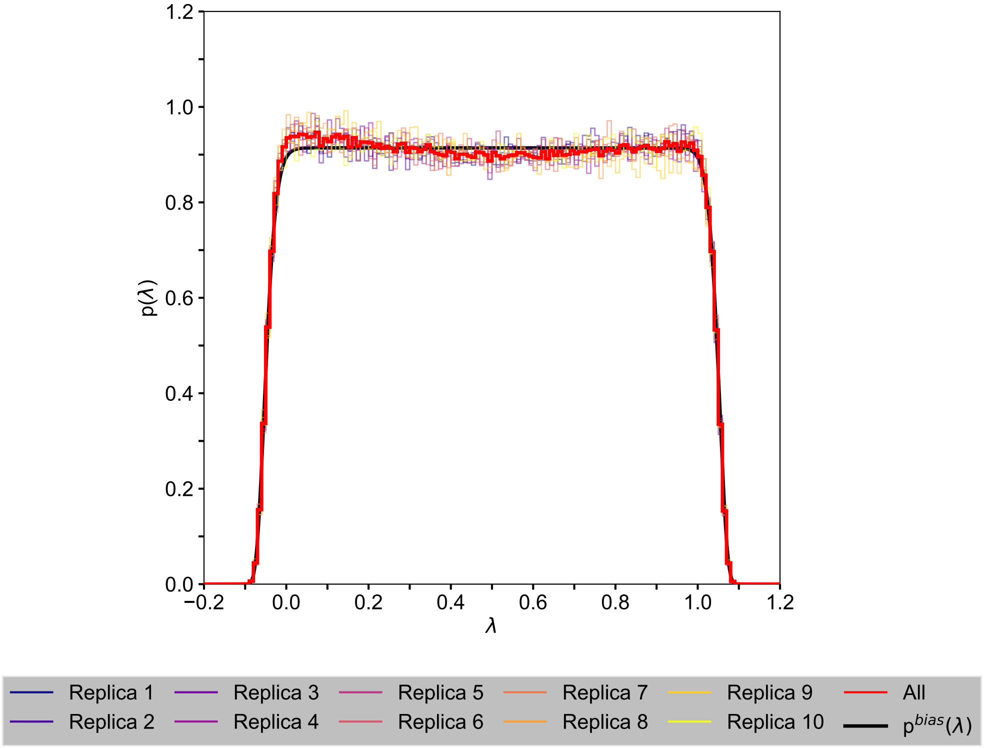


Figure 8: DOPP cross-validation using POPP-derived coefficients

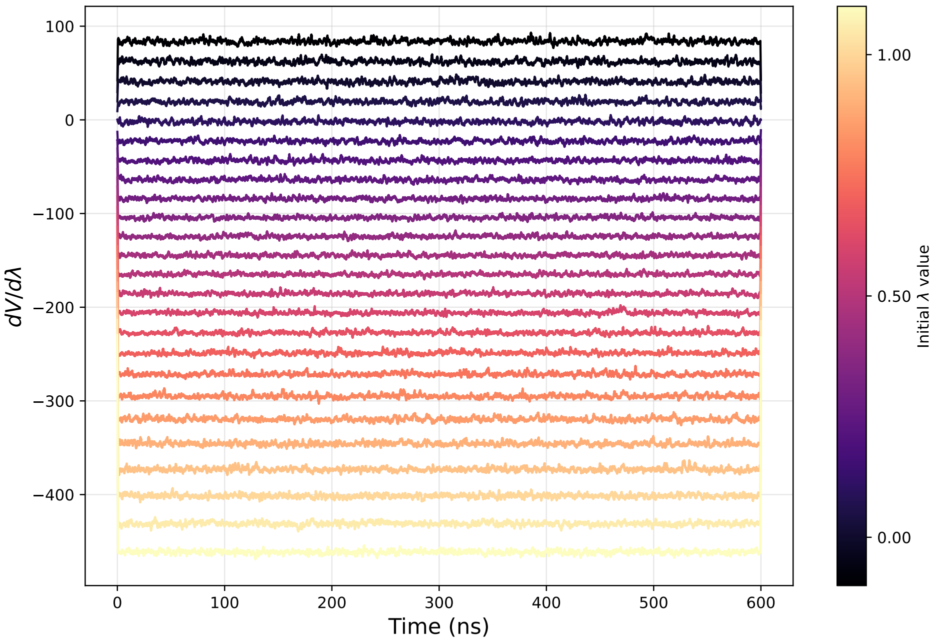


Figure 9: POPI3P dvdl coefficients from thermodynamic integration

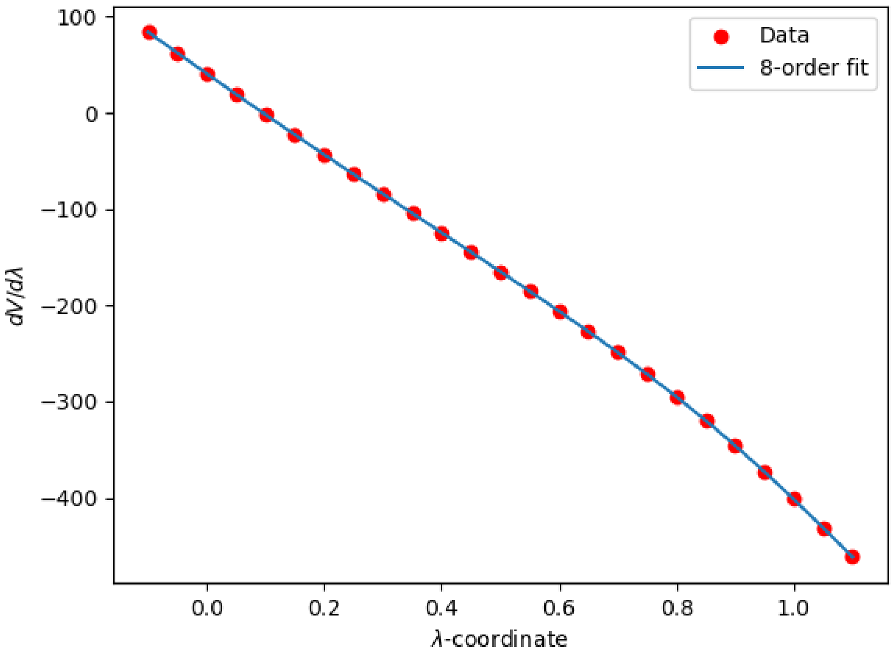


Figure 10: $8^{\text{th}}$ degree polynomial fit of POPI3P dvdl coefficients

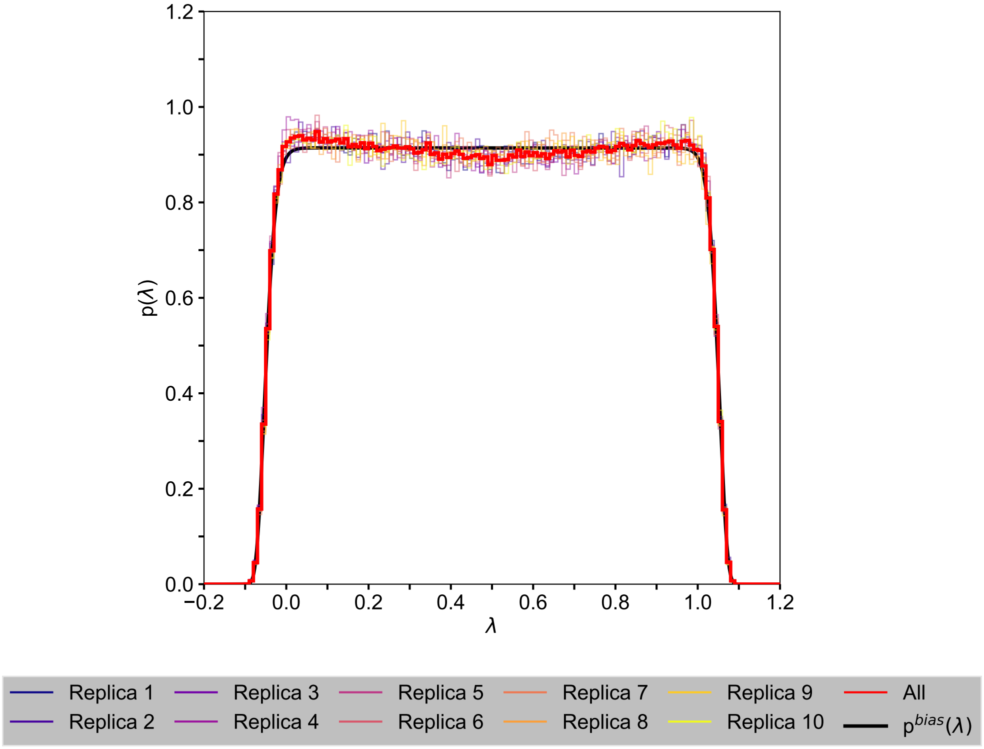


Figure 11: POPI3P coefficients validation

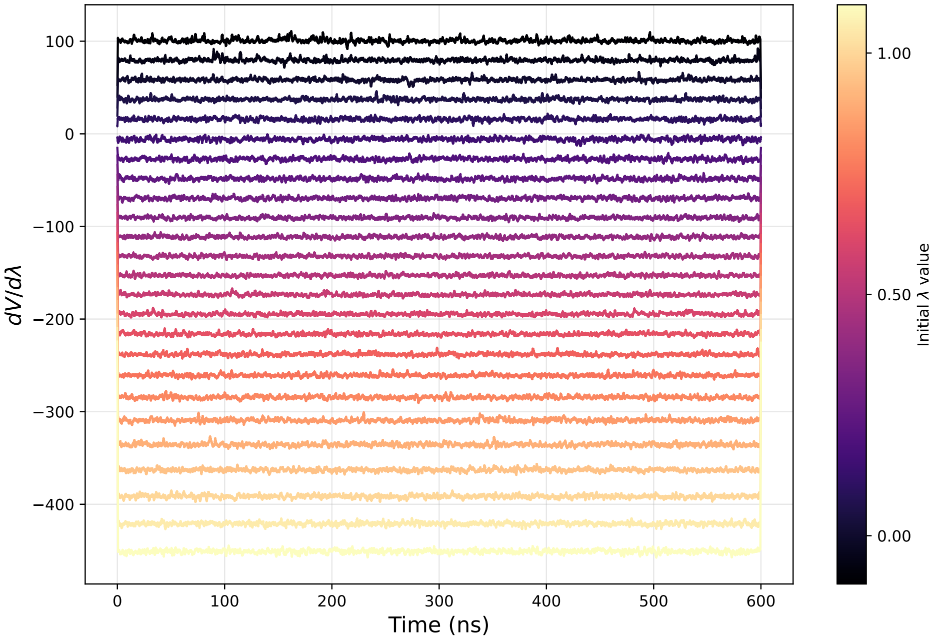


Figure 12: POPI4P dvdl coefficients from thermodynamic integration

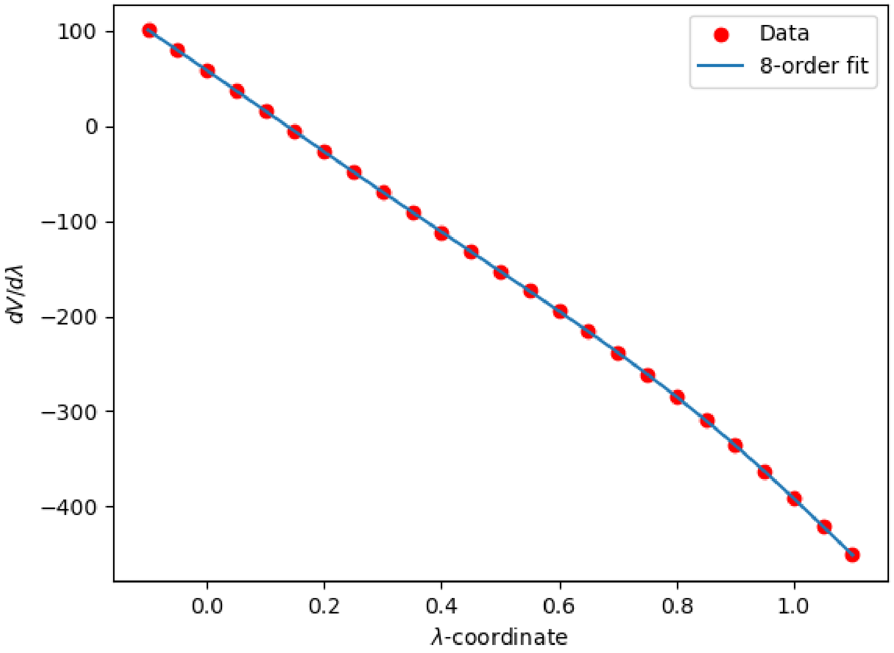



Figure 13: $8^{\text{th}}$ degree polynomial fit of POPI4P dvdl coefficients

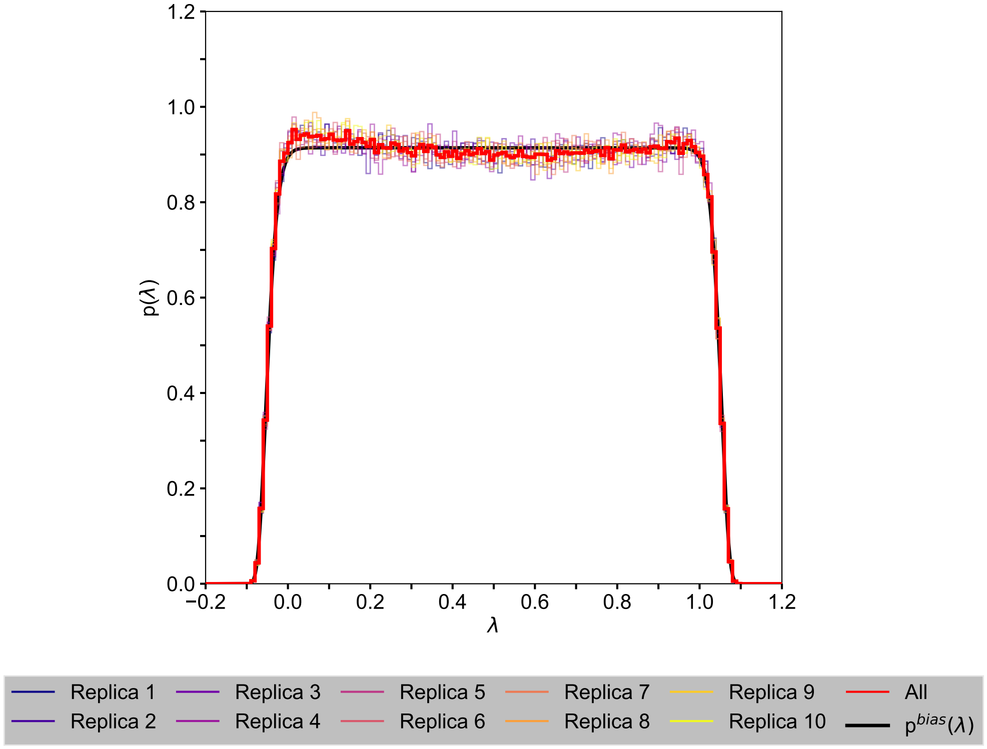



Figure 14: POPI4P coefficients validation

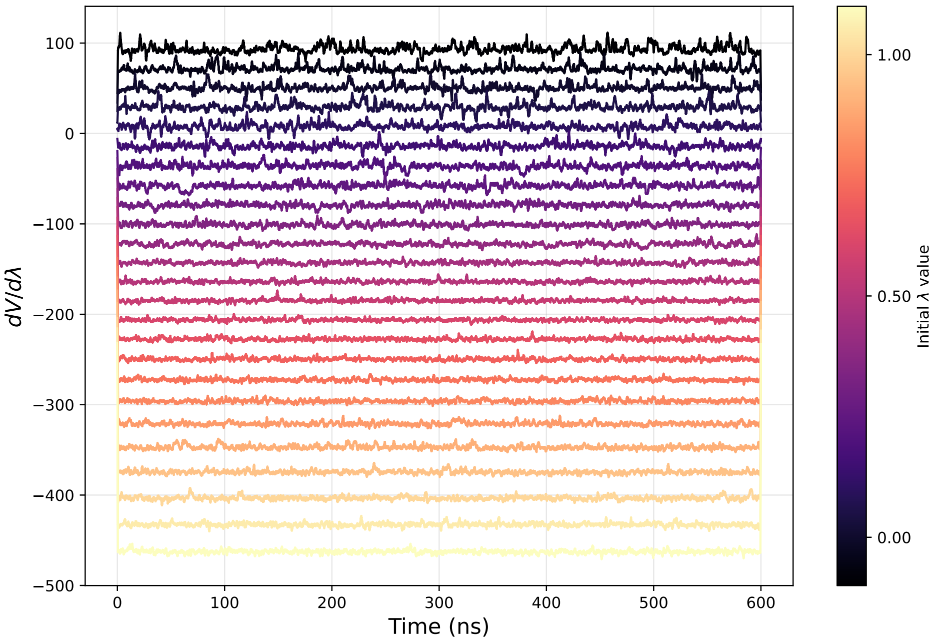


Figure 15: POPI5P dvdl coefficients from thermodynamic integration

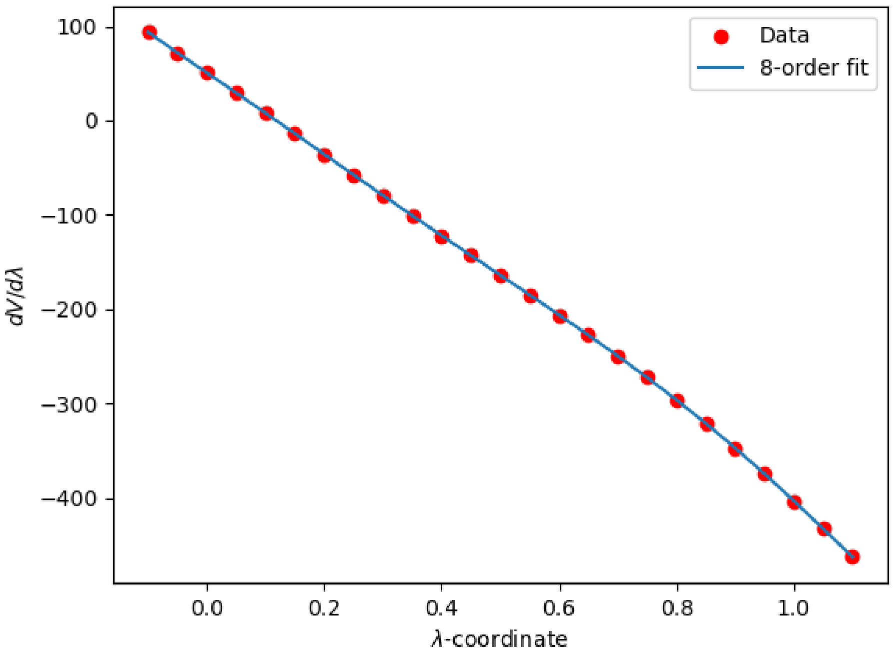


Figure 16: $8^{th}$ degree polynomial fit of POPI5P dvdl coefficients

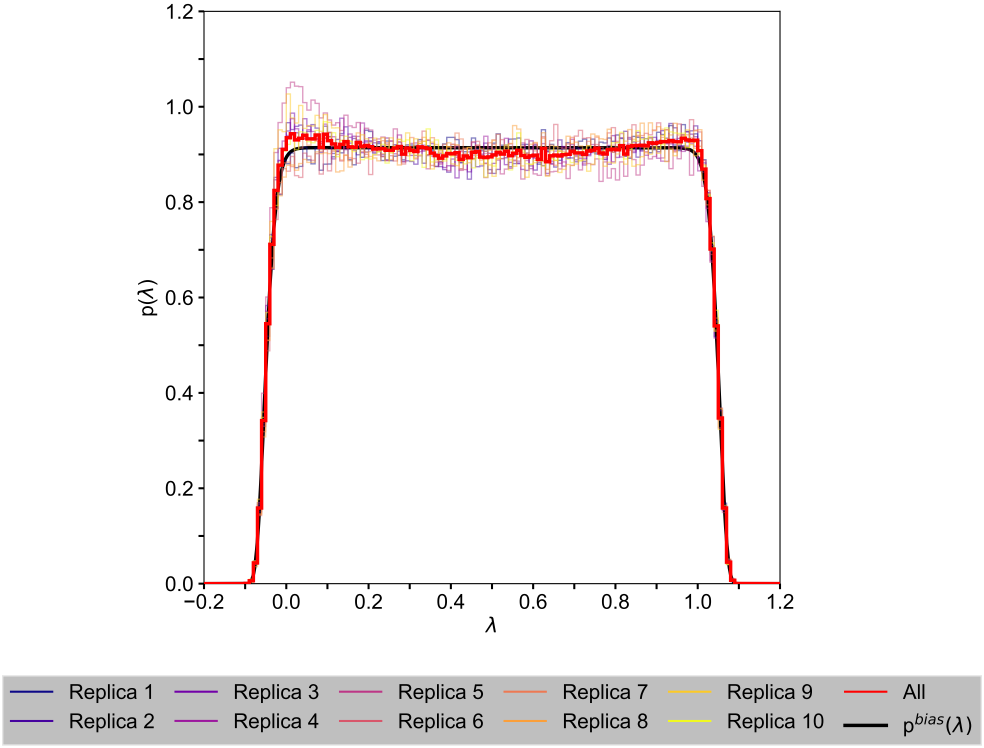


Figure 17: POPI5P coefficients validation

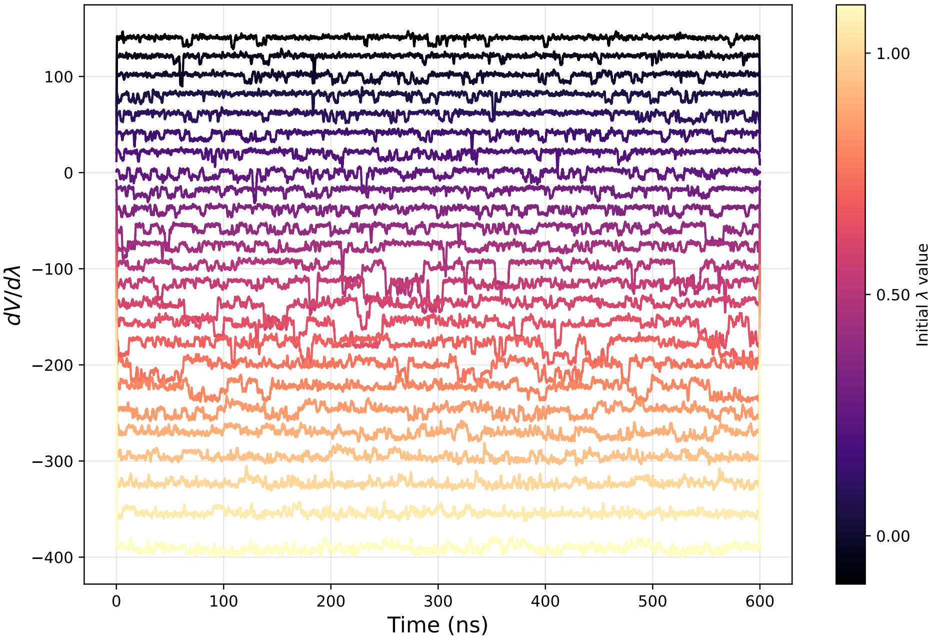


Figure 18: DMPS dvdl coefficients from thermodynamic integration using default carboxyl group parameters: notice the coefficients jumps preventing their convergence

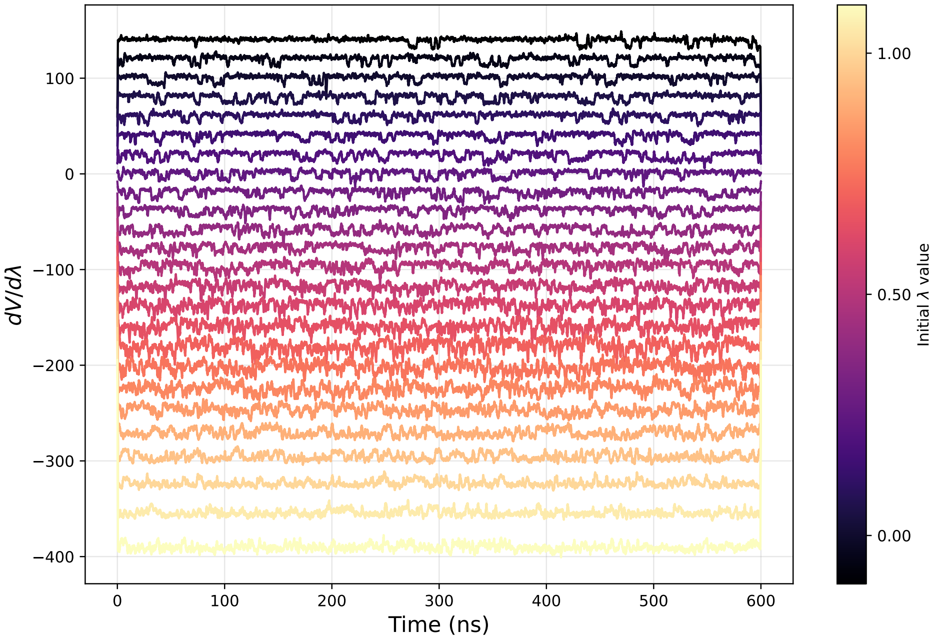


Figure 19: DMPS dvdl coefficients from thermodynamic integration using improved carboxyl group parameters: in particular the modified dihedral terms governing the anti or sin conformation of the carboxyl group, improve conformational exploration and hence convergence of the dvdl coefficients

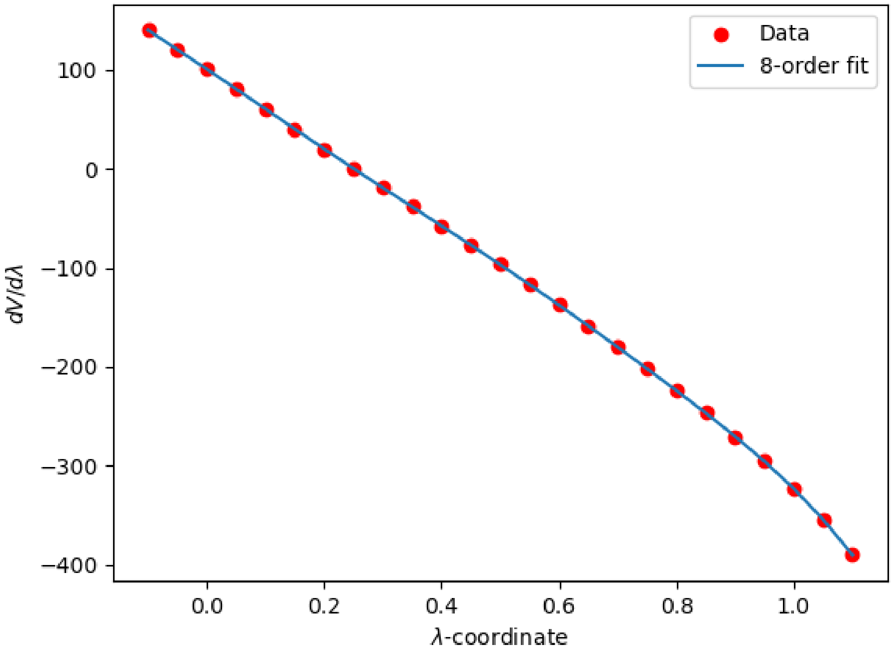


Figure 20: $8^{th}$ degree polynomial fit of DMPS dvdl coefficients

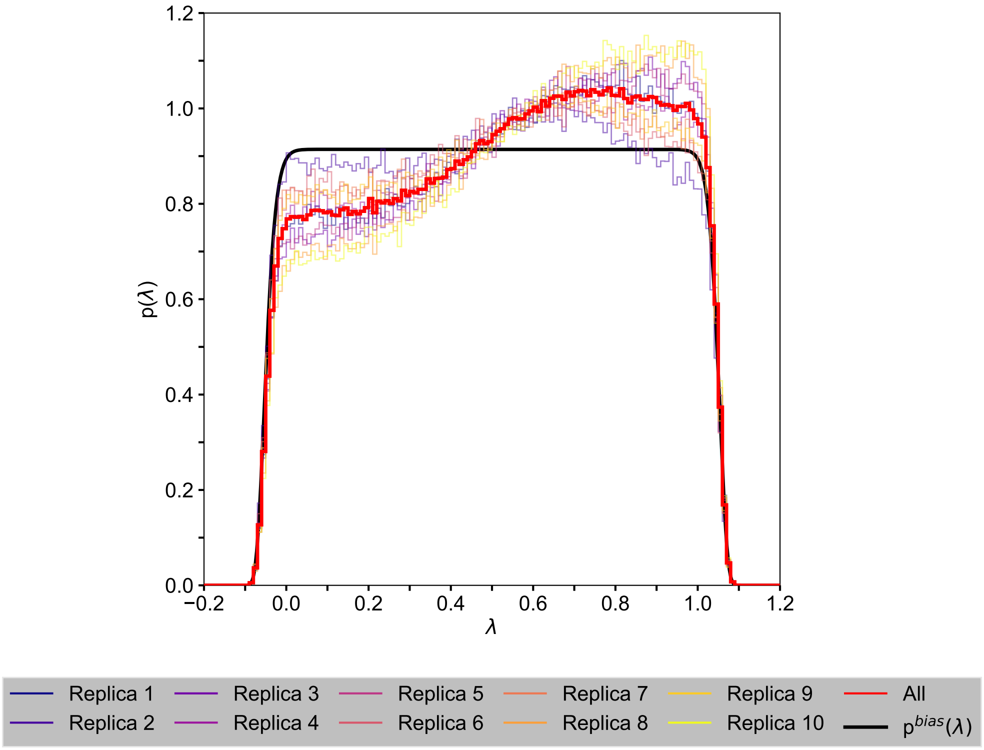


Figure 21: DMPS coefficients validation: the skewed distribution is used for a reweighing step

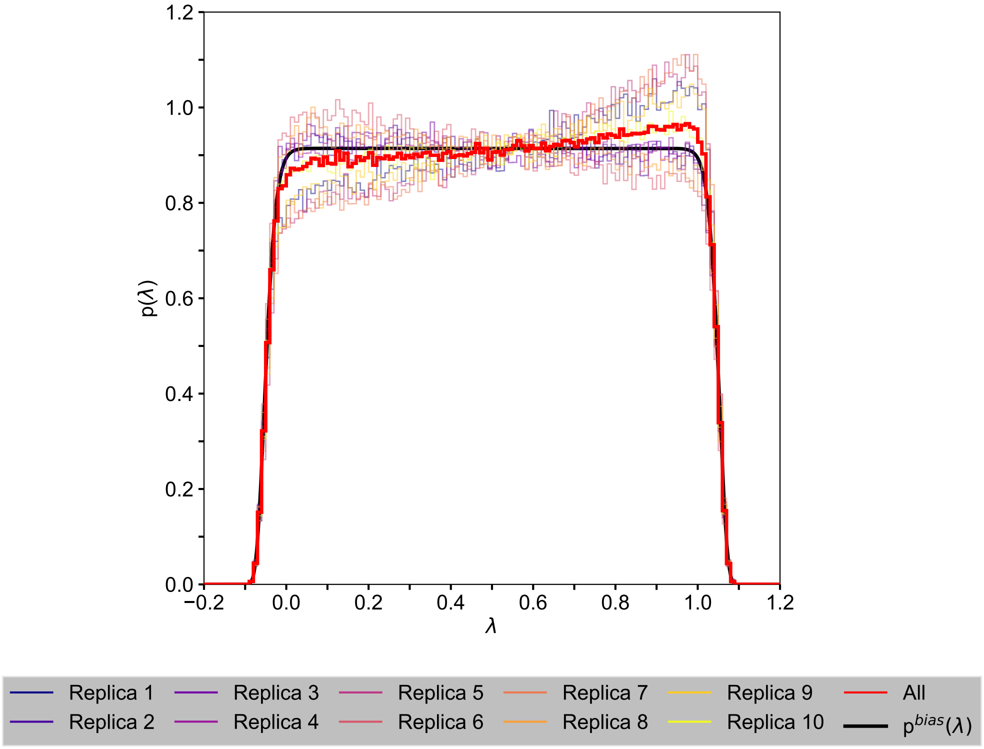


Figure 22: Final validation of the DMPS dvdl coefficients (after reweighing)

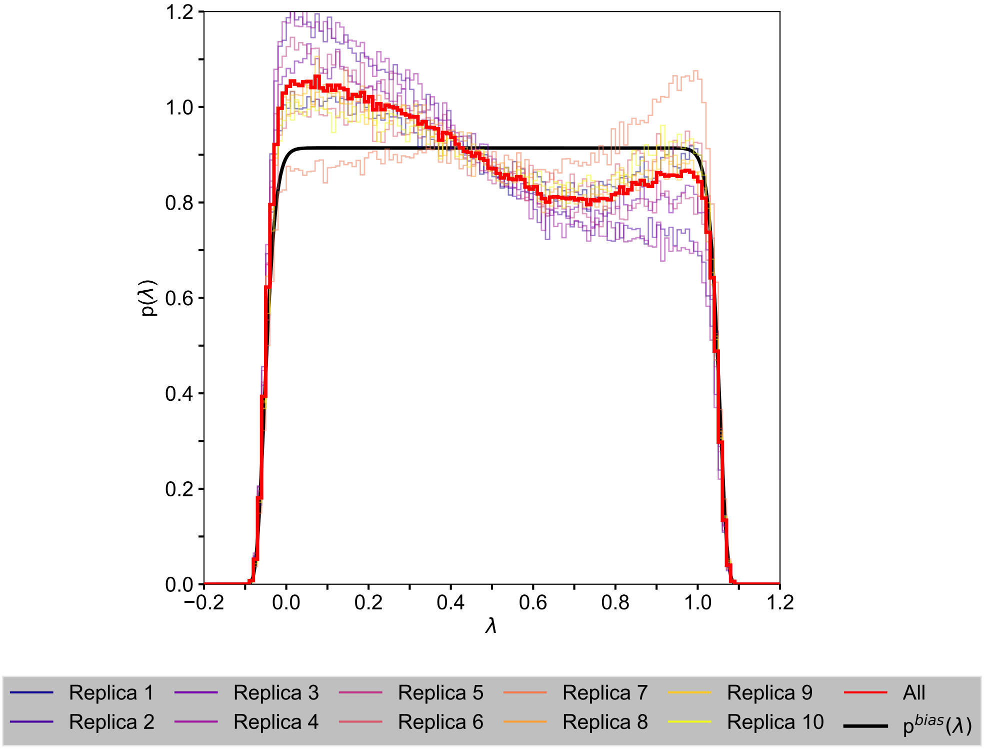


Figure 23: POPS cross-validation using DMPS-derived dvdl coefficients: the skewed distribution is used for a reweighing step

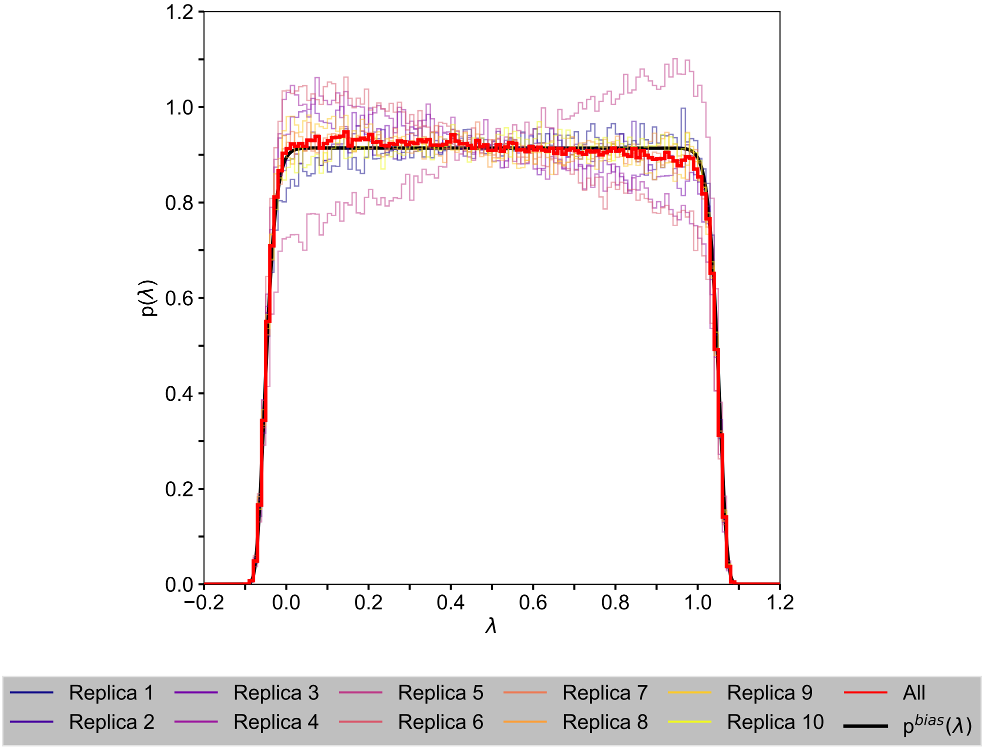


Figure 24: Final validation of the POPS dvdl coefficients (after reweighing)

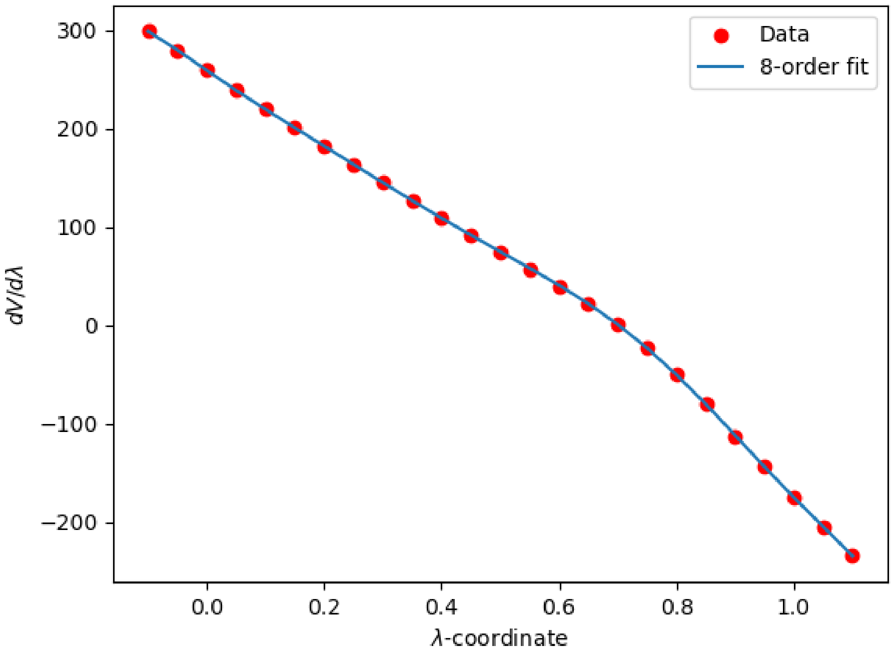


Figure 25: $8^{\text{th}}$ degree polynomial fit of POPE dvdl coefficients

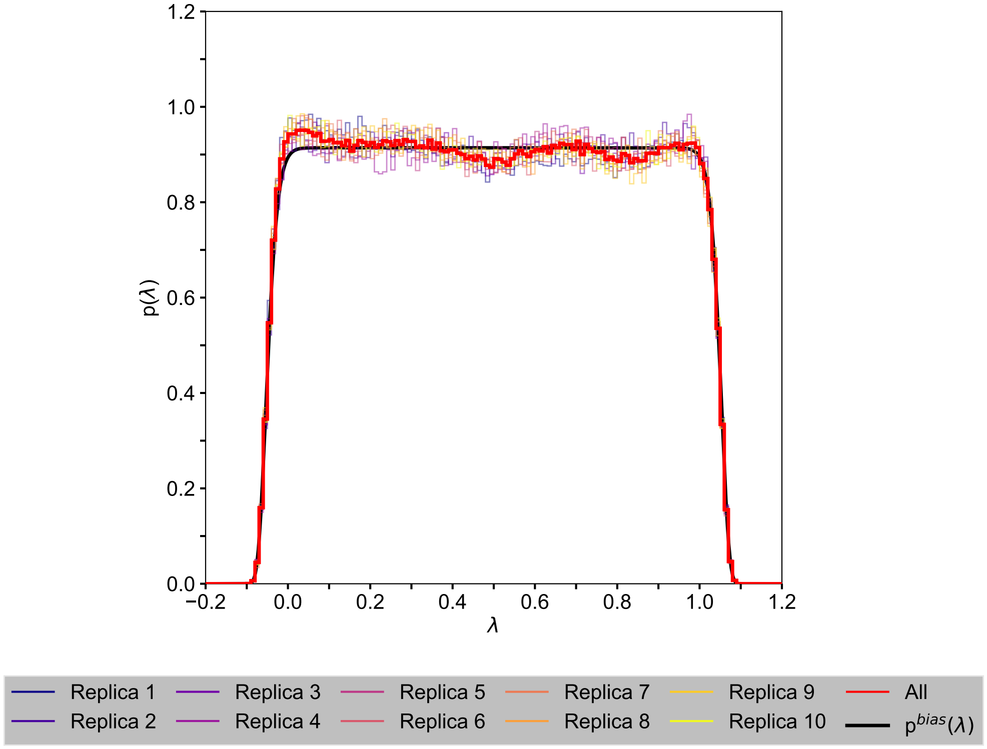


Figure 26: POPE coefficients validation

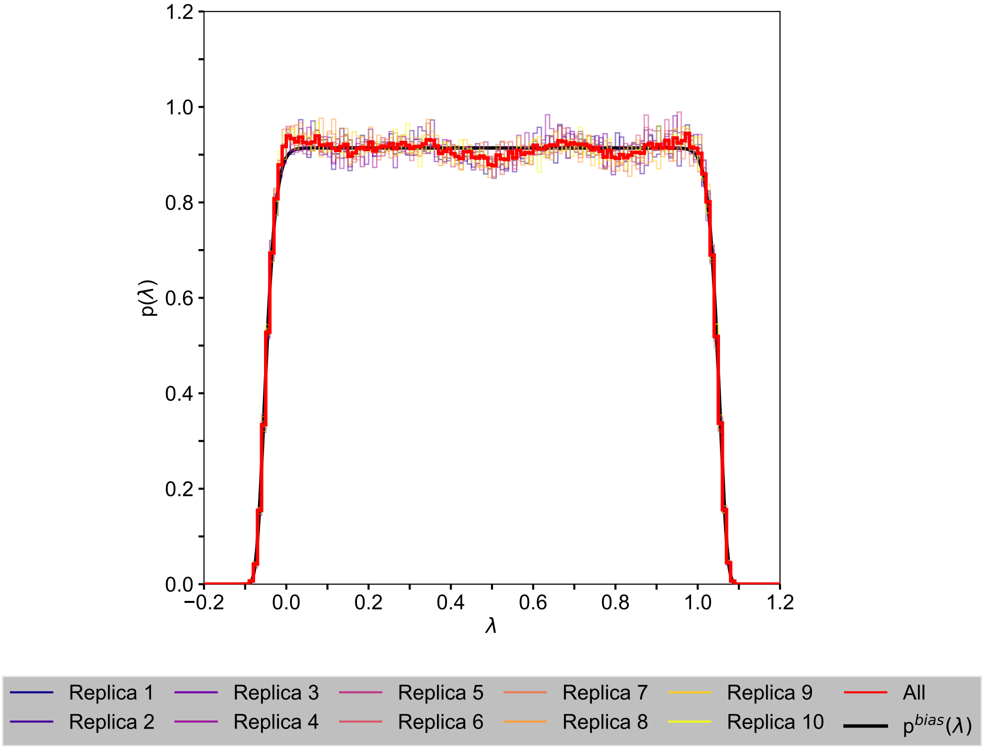


Figure 27: DOPE coefficients validation

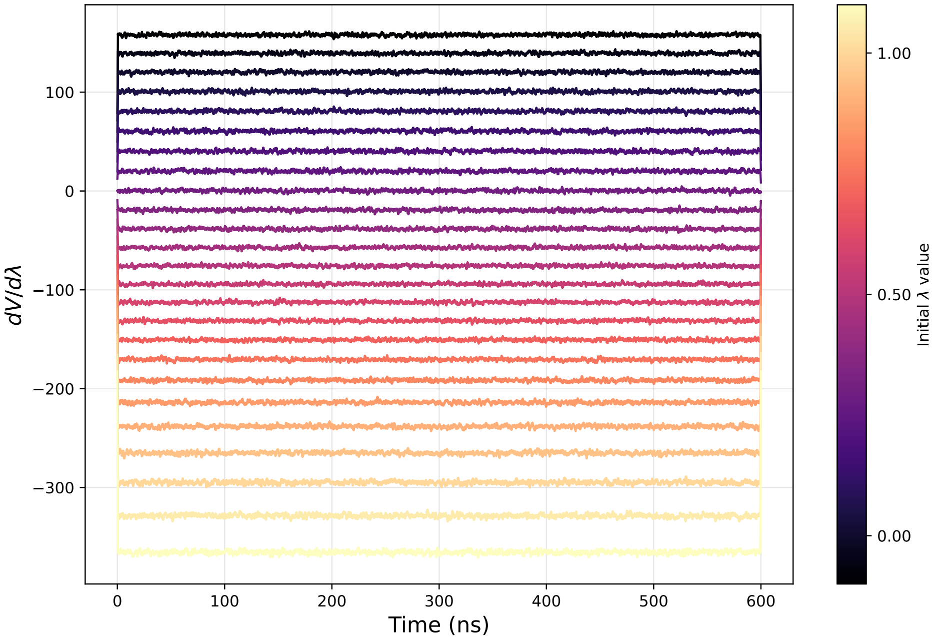


Figure 28: Palmitic acid dvdl coefficients from thermodynamic integration

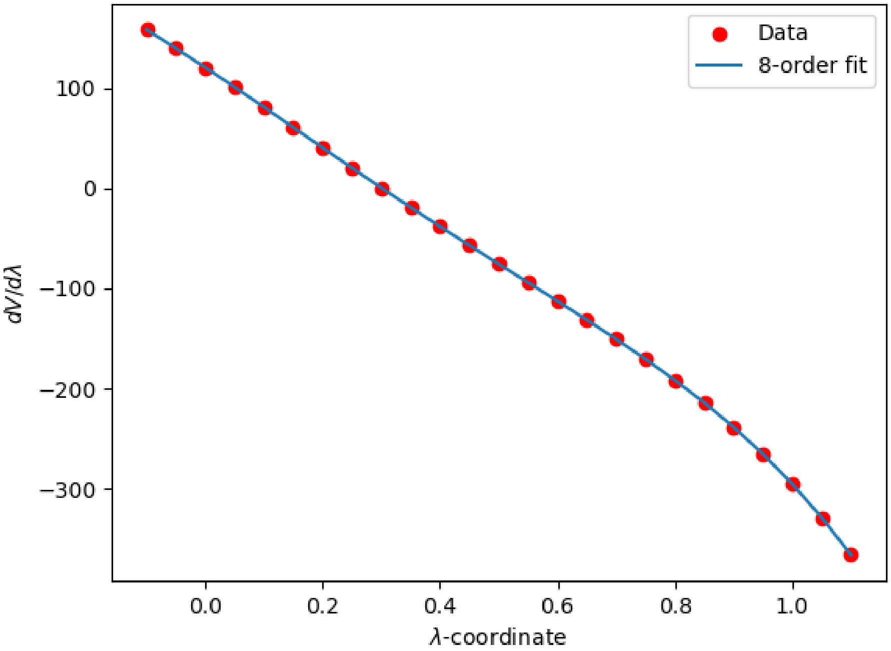


Figure 29: $8^{\text{th}}$ degree polynomial fit of Palmitic acid dvdl coefficients

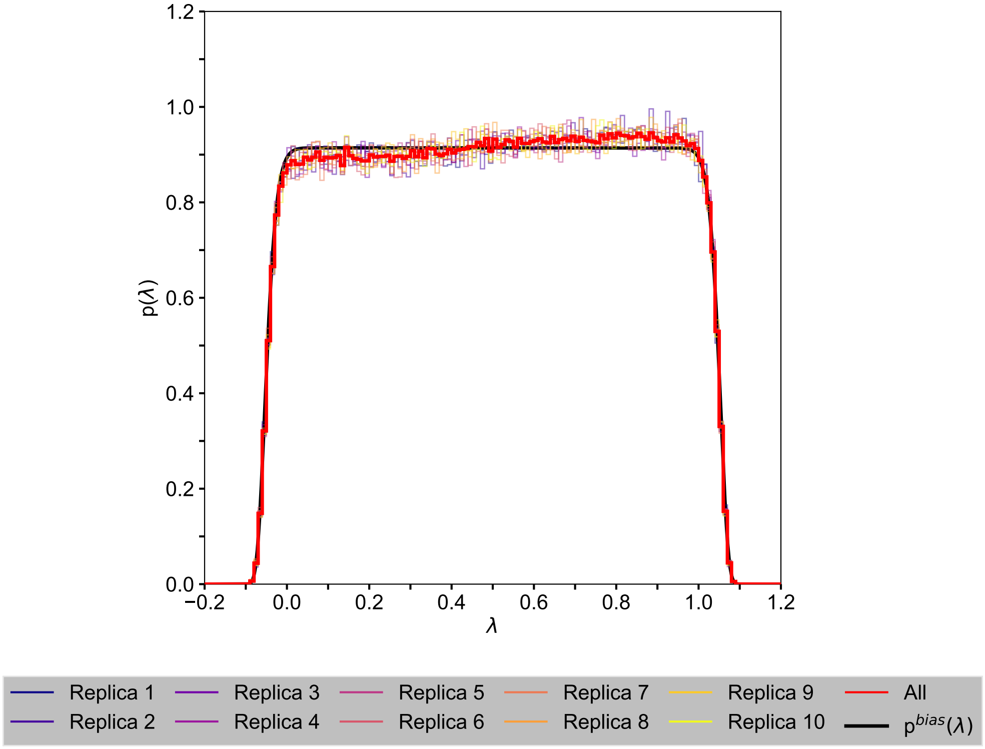


Figure 30: Palmitic acid coefficients validation

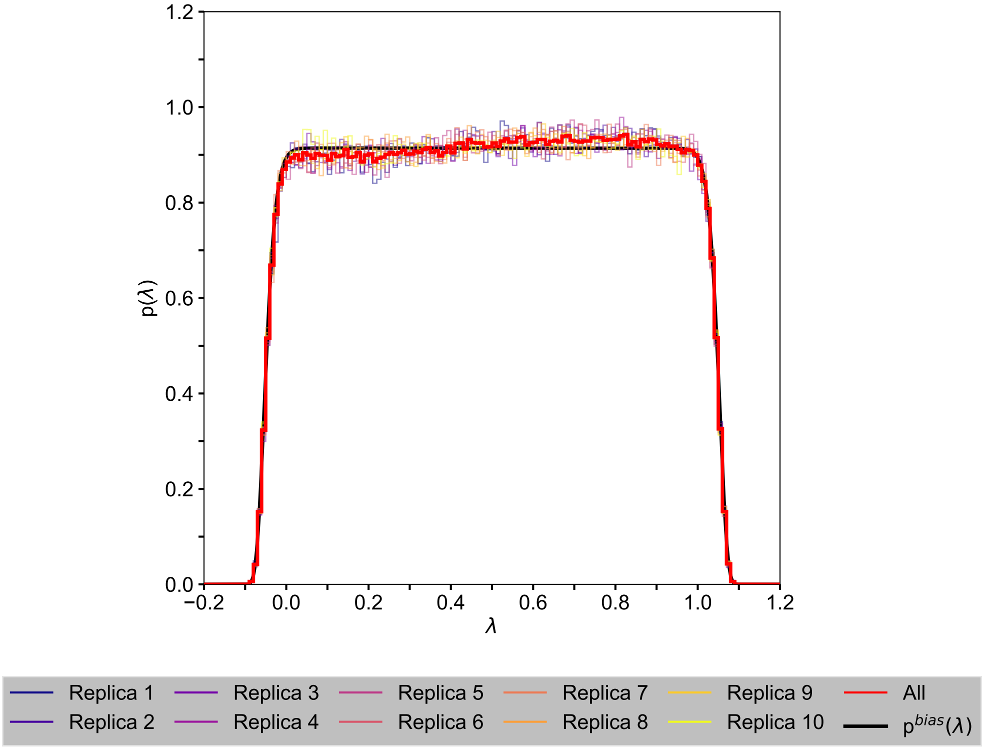


Figure 31: Arachidic acid cross-validation of the coefficients derived from Palmitic acid

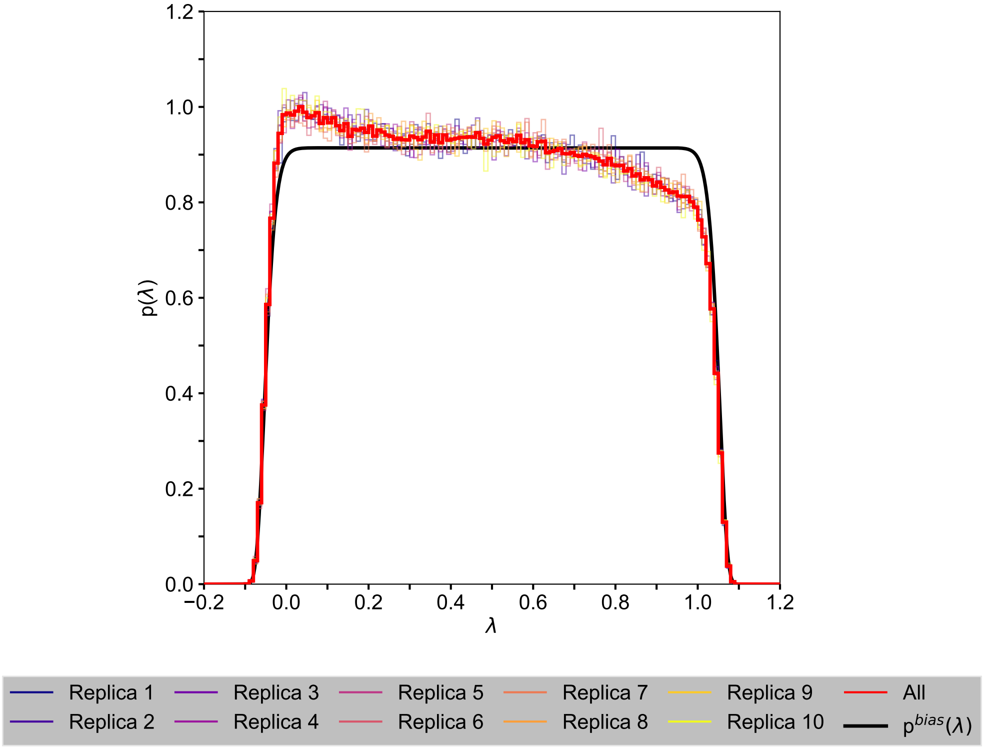


Figure 32: Arachidonic acid cross-validation of the coefficients derived from Palmitic acid

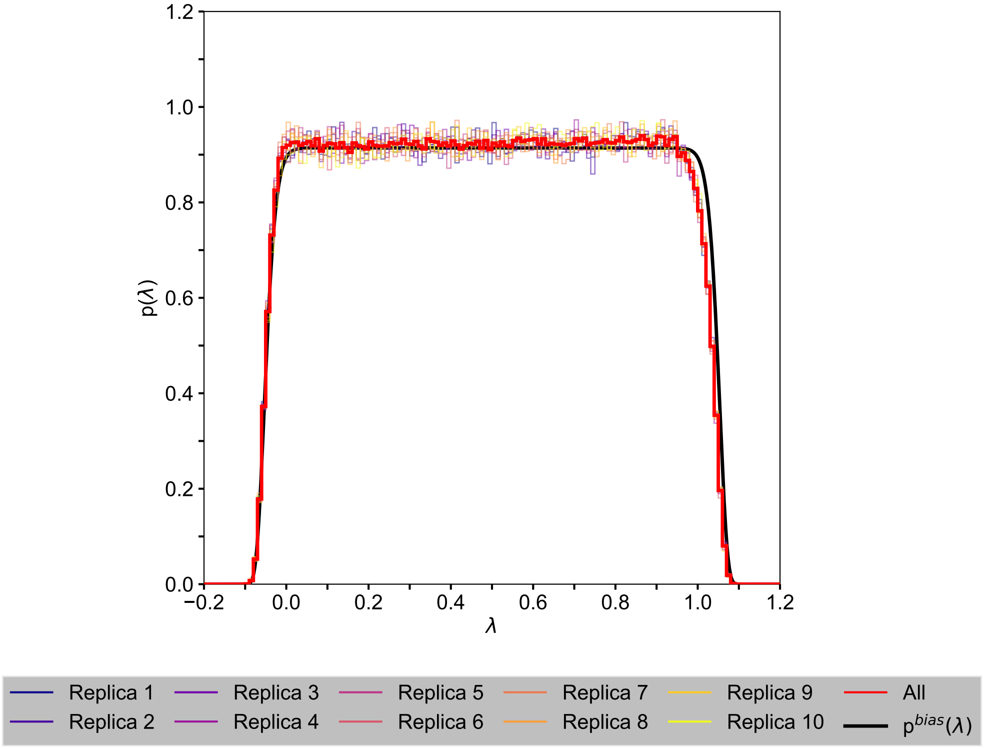


Figure 33: Arachidonic acid validation of the coefficients obtained from the reweighing step

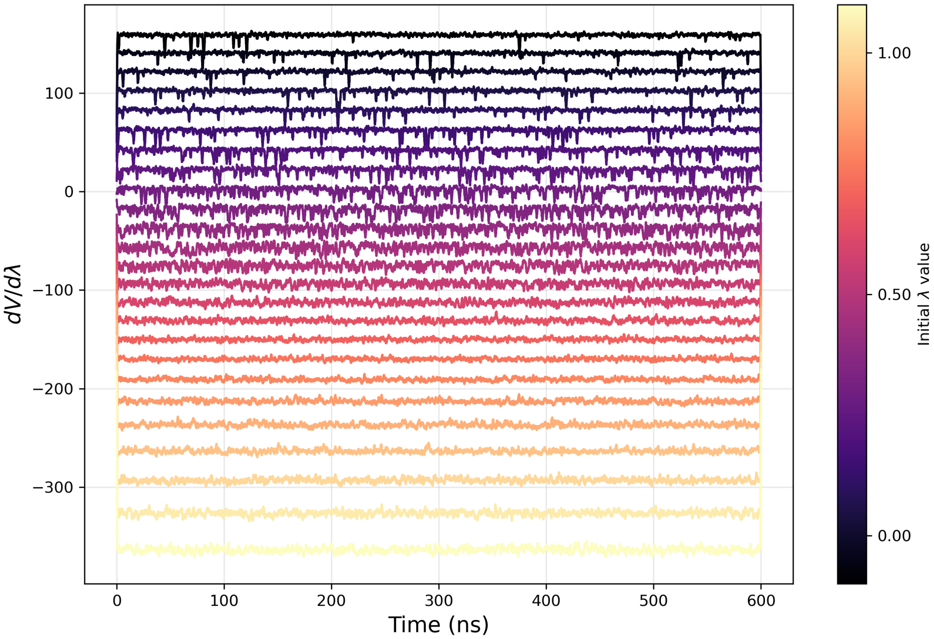


Figure 34: PazePC dvdl coefficients from thermodynamic integration

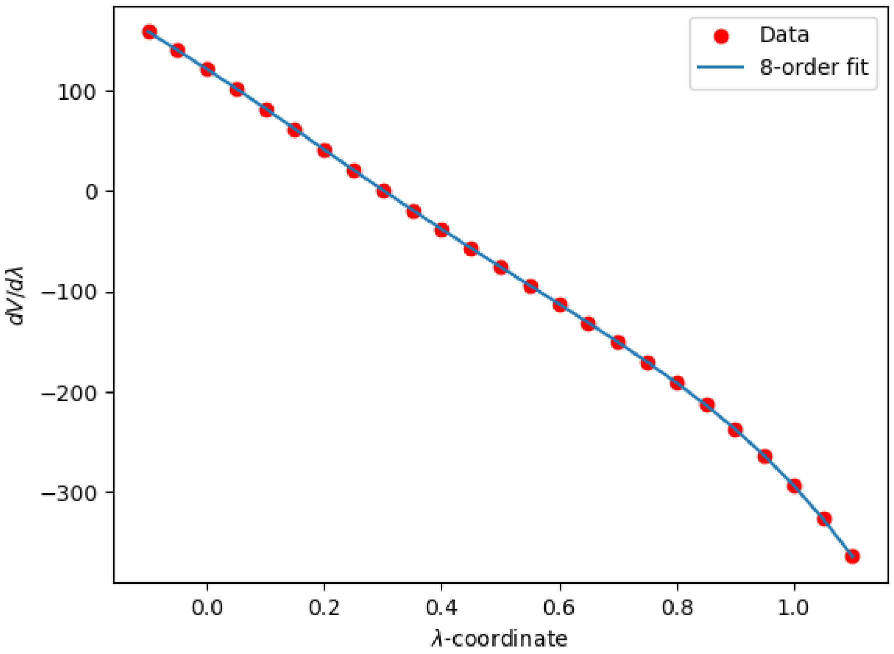


Figure 35: $8^{\text{th}}$ degree polynomial fit of PazePC dvdl coefficients

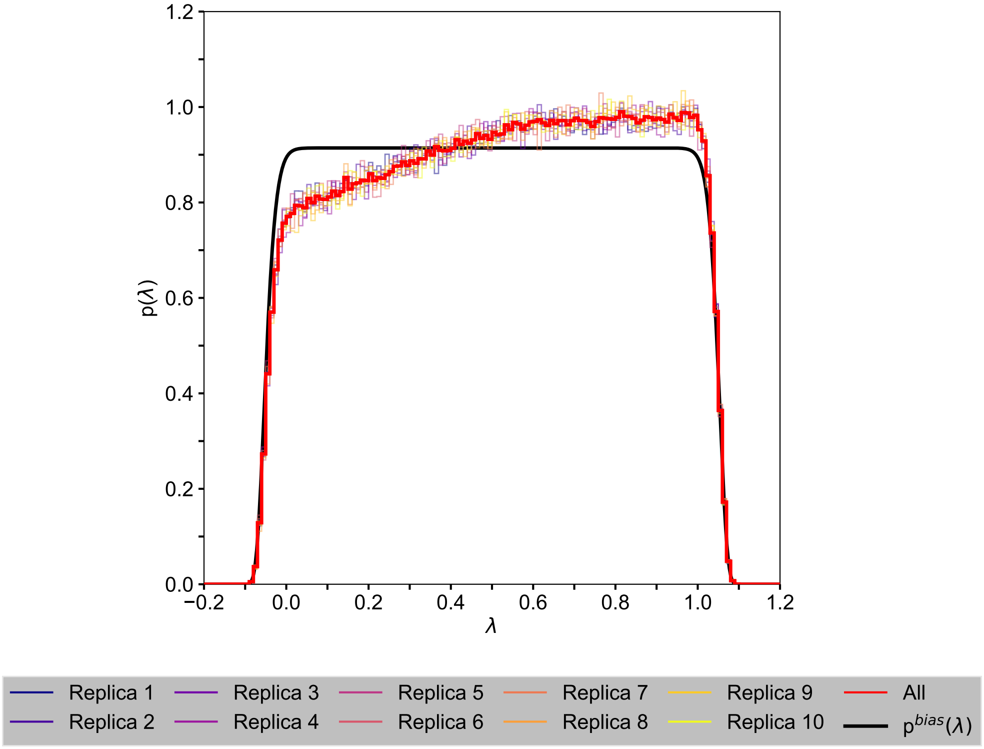


Figure 36: PazePC first round of coefficient validation, showing a typically skewed profile needing reweighting using Boltzmann inversion

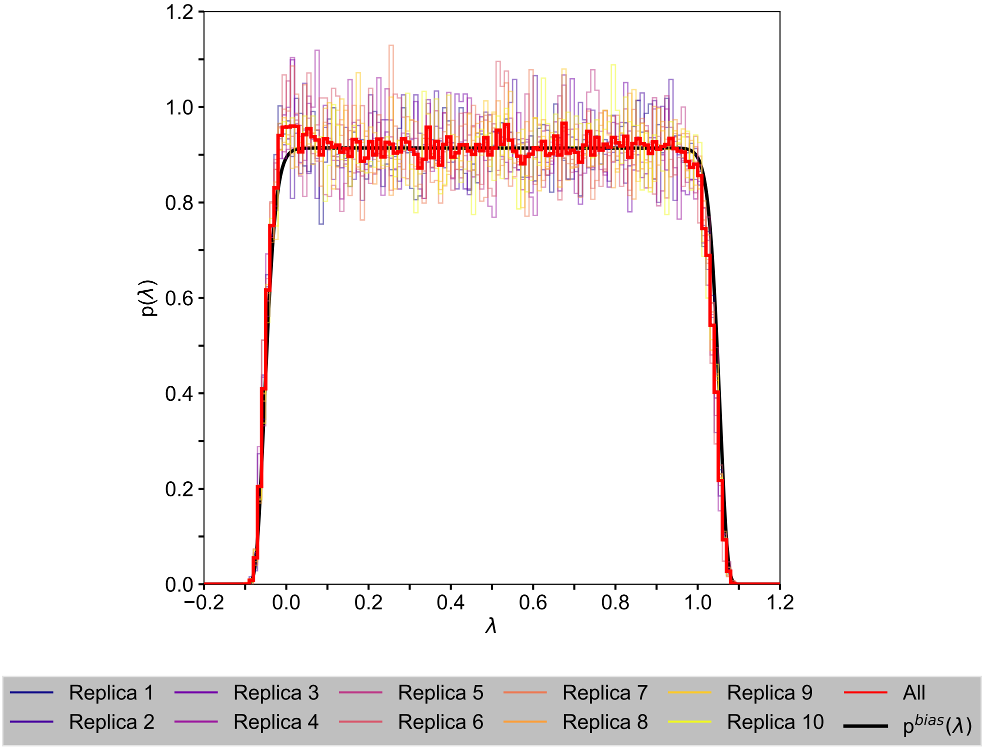


Figure 37: PazePC second round of coefficient validation, showing a flat distribution after the successful reweighing step

### Results - titration curves membrane bilayer simulations

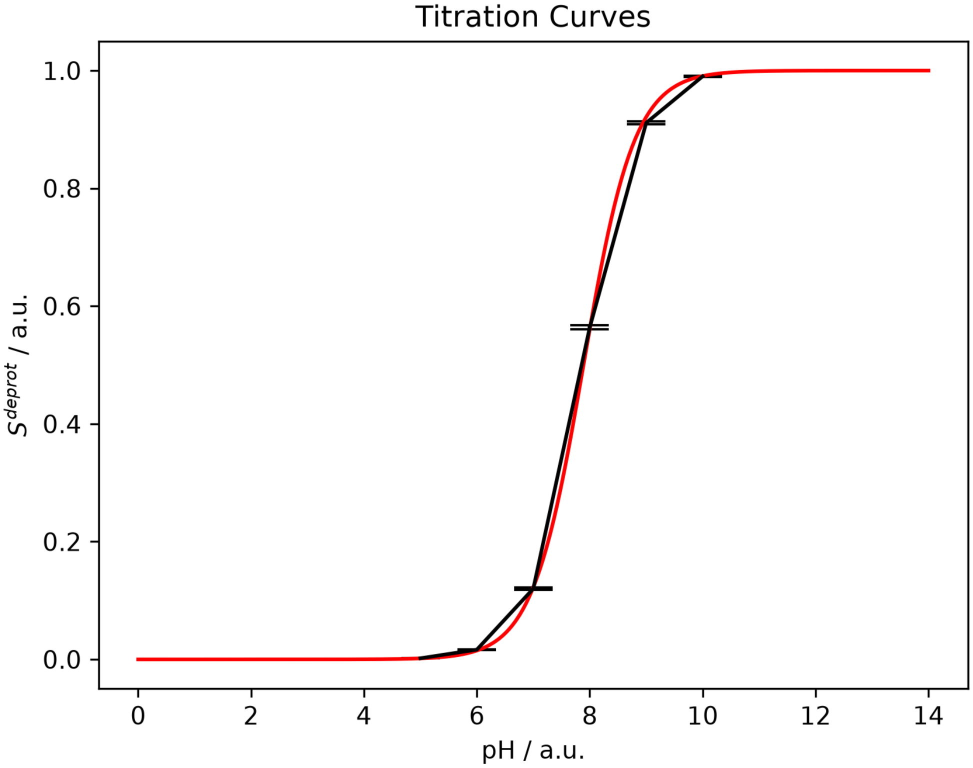


Figure 38: DOPA titration curve in a 10% mol/mol membrane DOPA in DOPC

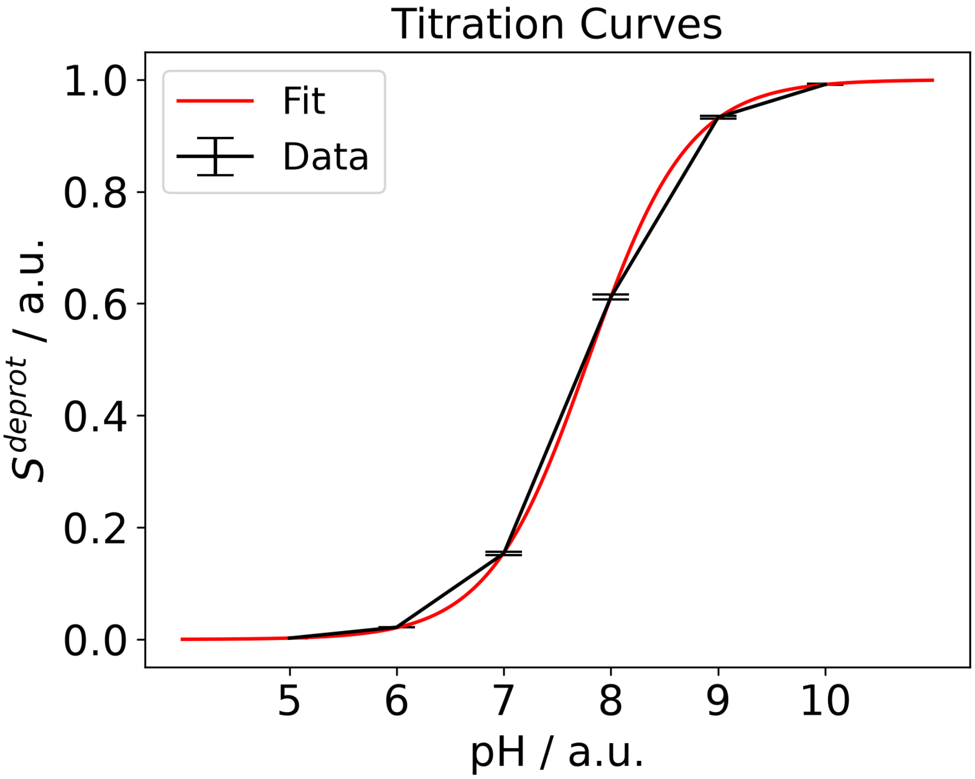


Figure 39: DOPA titration curve in a 10% mol/mol membrane DOPA hosted by the mixture DOPC (60%) and Cholesterol (30%), obtains a $\mathrm{p}K_{\mathrm{a}}^{\mathrm{app}}$of 7.79±0.01 revealing that Cholesterol has very weak acidifying effect.

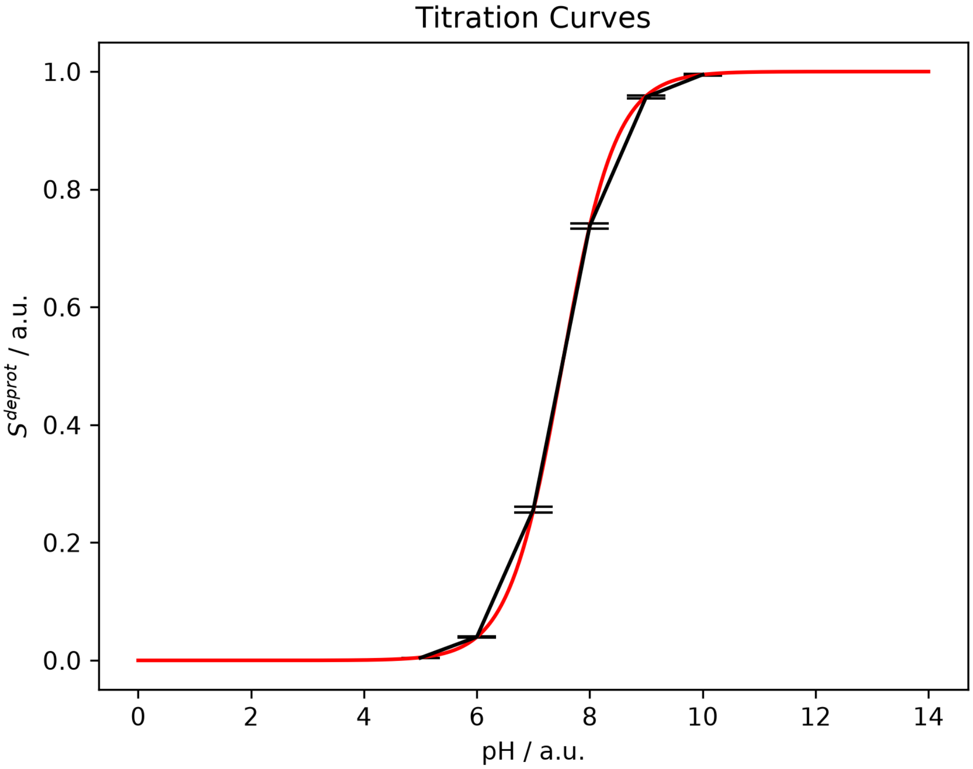


Figure 40: LPA(oleyl) titration curve in a 10% mol/mol membrane LPA in DOPC

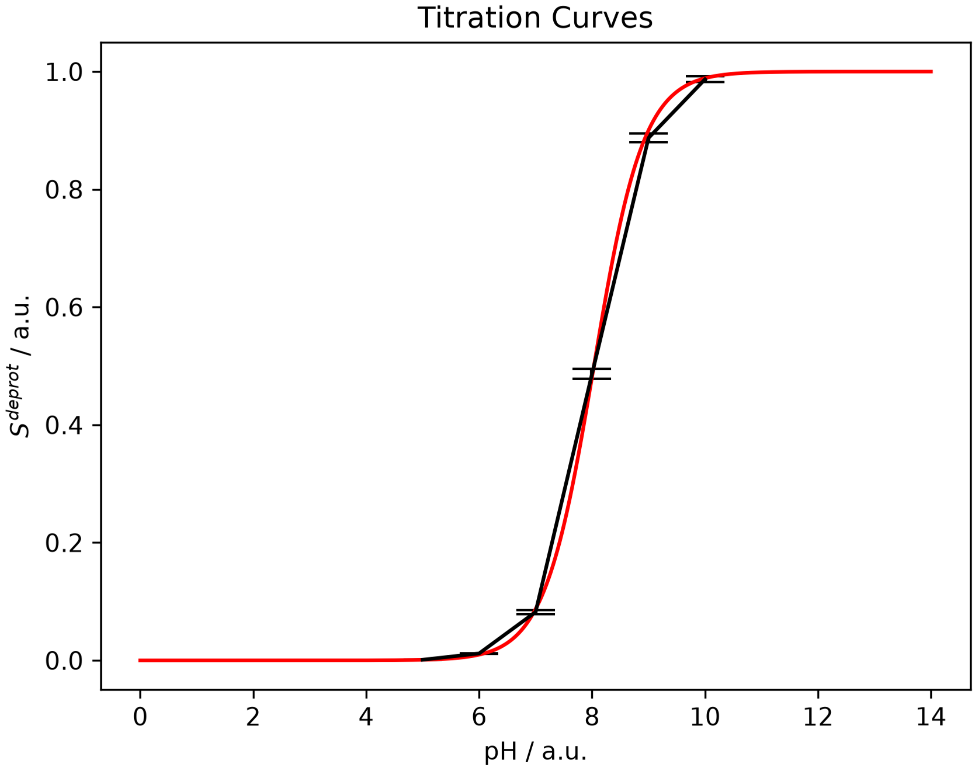


Figure 41: DOPP titration curve in a 5% mol/mol membrane DOPP in DOPC

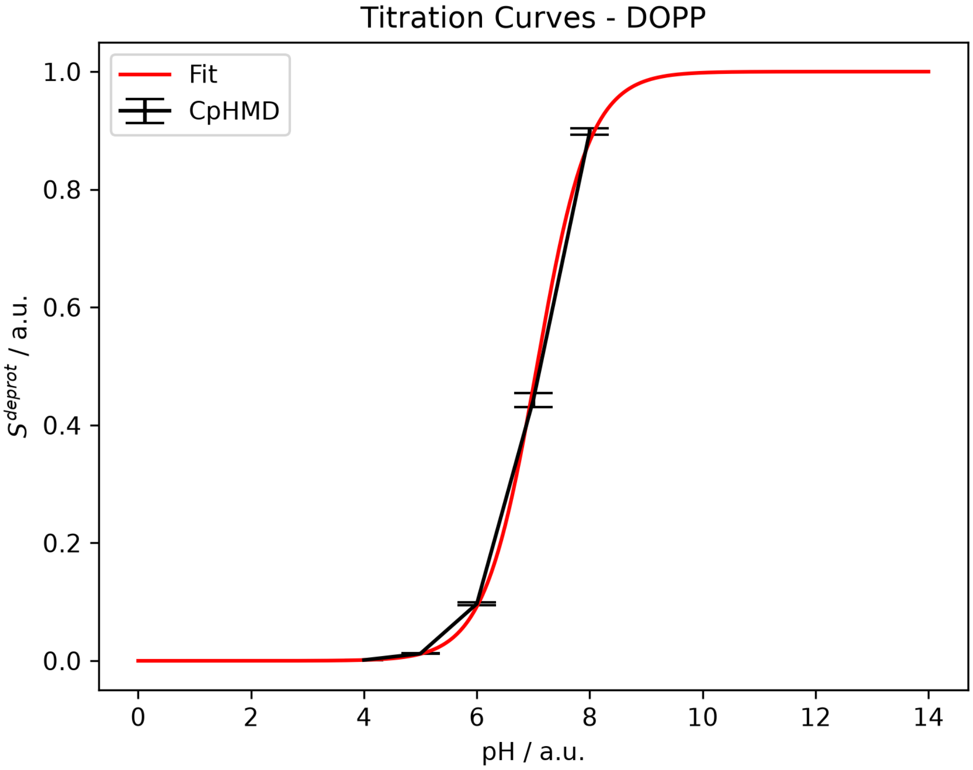


Figure 42: DOPP titration curve in a 5% mol/mol membrane DOPP, along with DOPE (47.5%) and DOPC (47.5%)

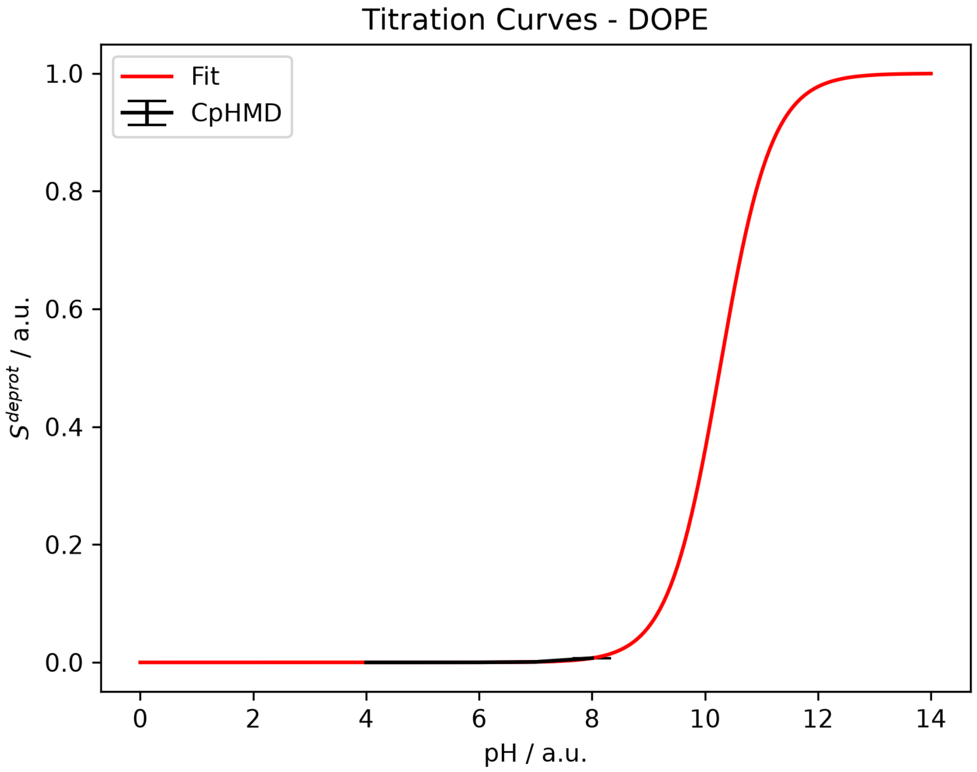



Figure 43: DOPE titration curve in a 5% mol/mol membrane DOPP, along with DOPE (47.5%) and DOPC (47.5%): DOPE (here in the role of host lipid) is set as titratable but stays protonated along the whole studied pH range

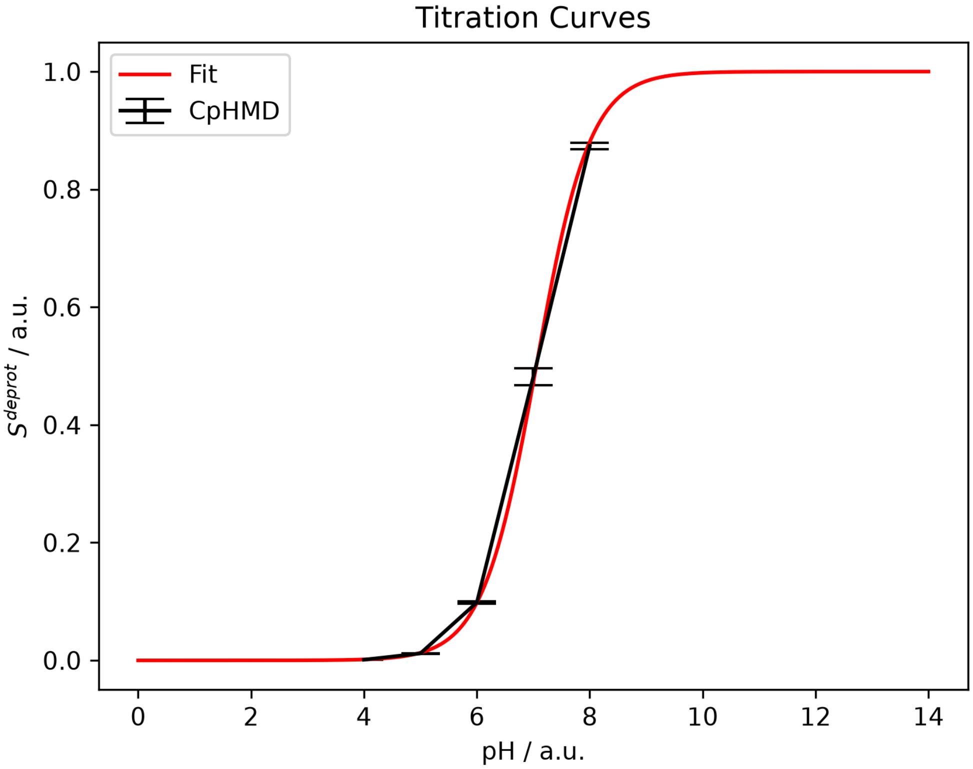


Figure 44: POPI3P titration curve in a 5% mol/mol membrane POPI3P hosted by DOPC

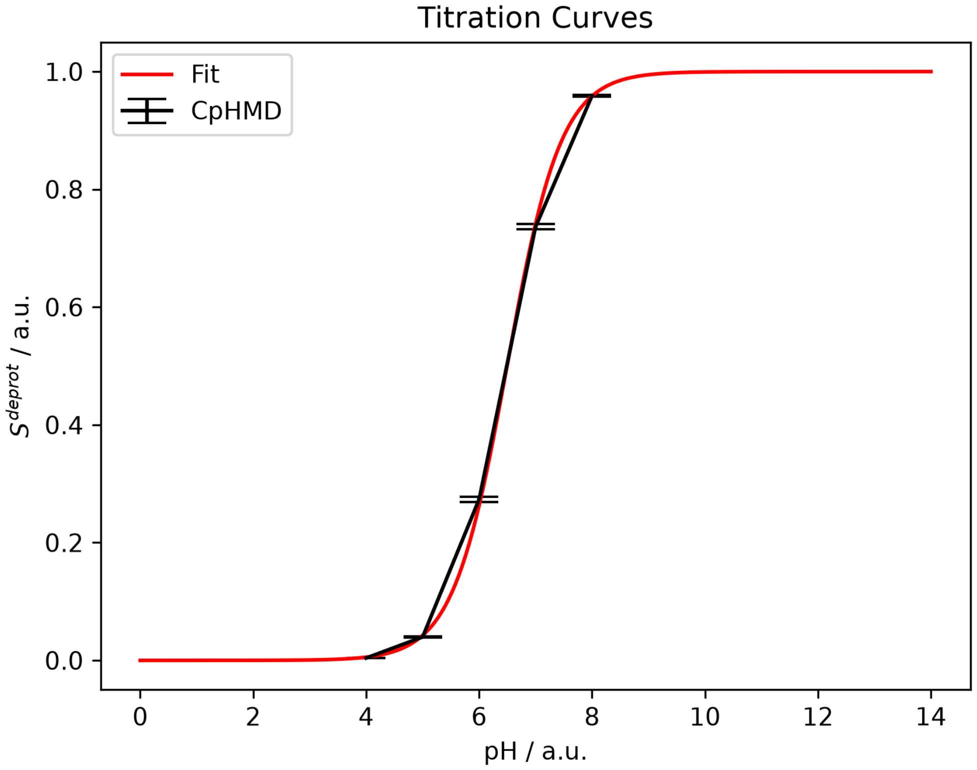


Figure 45: POPI4P titration curve in a 5% mol/mol membrane POPI4P hosted by DOPC

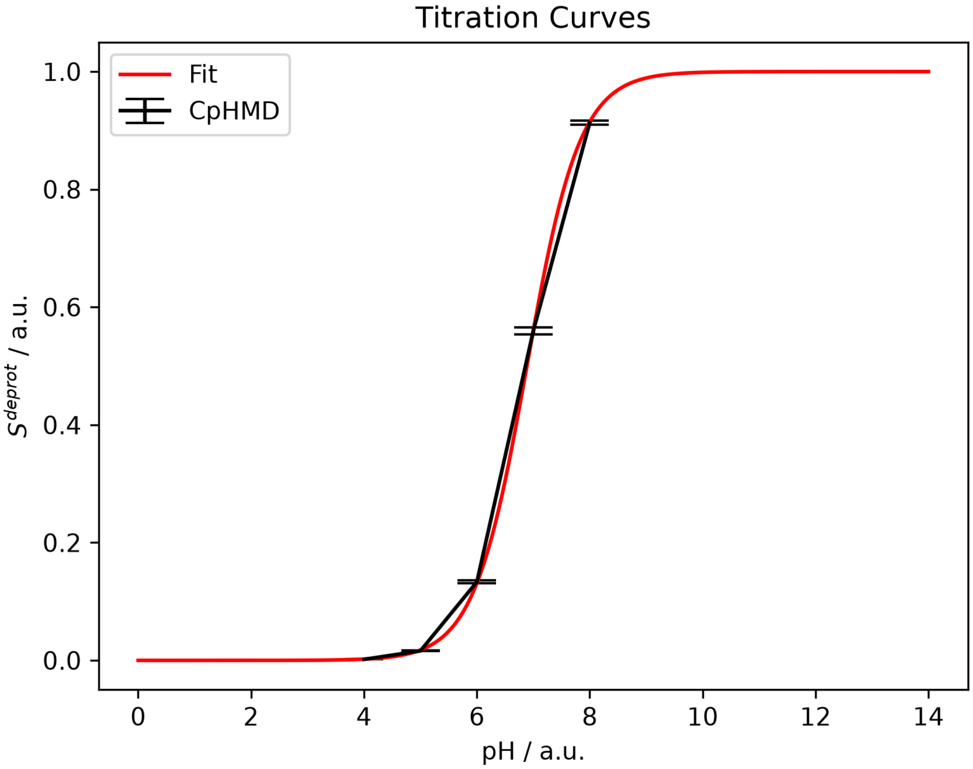


Figure 46: POPI5P titration curve in a 5% mol/mol membrane POPI5P hosted by DOPC

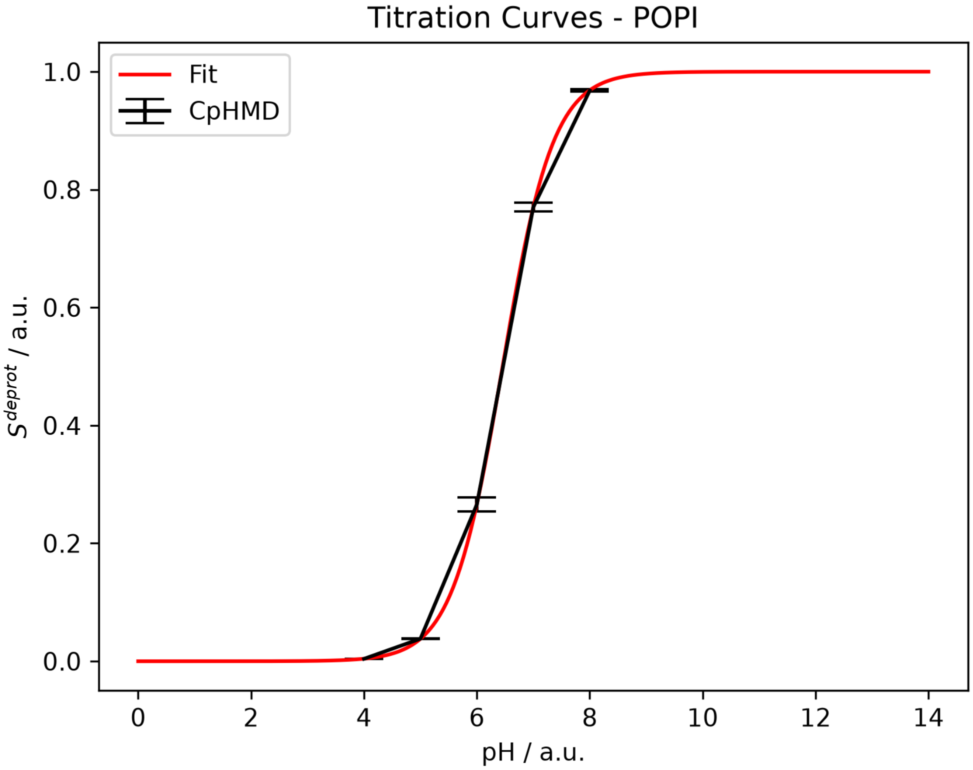


Figure 47: POPI3P titration curve in a 5% mol/mol membrane POPI3P hosted by equimolar mixture of DOPC and DOPE

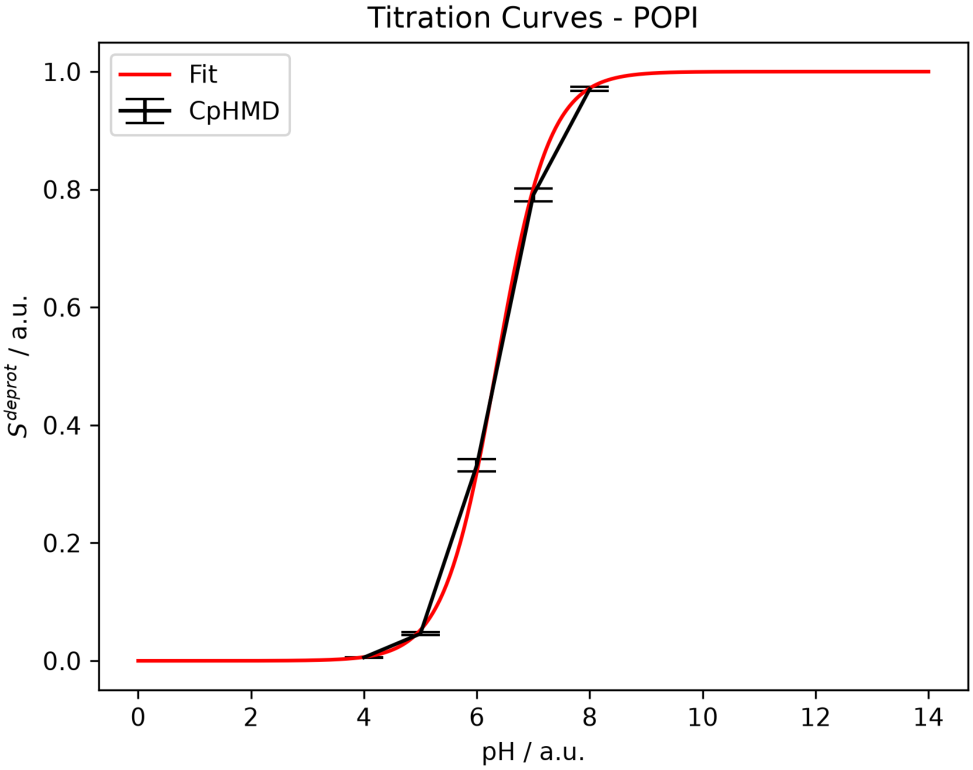


Figure 48: POPI4P titration curve in a 5% mol/mol membrane POPI4P hosted by equimolar mixture of DOPC and DOPE

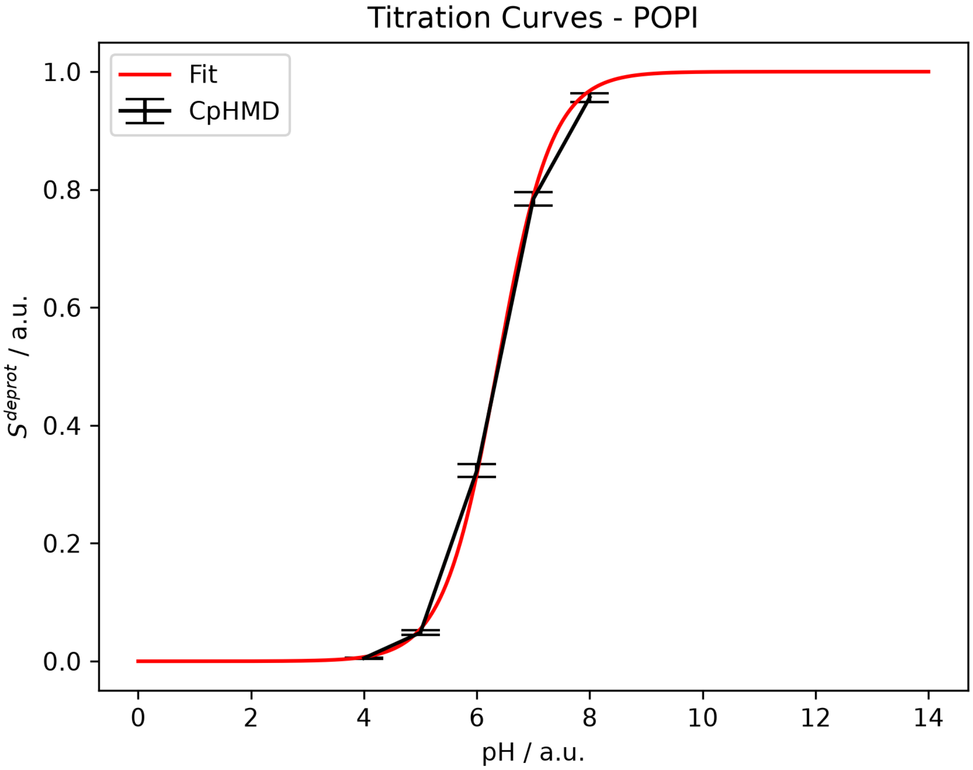


Figure 49: POPI5P titration curve in a 5% mol/mol membrane POPI5P hosted by equimolar mixture of DOPC and DOPE

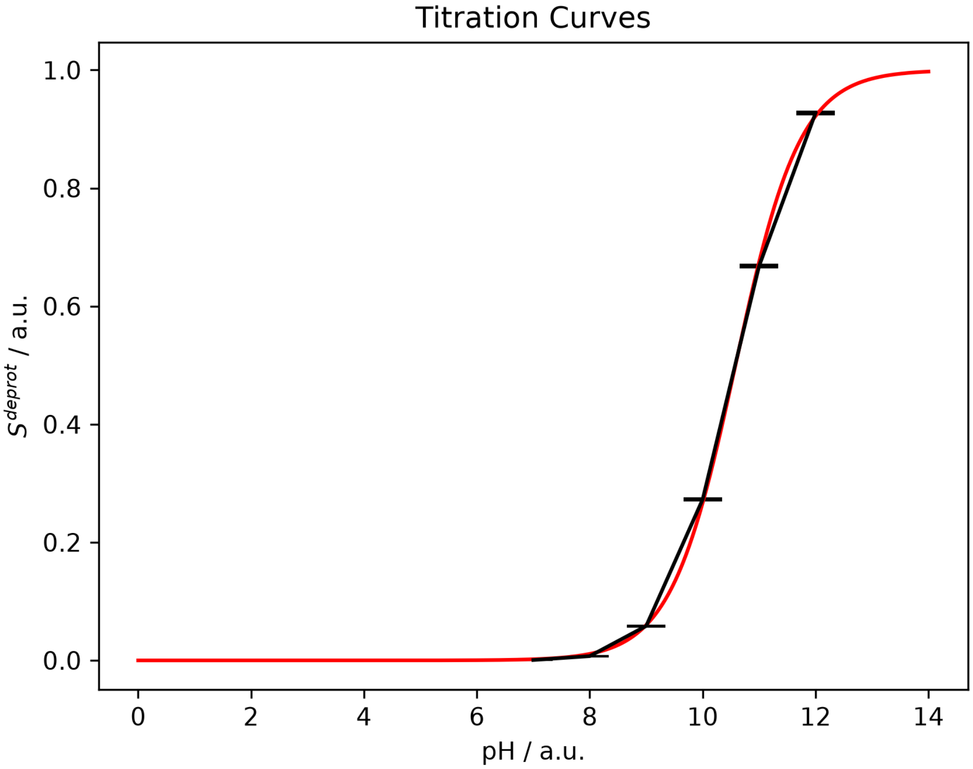


Figure 50: POPE titration curve 30% mol/mol hosted by POPC

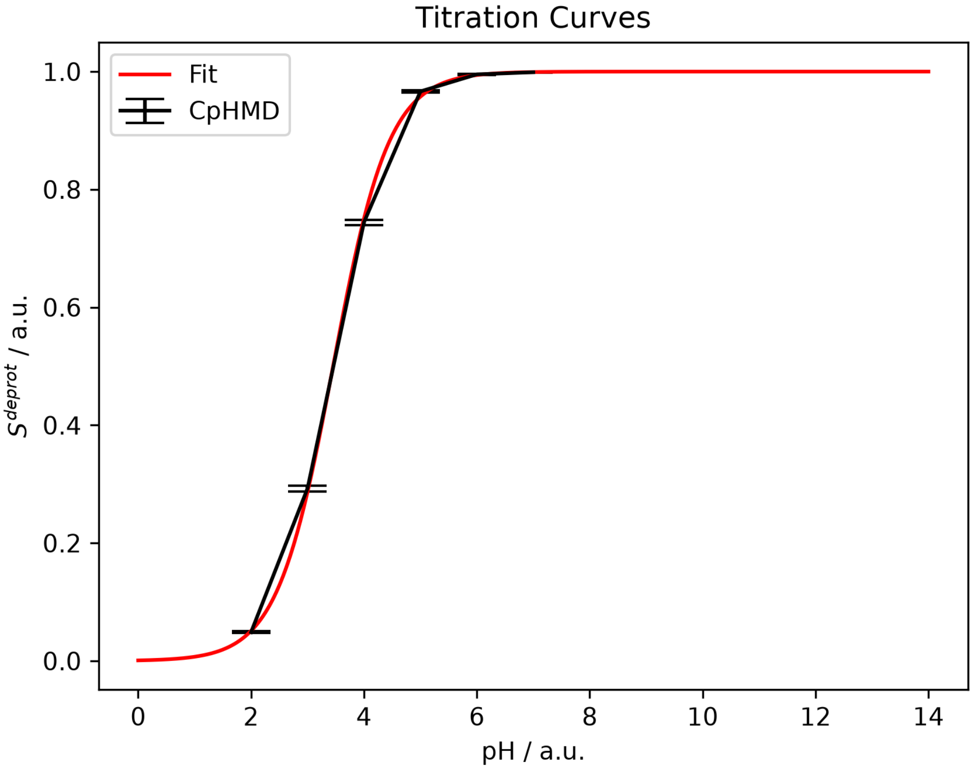


Figure 51: POPS titration curve 14% mol/mol hosted by POPC

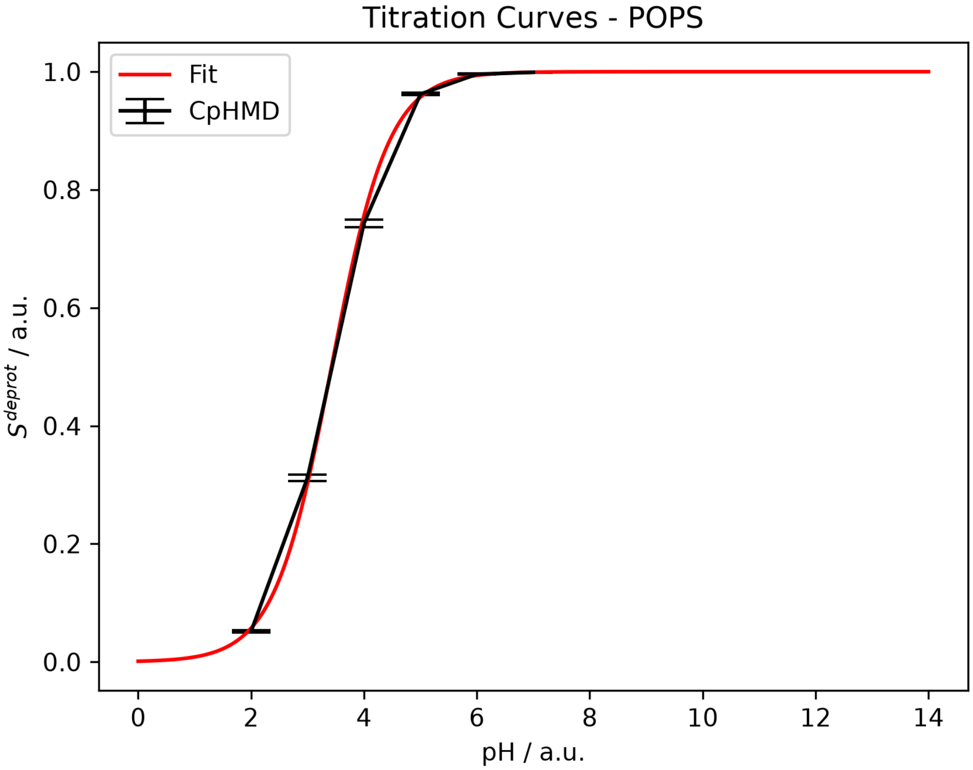


Figure 52: POPS titration curve 15% mol/mol hosted by POPE 30% mol/mol and 55% mol/mol POPC

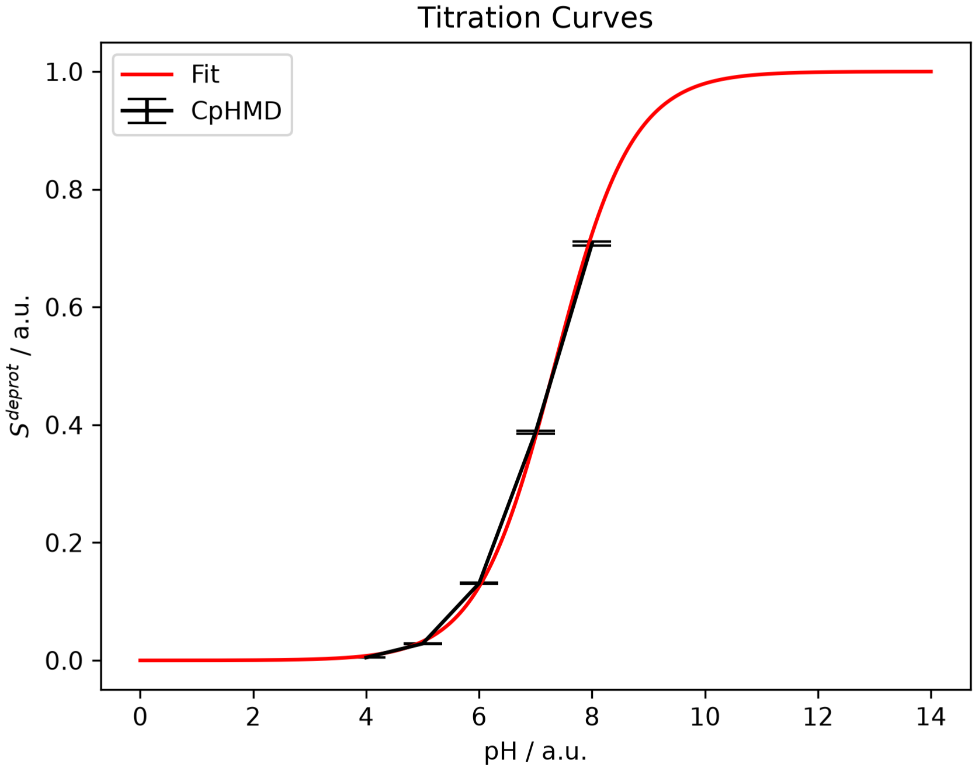


Figure 53: Palmitic acid titration curve 40% mol/mol hosted by DOPC

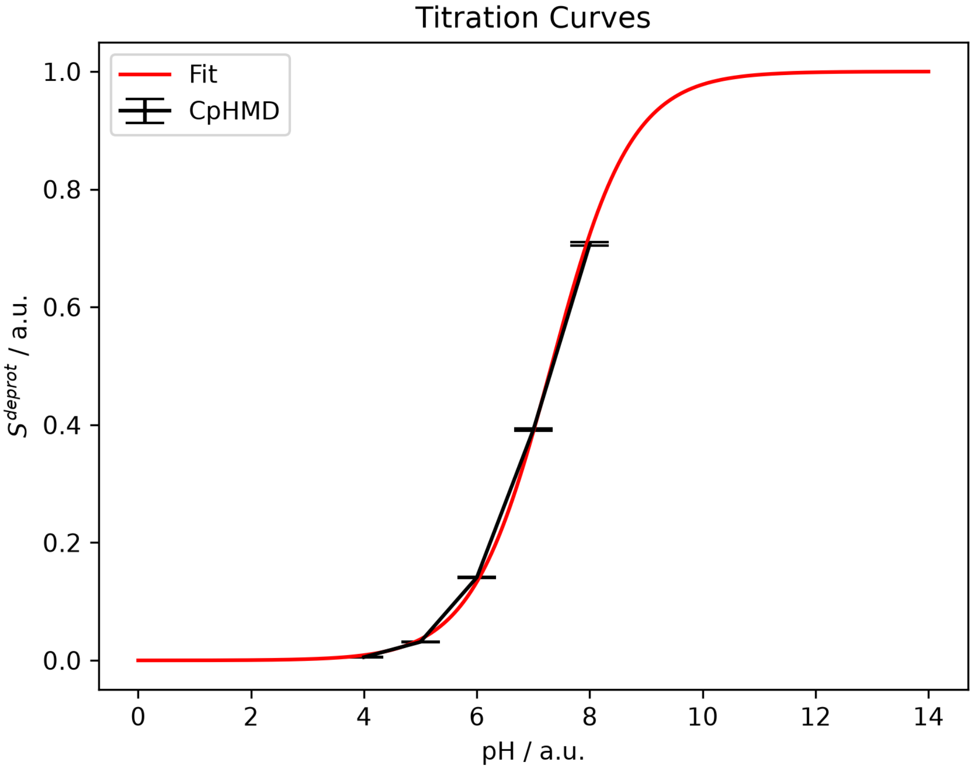


Figure 54: Arachidic acid titration curve 40% mol/mol hosted by DOPC

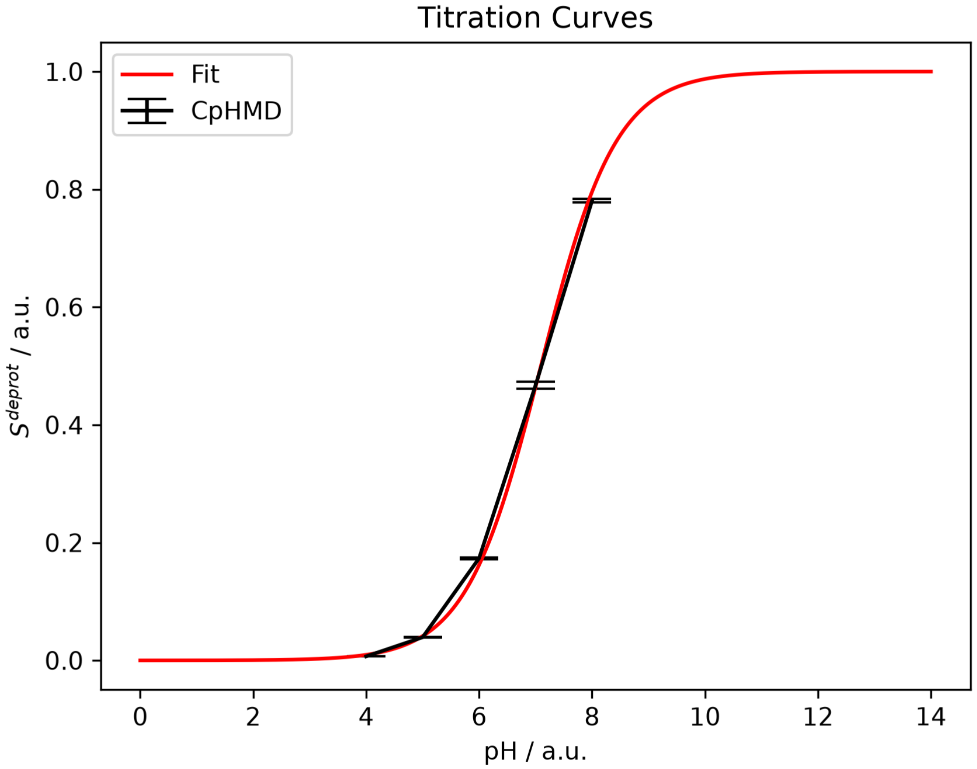


Figure 55: Arachidonic acid titration curve 40% mol/mol hosted by DOPC

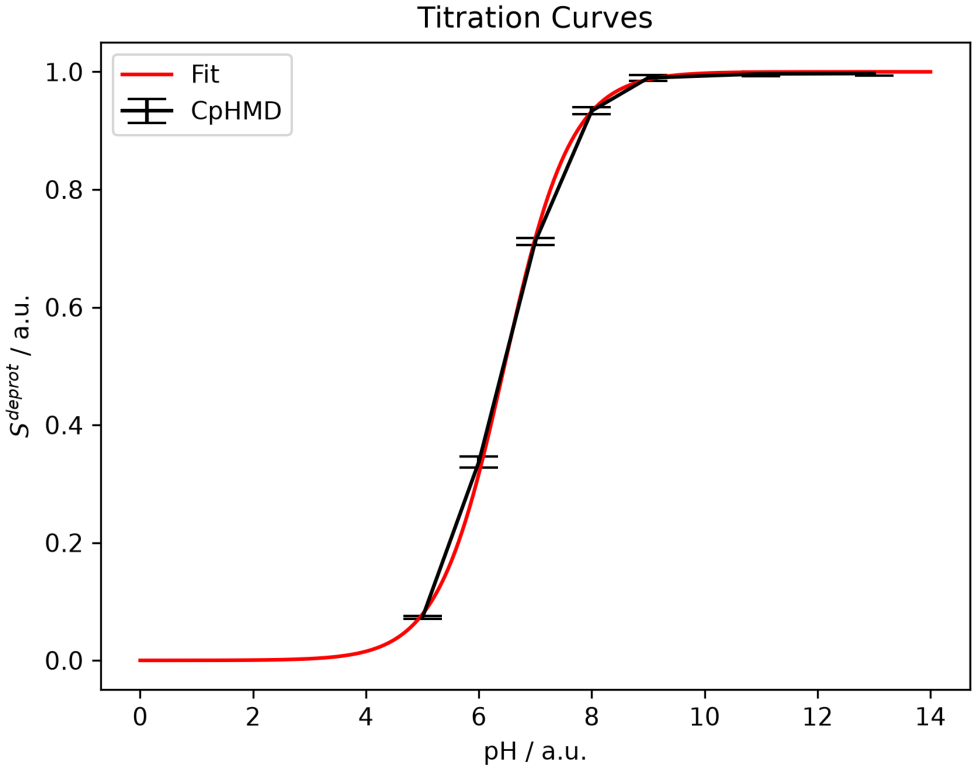


Figure 56: Azelaoyl-PAF titration curve 30% mol/mol hosted by POPC

### Results - additional material regarding membrane bilayer simulations

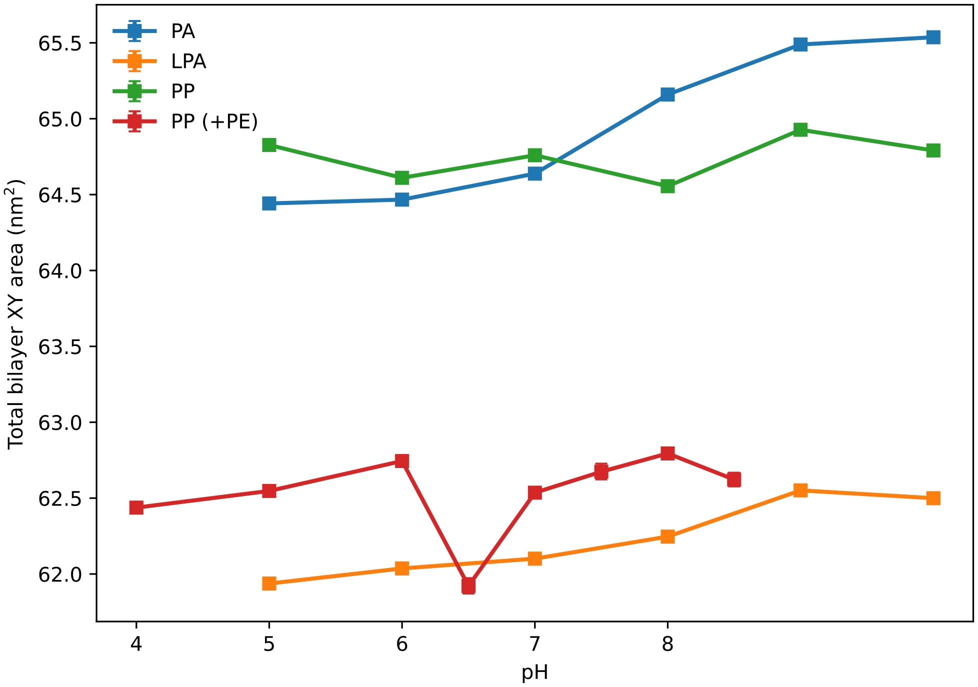


Figure 57: Total bilayer area (100 lipids per leaflet) for DOPA, LPA, DOPP and the DOPP (hosted by DOPC/DOPE mixture) in blue, orange, green and red respectively

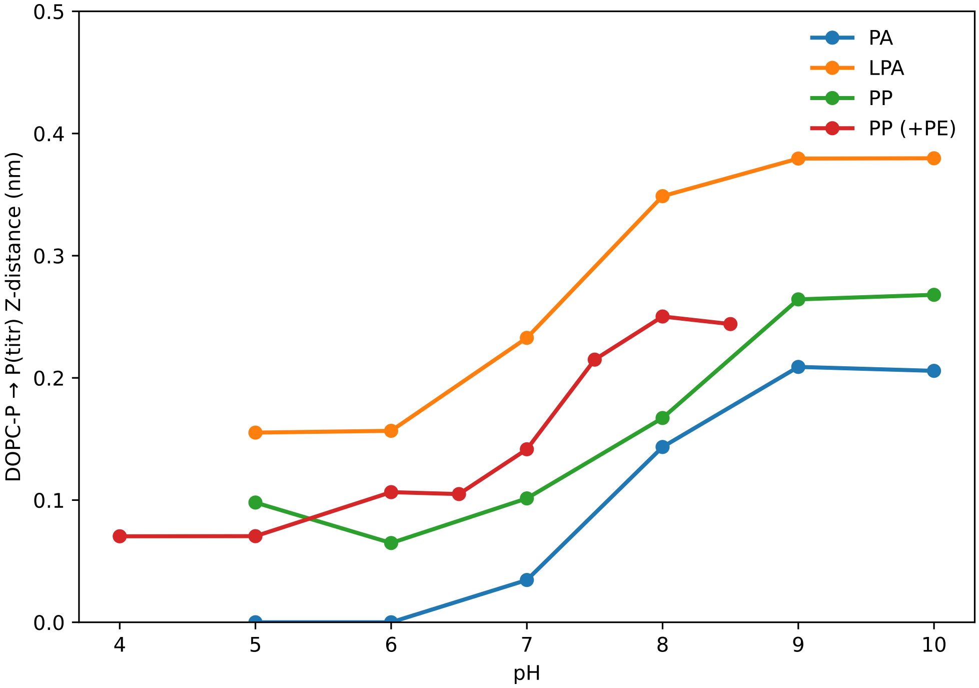


Figure 58: Distance on the Z-axis between the density mass peaks of the DOPC-Phoshorous atom and the Phosphorous of the titratable Phosphate group for DOPA, LPA, DOPP and the DOPP (hosted by DOPC/DOPE mixture) in blue, orange, green and red respectively. Positive values mean that the titratable phosphate atom is moving from the DOPC plane of phosphate atoms towards the bulk solvent.

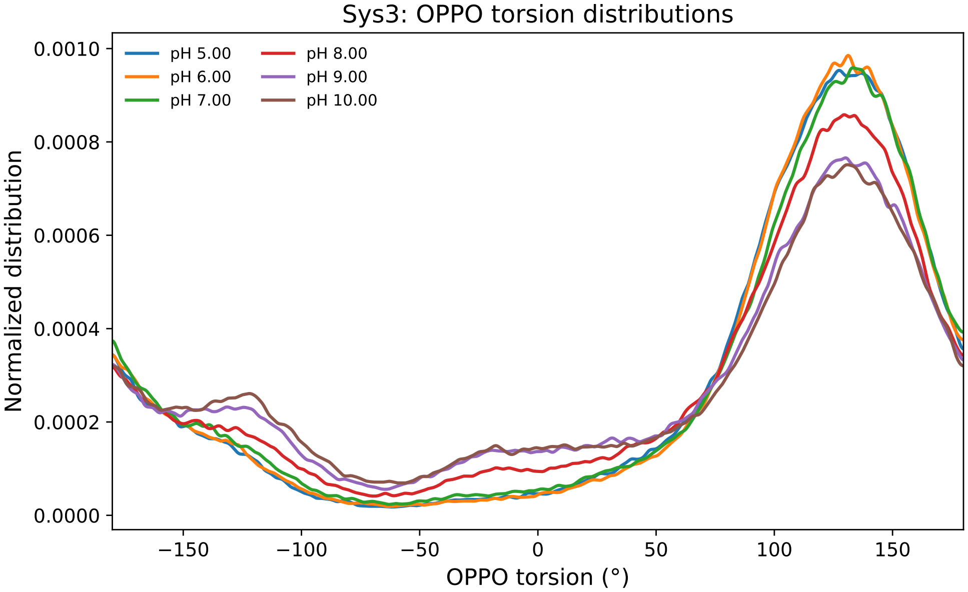


Figure 59: Pseudo-dihedral angle distribution: O-P-P-O (O12, P1, P2 and O22 atoms in the CHARMM36 lipid nomenclature) at different pH values for the DOPP/DOPC system. Values of $\pm 180$ degrees mean that the opposite oxygen atoms maximize their distance, whereas values of $\pm 70$ degrees are proper of staggered conformation, observed for example for Lipid-II in bacterial membranes. [1]

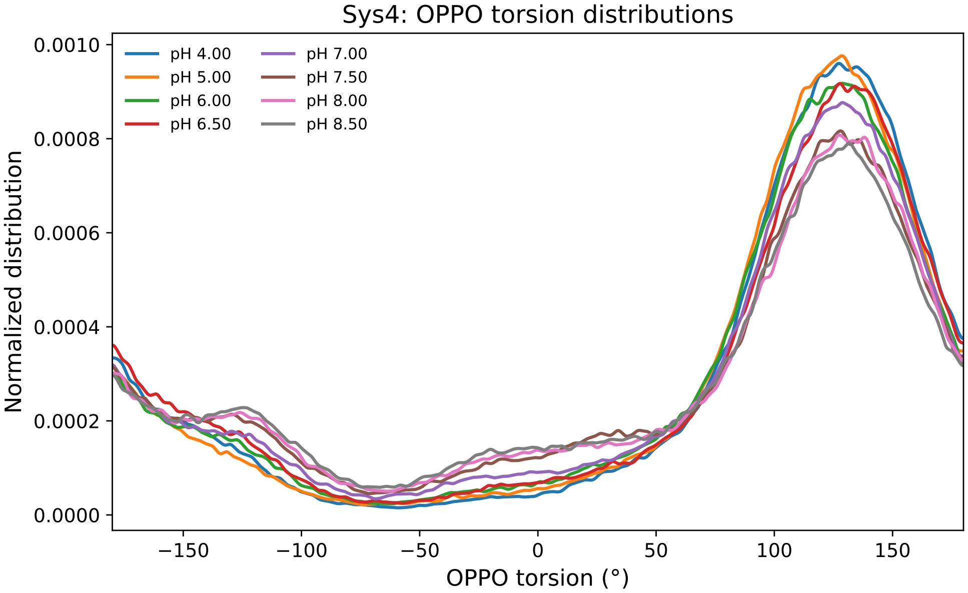


Figure 60: Pseudo-dihedral angle distribution: O-P-P-O (O12, P1, P2 and O22 atoms in the CHARMM36 lipid nomenclature) at different pH values for the DOPP/DOPE/DOPC system

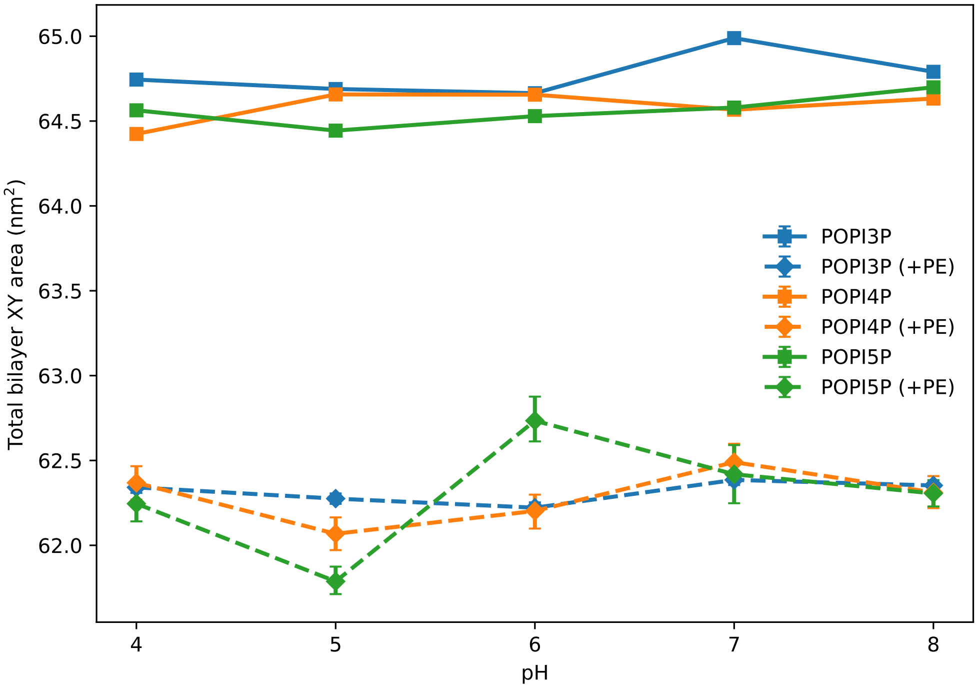


Figure 61: Total bilayer area (100 lipids per leaflet) for POPI3P, POPI4P and POPI5P in blue, orange and green respectively. Filled line and square datapoints for the systems with DOPC has host lipid, dahshed line and rhombus datapoints for systems hosted by an equimolar mixture of DOPE and DOPC. Notably the concentration of POPIxP lipids is just 5% meaning that it is unlikely to observe larger APL changes upon deprotonation.

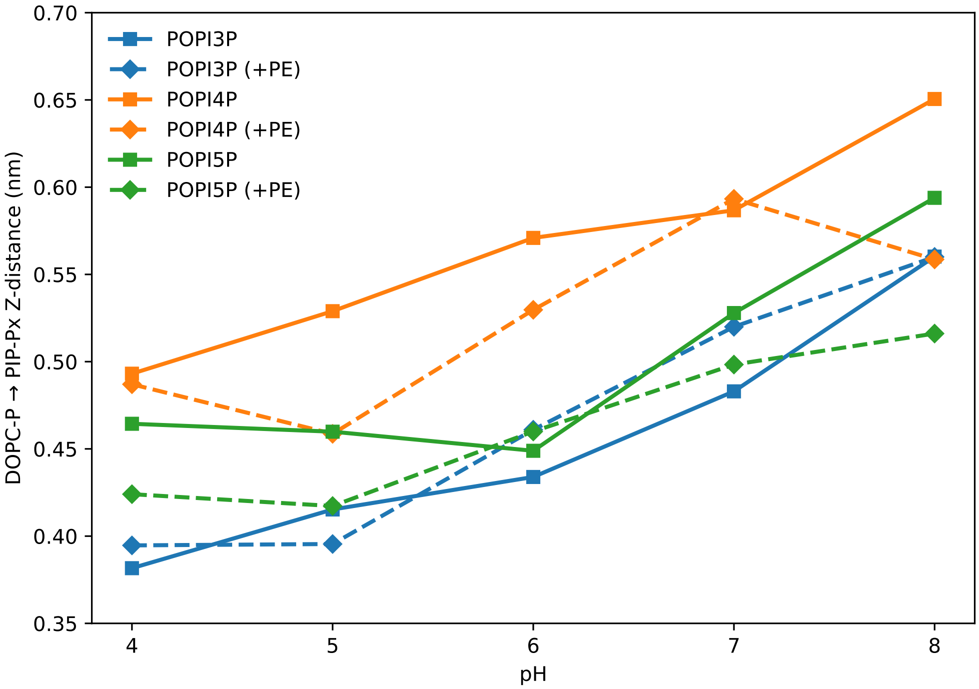


Figure 62: Distance on the Z-axis between the density mass peaks of the DOPC-Phoshorous atom and the Phosphorous of the titratable Phosphate group for POPI3P, POPI4P and POPI5P in blue, orange and green respectively. Filled line and square datapoints for the systems with DOPC has host lipid, dahshed line and rhombus datapoints for systems hosted by an equimolar mixture of DOPE and DOPC. Larger positive distances indicate that the titratable phosphate grouos protrudes more to the bulk solvent, a movement accompained by larger headgroup hydration (see main Results Figure **??**)

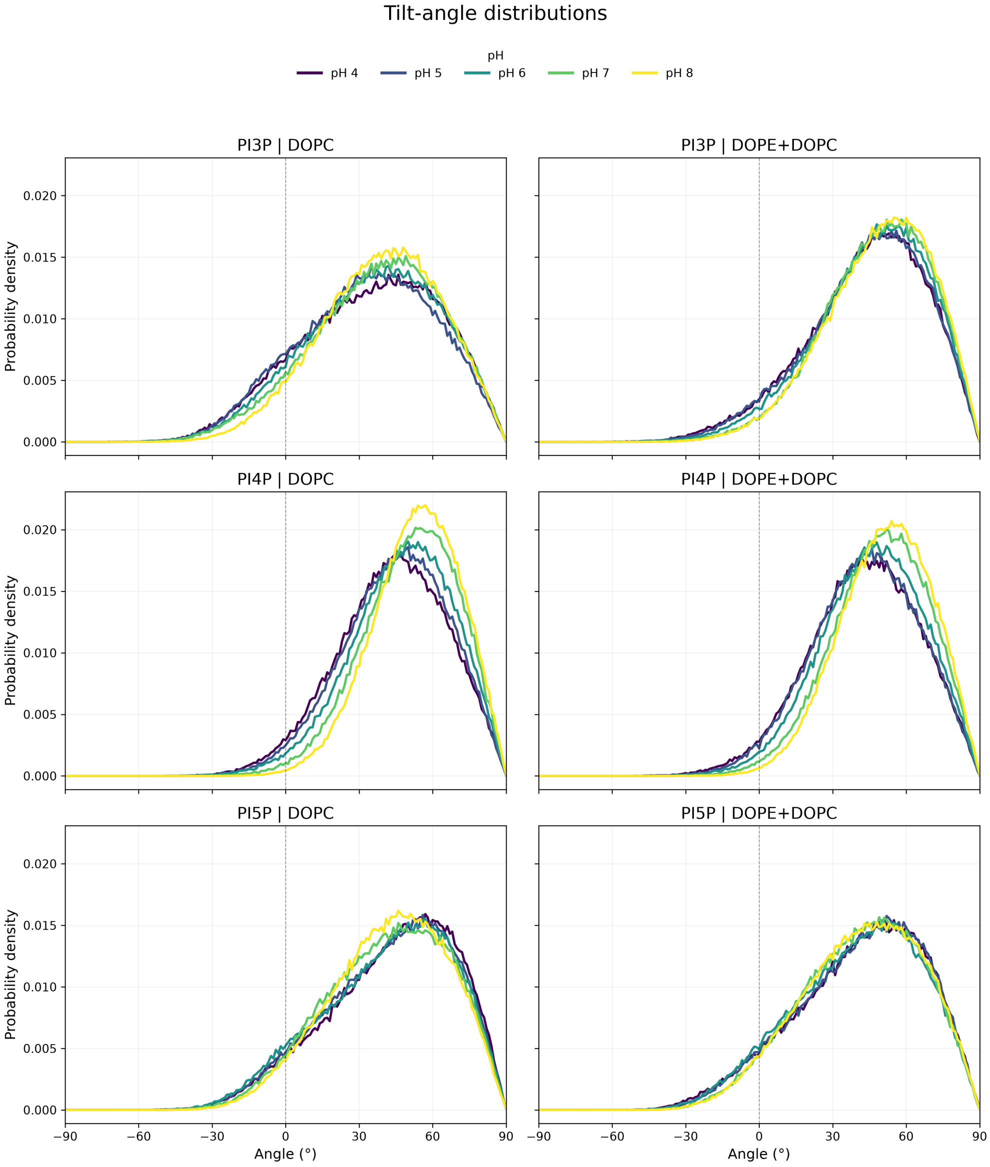


Figure 63: Tilt angle (C11 $\rightarrow$ C14 vector vs. membrane normal) probability distributions

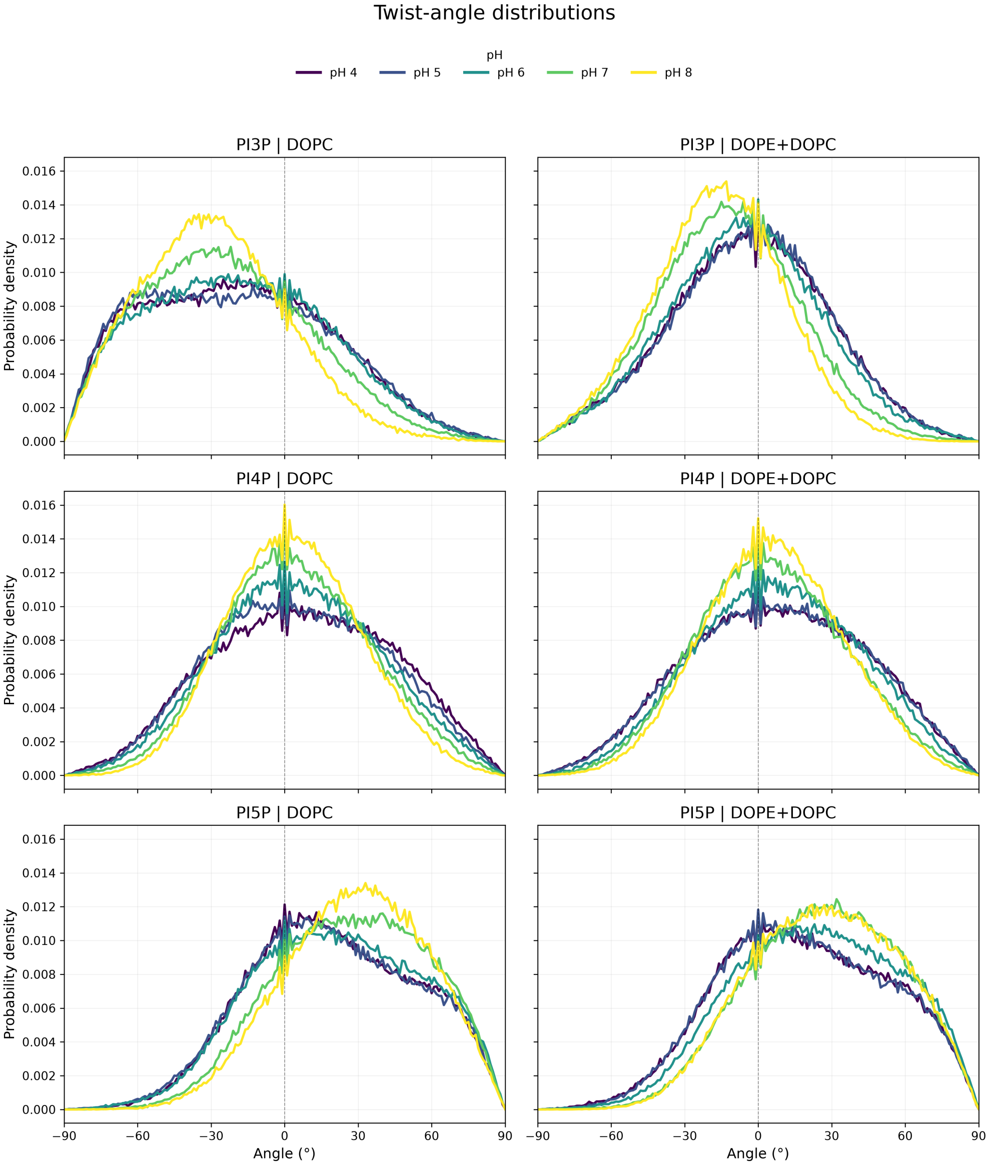


Figure 64: Twist angle (C13 $\rightarrow$ C15 vector vs. membrane normal, in our simulations the Z-axis) probability distributions

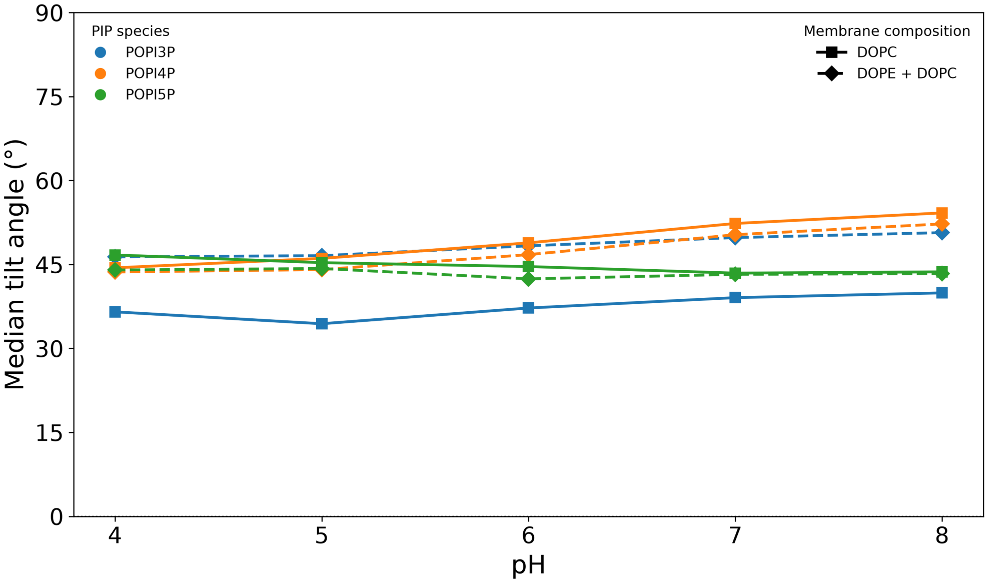


Figure 65: Median tilt (C11 → C14) angle of the inositol ring

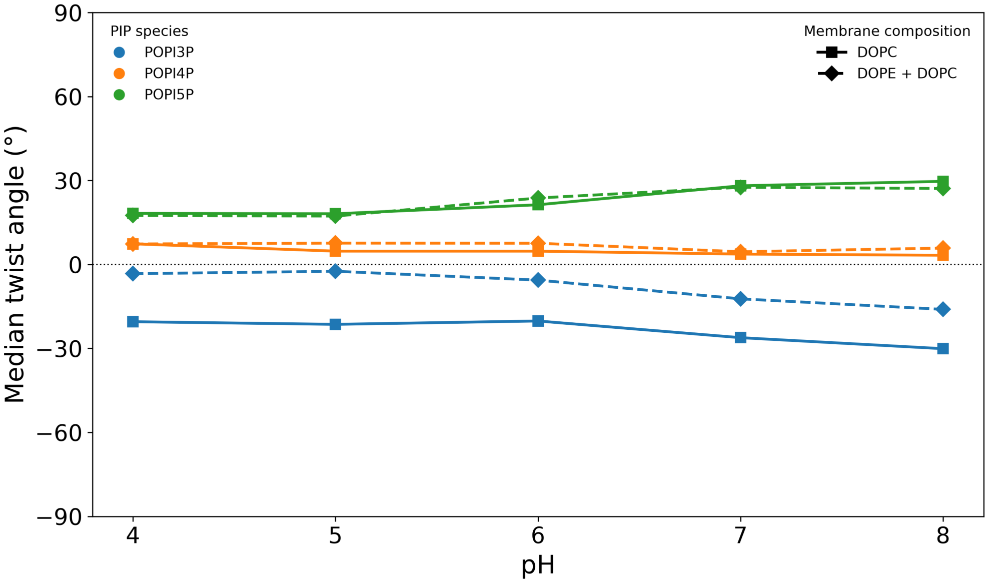


Figure 66: Mediant twist (C13 → C15 vector vs membrane normal) angle of the inositol ring

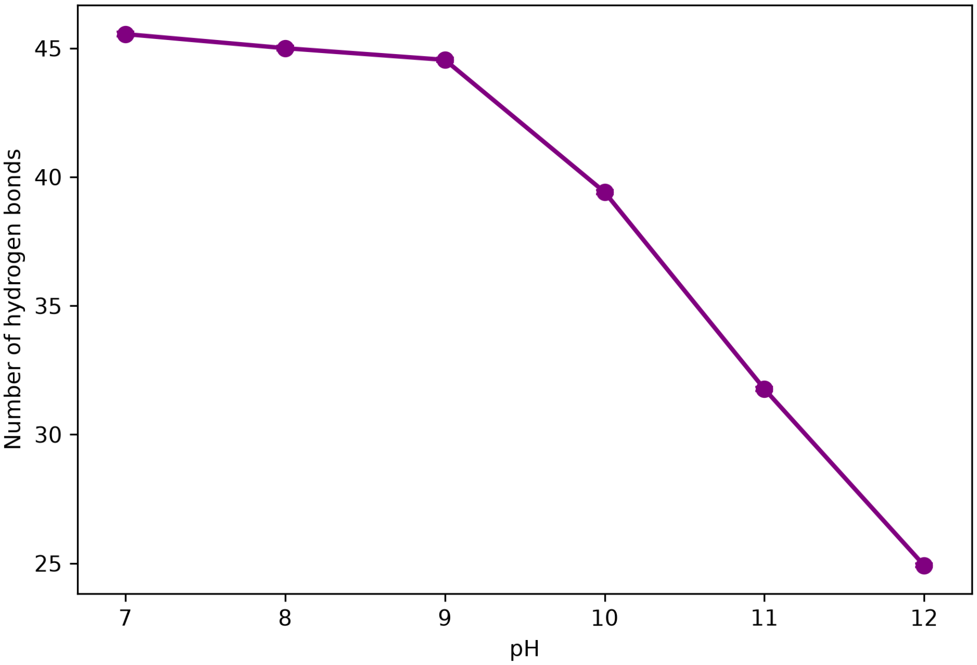


Figure 67: Number of hydrogen bonds between POPE primary amine group and other lipid atoms along the different simulated pH values

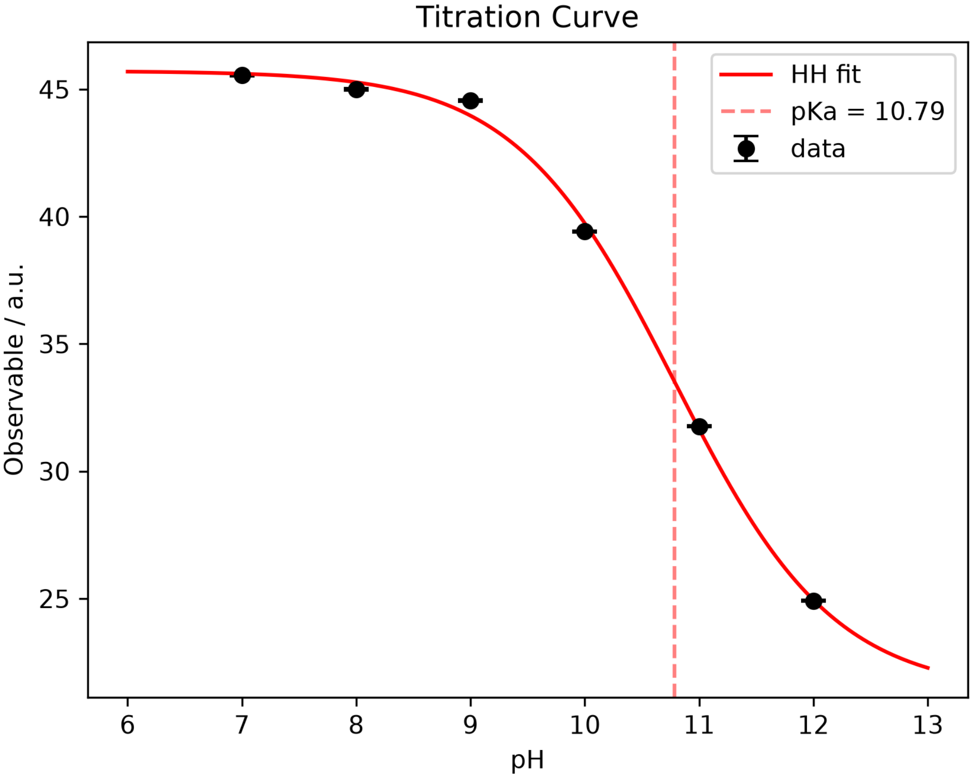


Figure 68: Titration curves of POPE lipid (30 mol/mol hosted by POPC) fitted using the number of hydrogen bonds established by POPE primary amine as observable to fit the Henderson-Hasselbach equation.

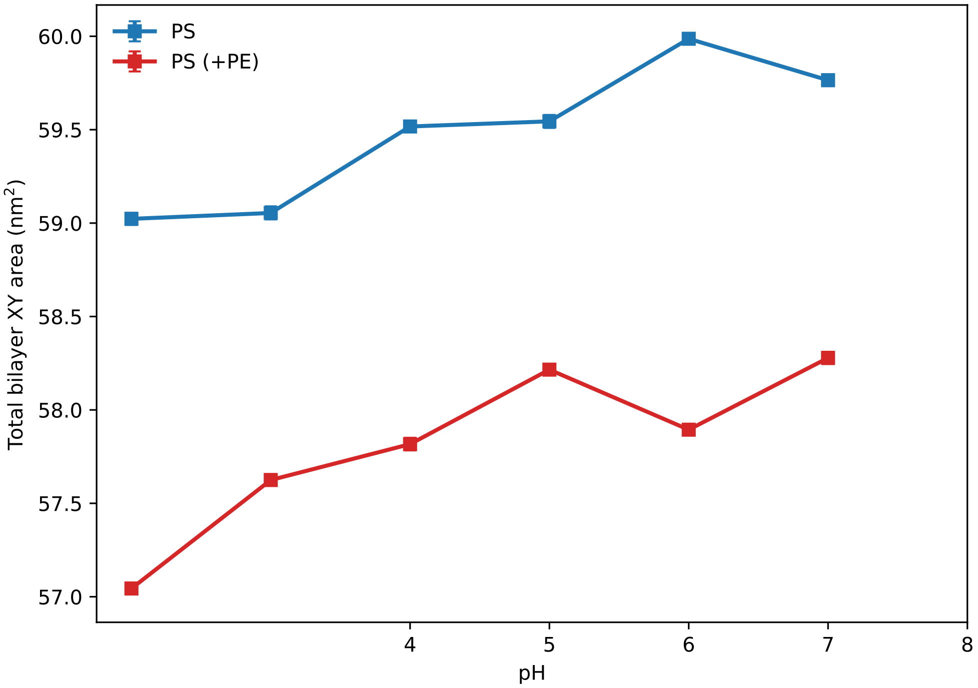


Figure 69: Total bilayer area (100 lipids per leaflet) for POPS/POPC (14/86) and POPS/POPE/POPC (15/30/55)

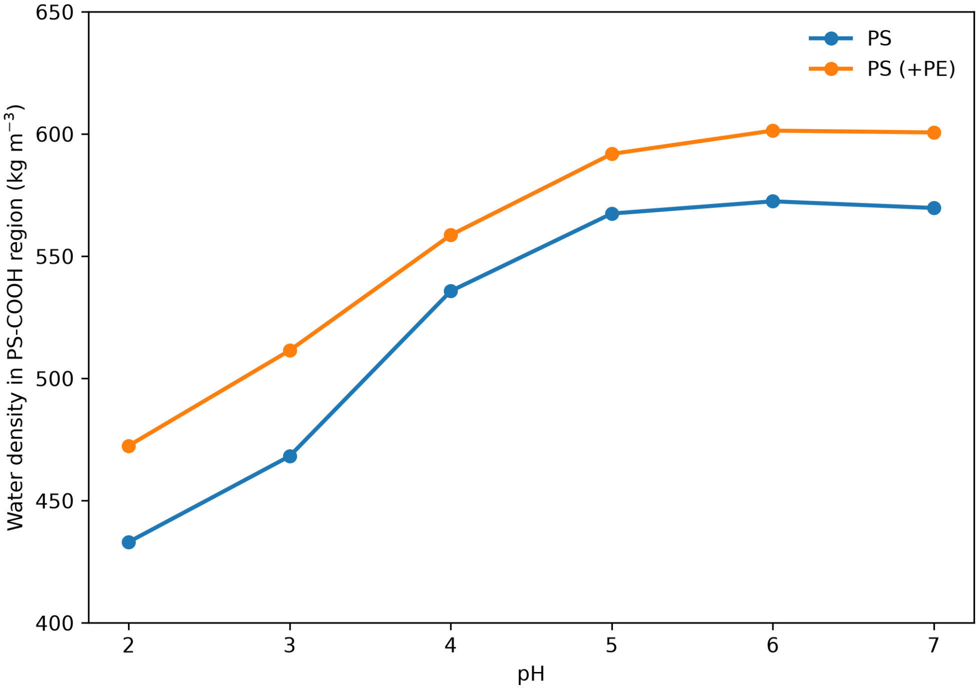


Figure 70: Mass density of water molecules at the Z-slab corresponding to the head-group region of PS carboxylic acid group (i.e., the titratatble group); showing how including PE as a host lipid increases head-group hydration, similarly to the phosphate lipids (PP, PIxP) cases

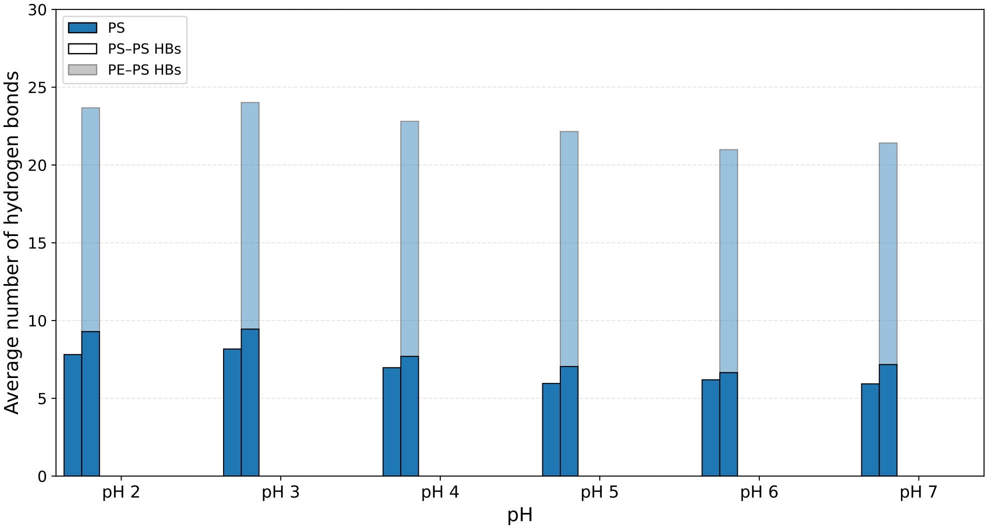


Figure 71: Average number of hydrogen bonds between PS and PS itself in the PS/PC system (column on the left) and in the PS/PE/PC system (column on the left, decomposed by PS-PS and PS-PE hydrogen bonds)

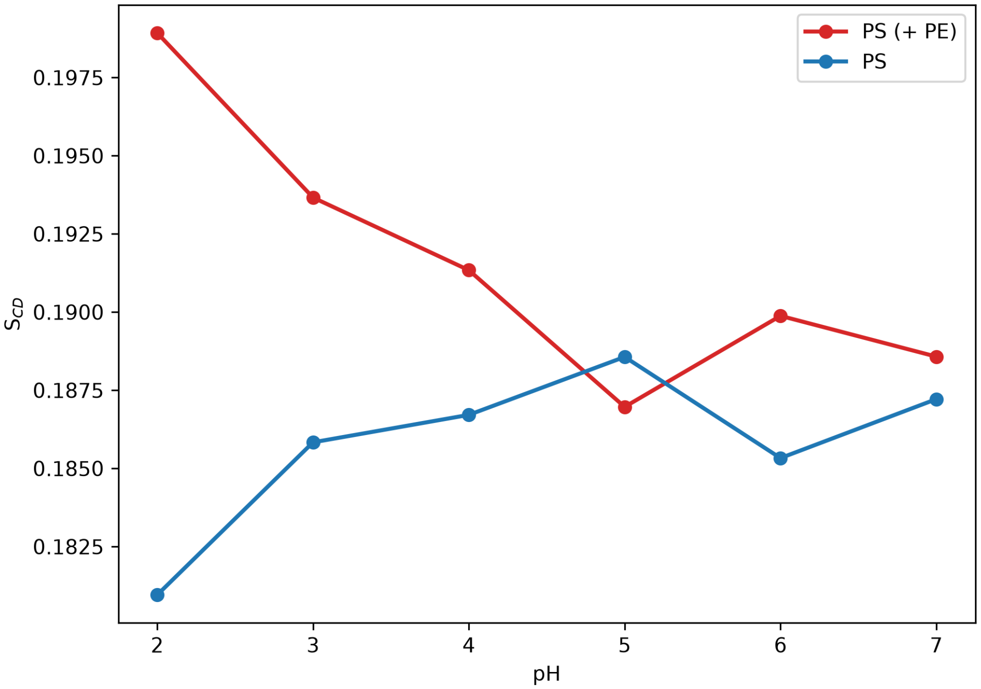


Figure 72: Deuterium order parameters of PS acyl chains for the PS/PE/PC system (red) and for the PS/PC system

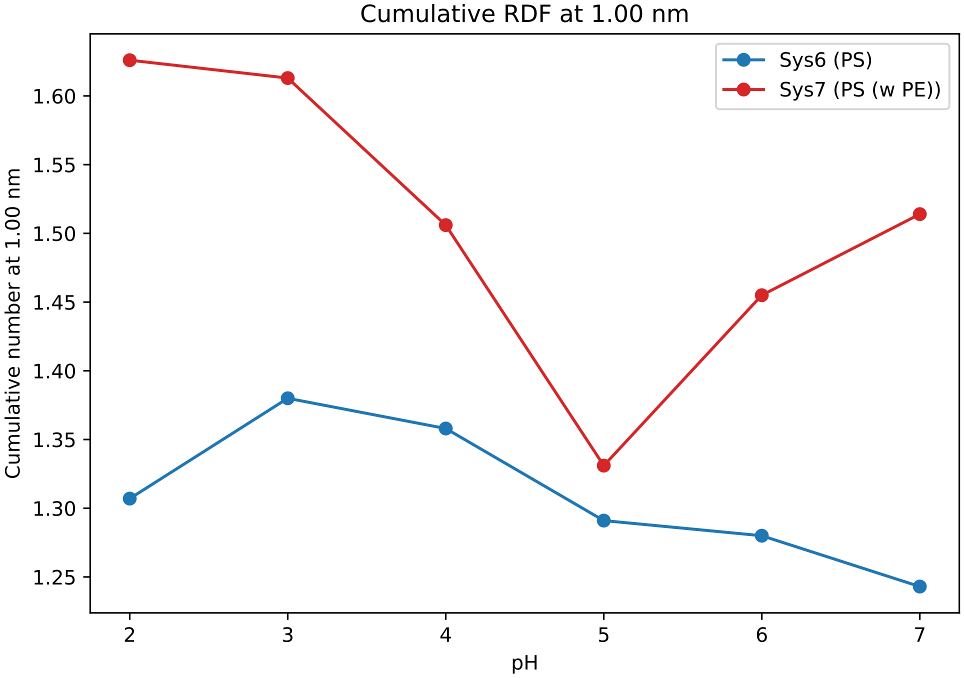


Figure 73: Value of the cumulative radial distribution function at 1.00 nm, using PS phosphate as both reference and target atom: used as a proxy of PS clustering.

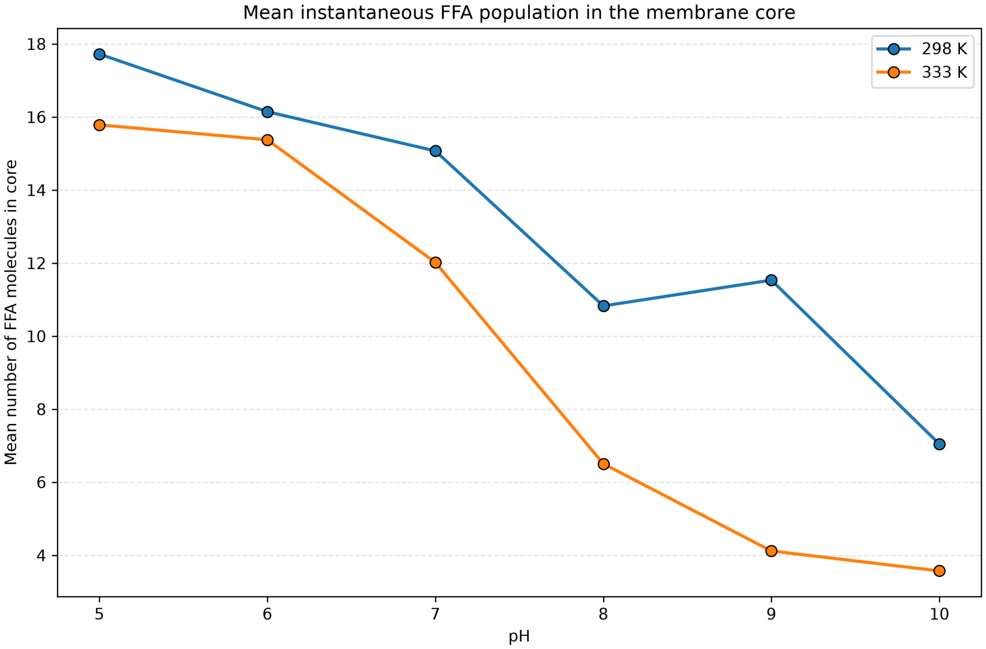


Figure 74: Mean population of Palmitic acid molecules found with their headgroup atom (C1, the carbon atom of the carboxylic acid): to be considered in the membrane core the reference atom has to be at least 1nm deeper in the membrane core compared to the C2 atom (glycerol backbone) of the host lipid DOPC

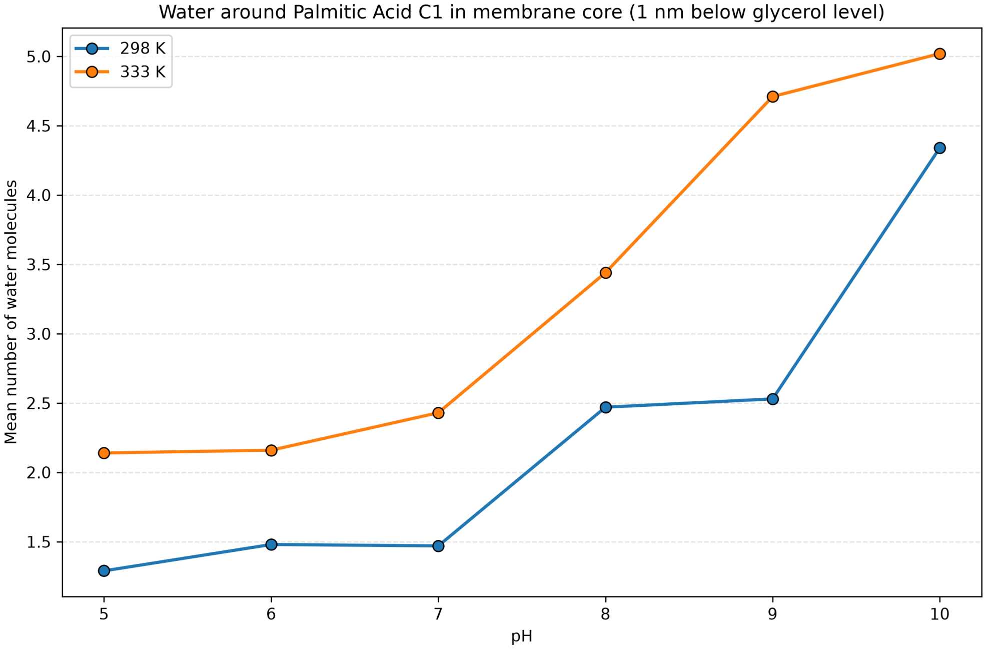


Figure 75: Average number of water molecules in a radius of 5 Å from the C1 (carbon atom of the carboxylic acid) of Palmitic acid molecules that are considered to be in the membrane core, according to the aforementioned criteria

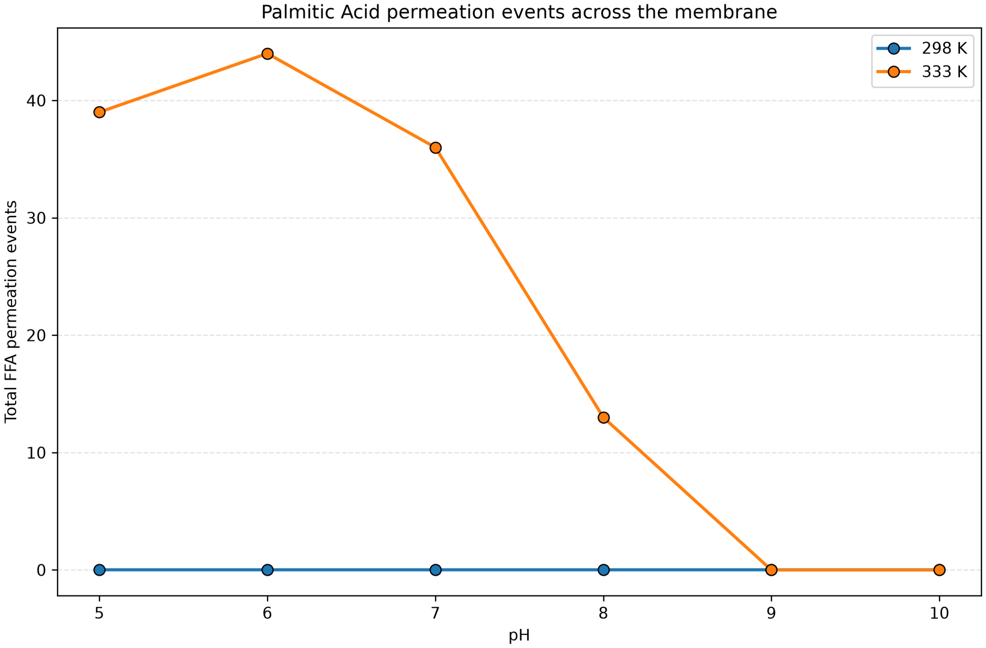


Figure 76: Number of Palmitic acid inter-leaflet translocation events (permeation), using the aforementioned criteria a Palmitic acid completes a permeation event when it goes from one leaflet surface, passing through the core, and flips to the other leaflet, in this order. Number of events over the final 950ns of 1 microsecond long simulations per pH value

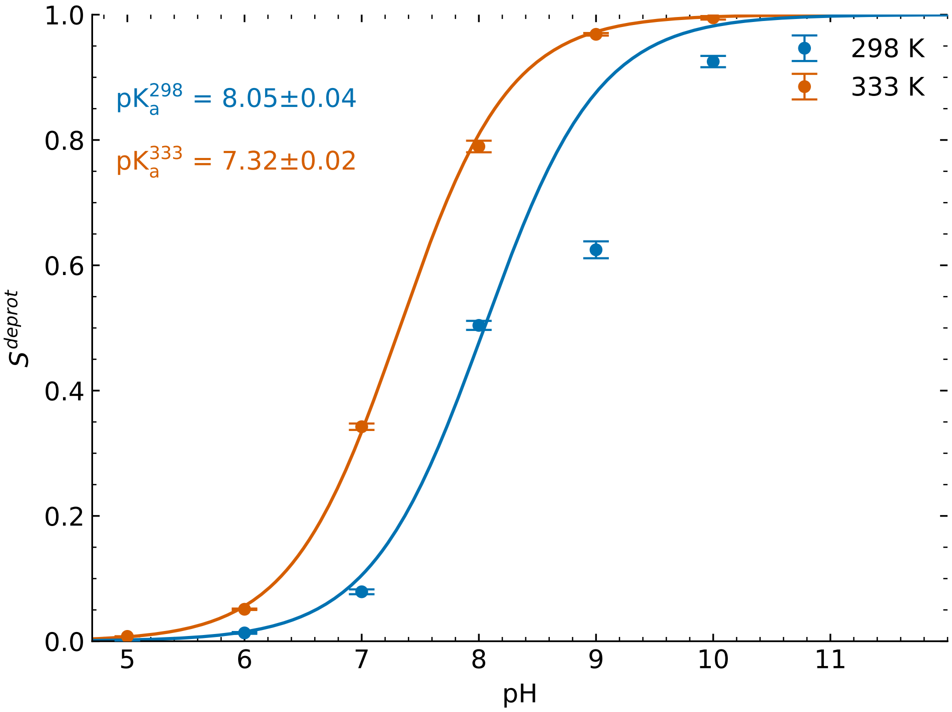


Figure 77: Titration curves of Palmitic acid (10 mol/mol) in DPPC, at 298K and at 333K. The membrane bilayer is in a gel phase at 298 and in a fluid phase at 333K.

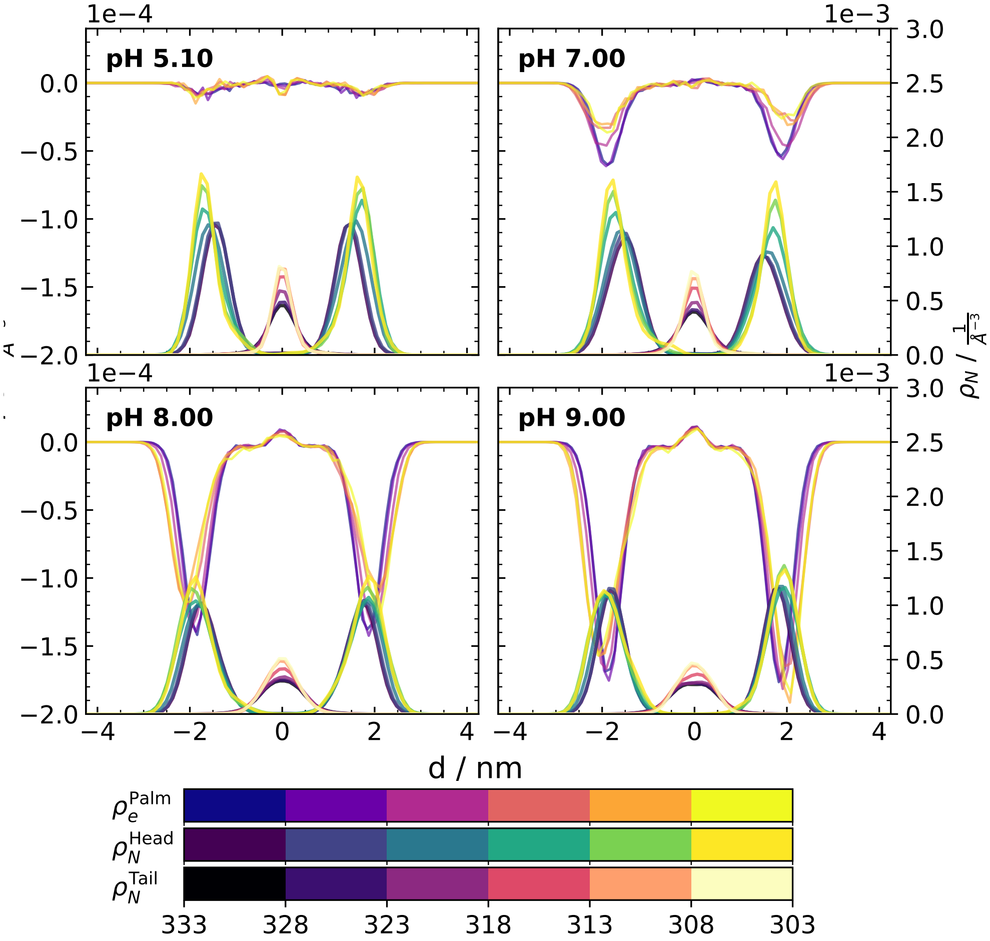


Figure 78: Number density profiles along the membrane normal ($z$-axis) of the 90:10 mol % DPPC:palmitic acid membrane at different pH values, shown for all lipids (full membrane), the palmitic acid head groups, and the palmitic acid tails. The profiles were averaged over six 50 ns blocks.

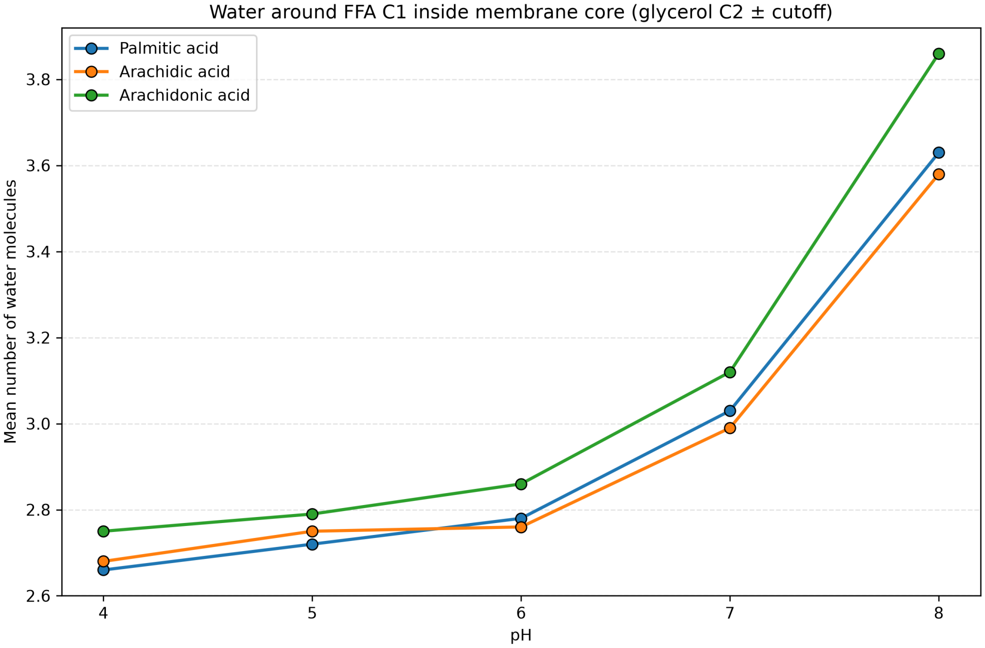


Figure 79: Number of water molecules withing a radius of 5 Å of the C1 atom (carboxylic acid carbon atom) of the FFA molecules that are in the ”membrane core” region, defined as the glycerol backbone (reference atom C2) ± 1 nm cutoff (meaning 1 nm deeper towards the membrane center)

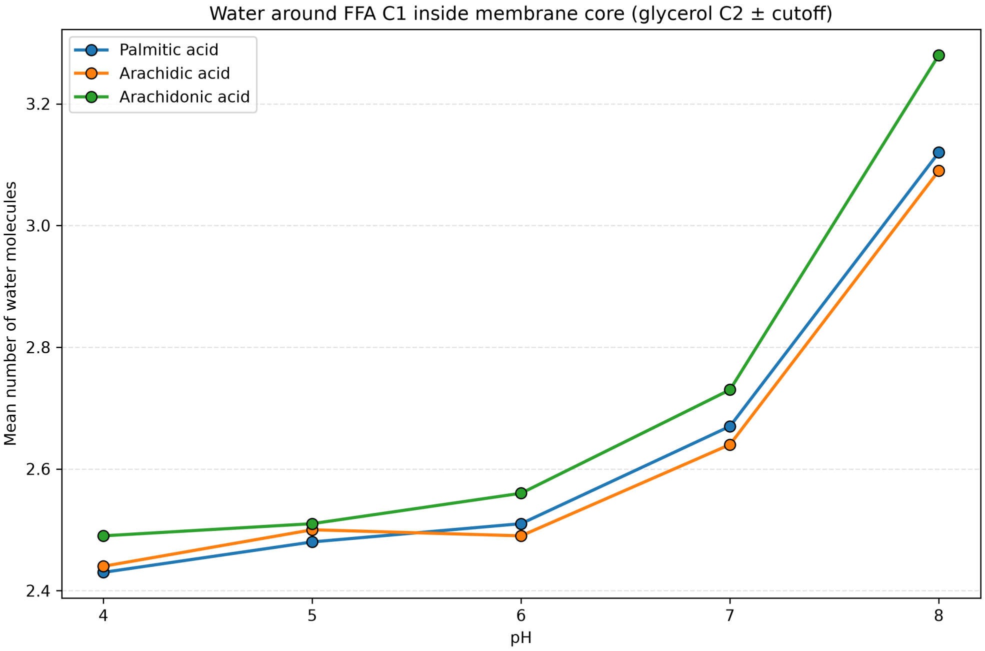


Figure 80: Number of water molecules withing a radius of 5 Å of the C1 atom (carboxylic acid carbon atom) of the FFA molecules that are in the ”membrane core” region, defined as the glycerol backbone (reference atom C2) ± 2 nm cutoff (meaning 2 nm deeper towards the membrane center). The clear difference between using a 1nm or 2nm cutoff is reducing the contribution of the more highly hydrated FFA molecules that reside closer to the surface. Nevertheless both the trends in terms of molecules species and pH remain, with Arachidonic acid displaying the most abundant hydration compared to the other species, and with carboxyl group hydration increasing at higher pH values, upon a significant extent of FFA deprotonation.

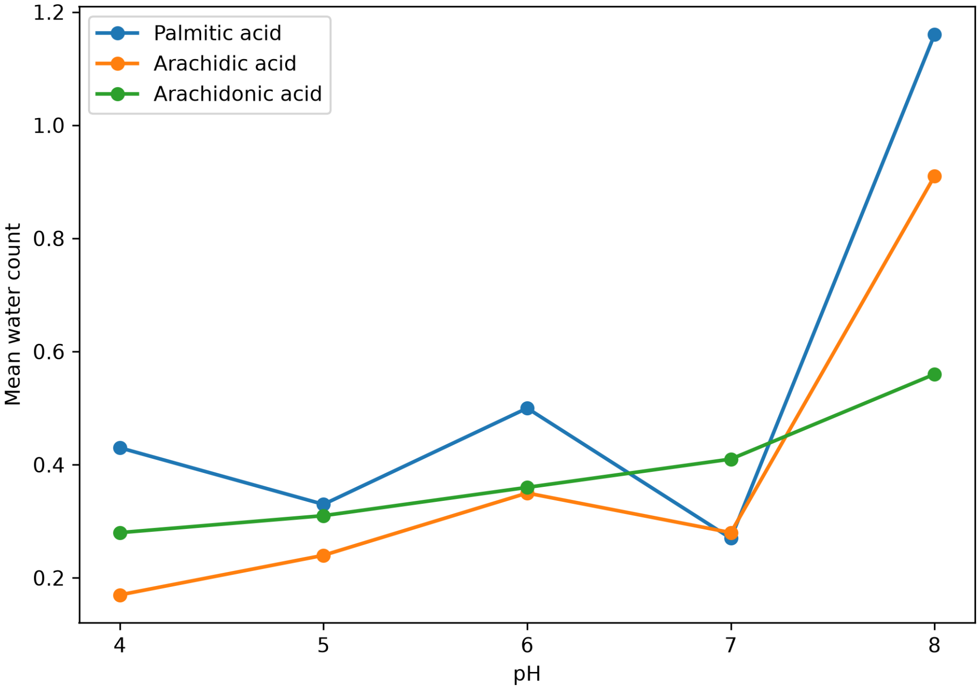


Figure 81: Number of water molecules withing a radius of 5 Å of the C1 atom (carboxylic acid carbon atom) of the FFA molecules that successfully completed a whole peremation event (upper leaflet $\rightarrow$ core $\rightarrow$ lower leaflet, or *viceversa*

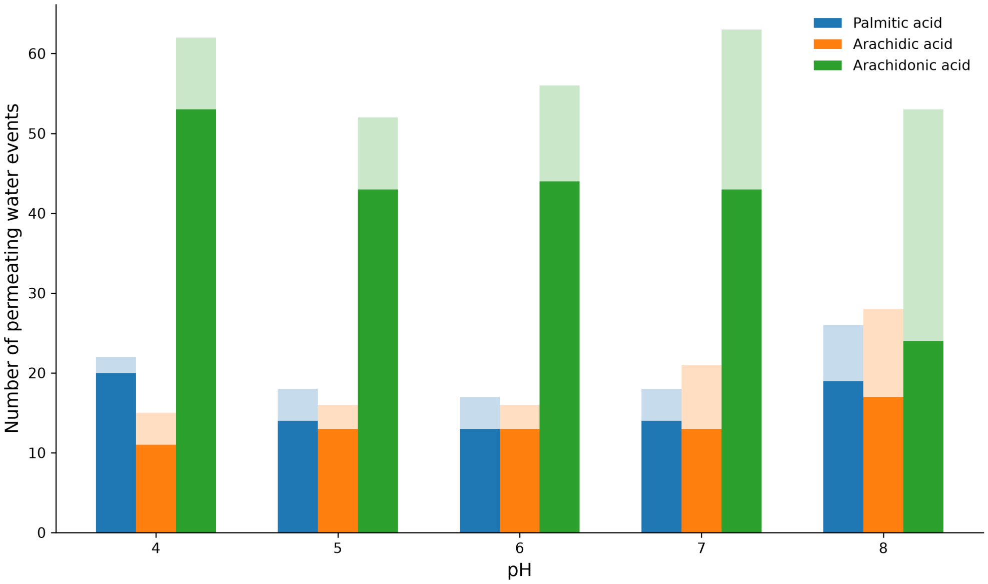


Figure 82: Number of water permeation events, decomposed by events where the permeating molecule made contact (within radius of 5 Å of the C1 atom) with a FFA carboxylic acid group when crossing the core (solid color) or permeated without making contact with the FFA head-group during the core transition (semi-transparent portion)

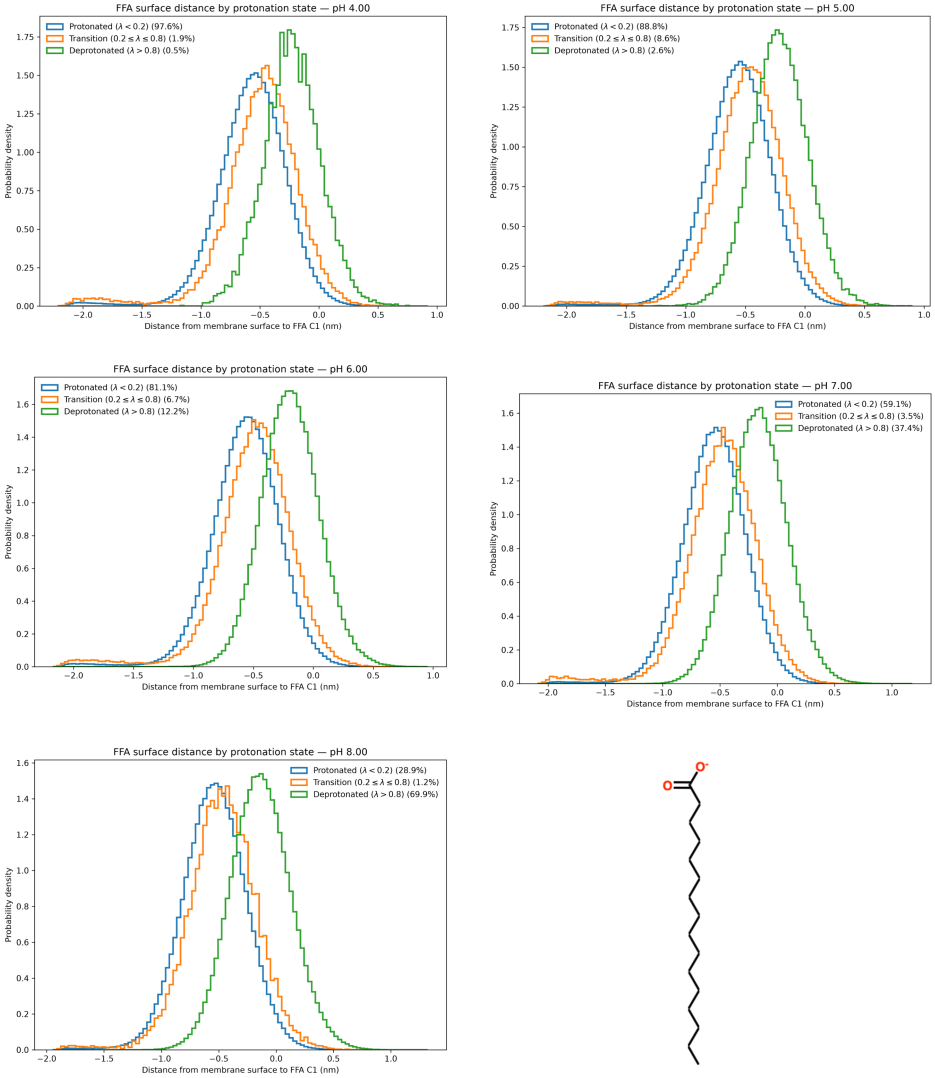



Figure 83: Histograms representing the position along the membrane normal of the Palmitic acid head-group (defined as the distance between the local surface individuated by the Phosphorous atoms of DOPC with respect to the C1 atom belonging to the carboxylic acid moiety of the FFA), for the different FFA populations (Protonated, deprotonated and the unphysical $\lambda$-coordinate states in between, defined as transition states). The histograms are normalized to have area=1 and to be all visible, the population % is still present in the legend.

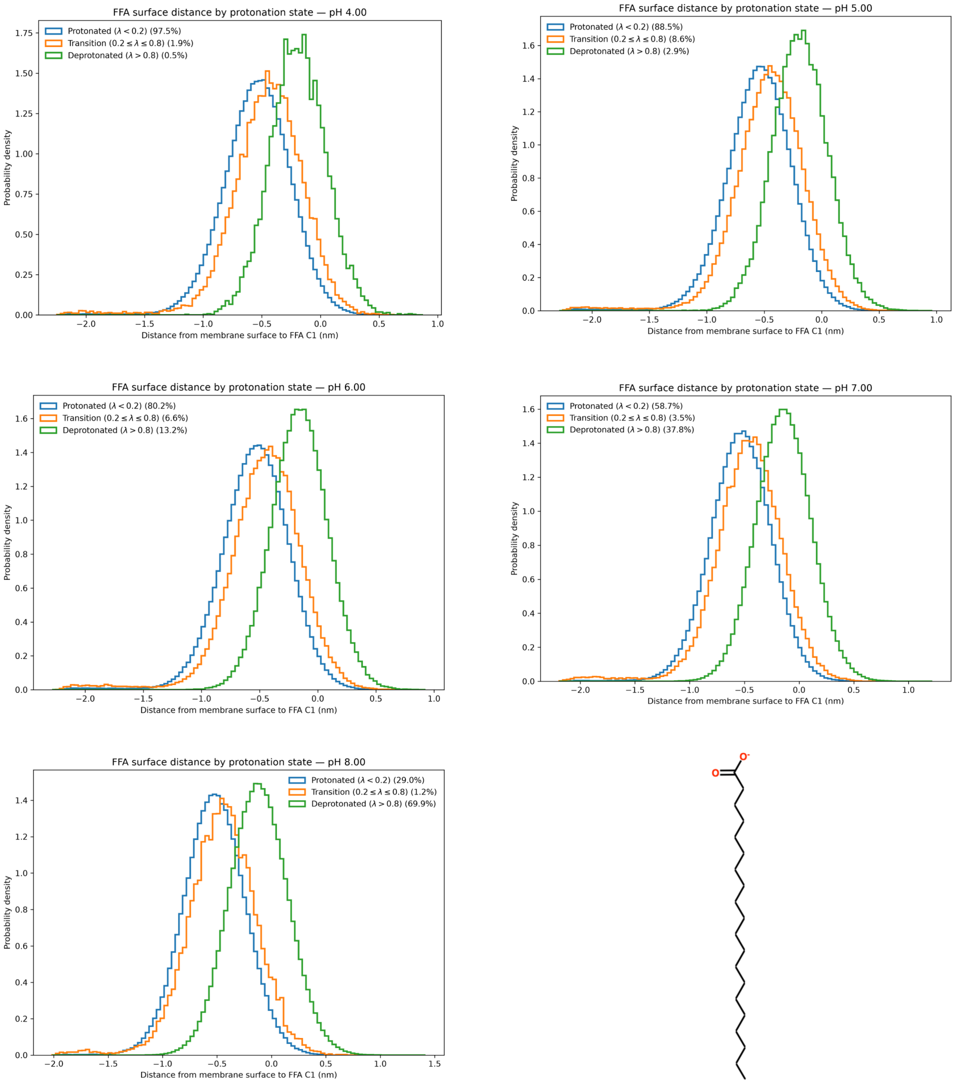



Figure 84: Histograms representing the position along the membrane normal of the Arachidic acid head-group, for the different FFA populations (Protonated, deprotonated and the unphysical $\lambda$-coordinate states in between, defined as transition states). The histograms are normalized to have area=1 and to be all visible, the population % is still present in the legend.

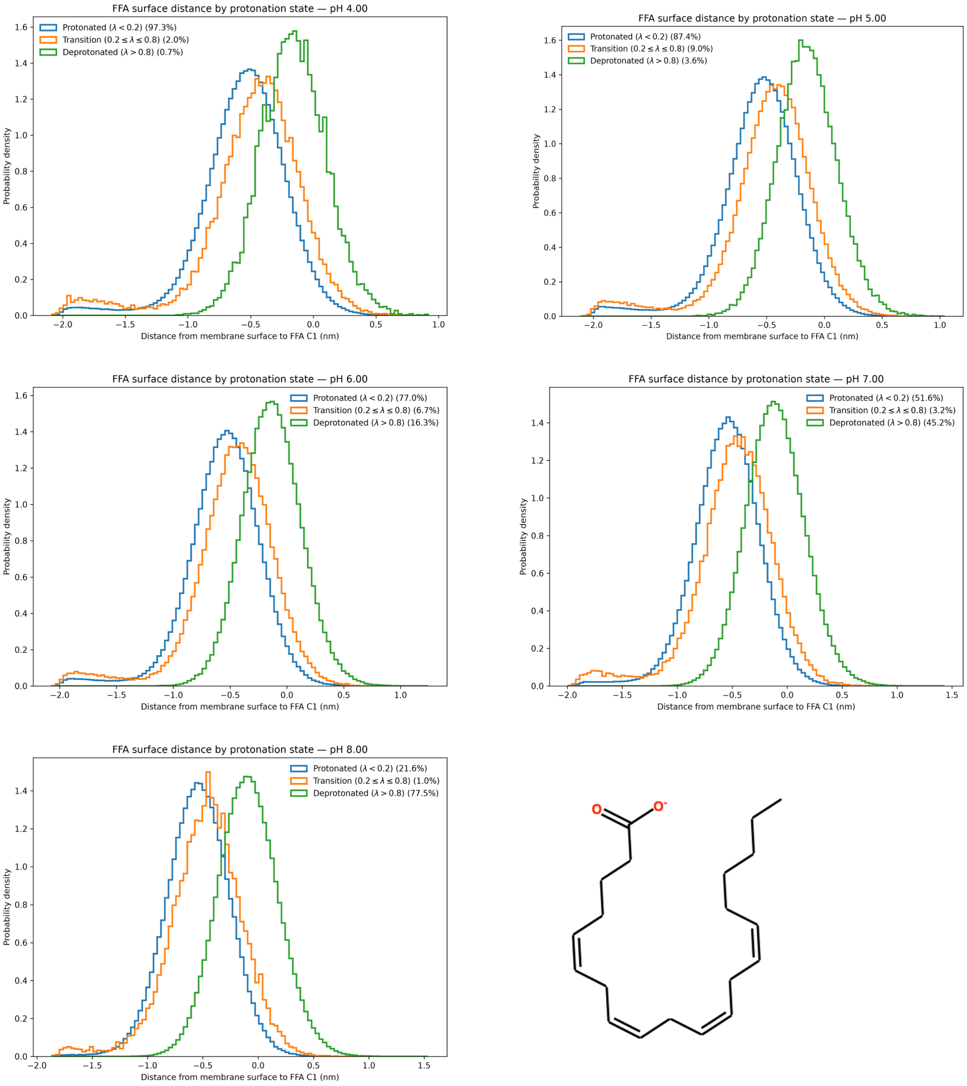



Figure 85: Histograms representing the position along the membrane normal of the Arachidonic acid head-group, for the different FFA populations (Protonated, deprotonated and the unphysical $\lambda$-coordinate states in between, defined as transition states). The histograms are normalized to have area=1 and to be all visible, the population % is still present in the legend.

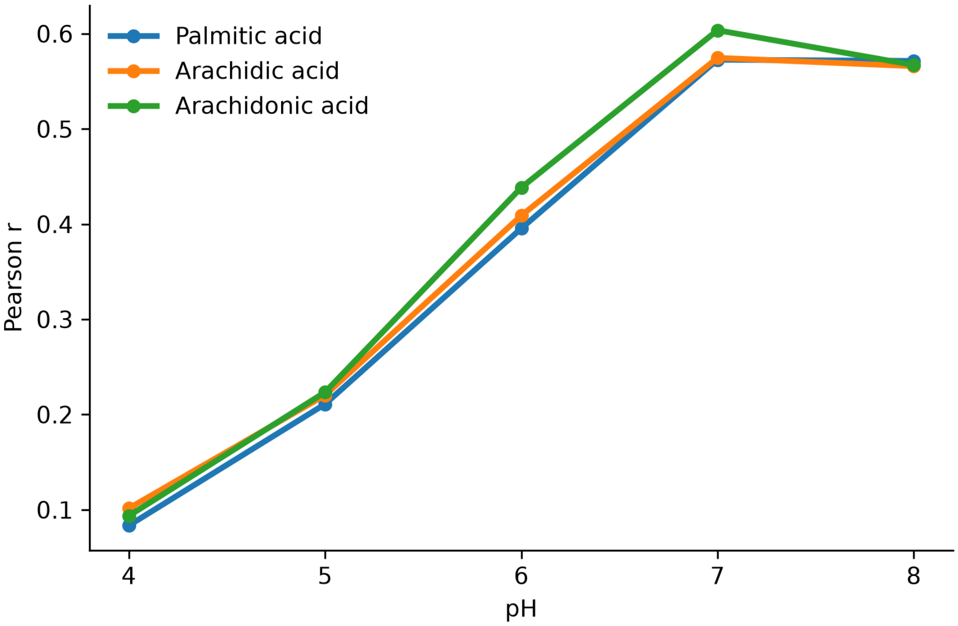



Figure 86: Pearson correlation between the value of the $\lambda$-coordinate and the position along the membrane normal of the FFA head-group, along the different pH values: notably the correlation becomes very strong once both states are significantly represented, hence the lambda coordinate explores the -0.15 to 1.15 (while at acidic pH the $\lambda \approx 0$ is prevalent)

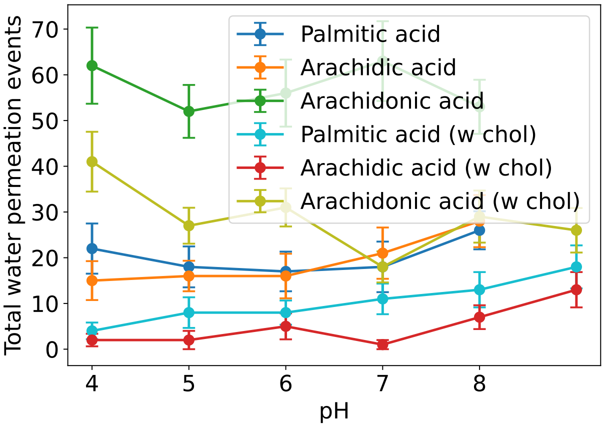



Figure 87: Water permeation events count (over the last 950ns of the 1 microsecond trajectories) for the FFA bilayers both in presence of DOPC only, or 2:1 DOPC:Cholesterol as host lipid mixture. It is clearly visible how cholesterol inclusion reduces the water permeability of the bilayer.

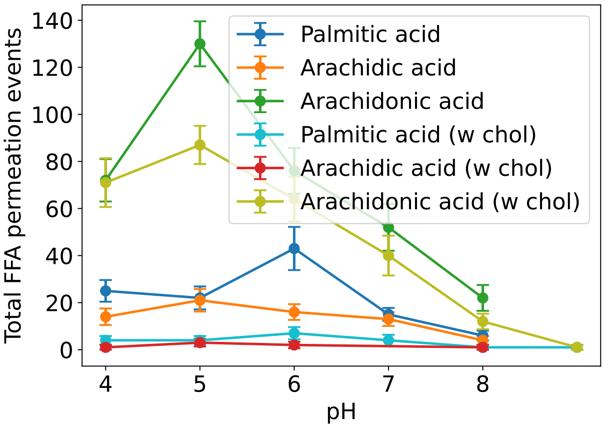


Figure 88: FFA leaflet flip-flop events count (over the last 950ns of the 1 microsecond trajectories) for the FFA bilayers both in presence of DOPC only, or 2:1 DOPC:Cholesterol as host lipid mixture. Cholesterol reduces and almost abolishes FFA flip-flop in the case of saturated FFA, whereas its effect is smaller and likely not significant (overlapping error bars) for Arachidonic acid, suggesting this effect is dependent on FFA saturation degree. The reduced flip-flop agrees with the lower $\mathrm{p}K_{\mathrm{a}}^{\mathrm{app}}$ both pointing to a reduction in the buried FFA population.

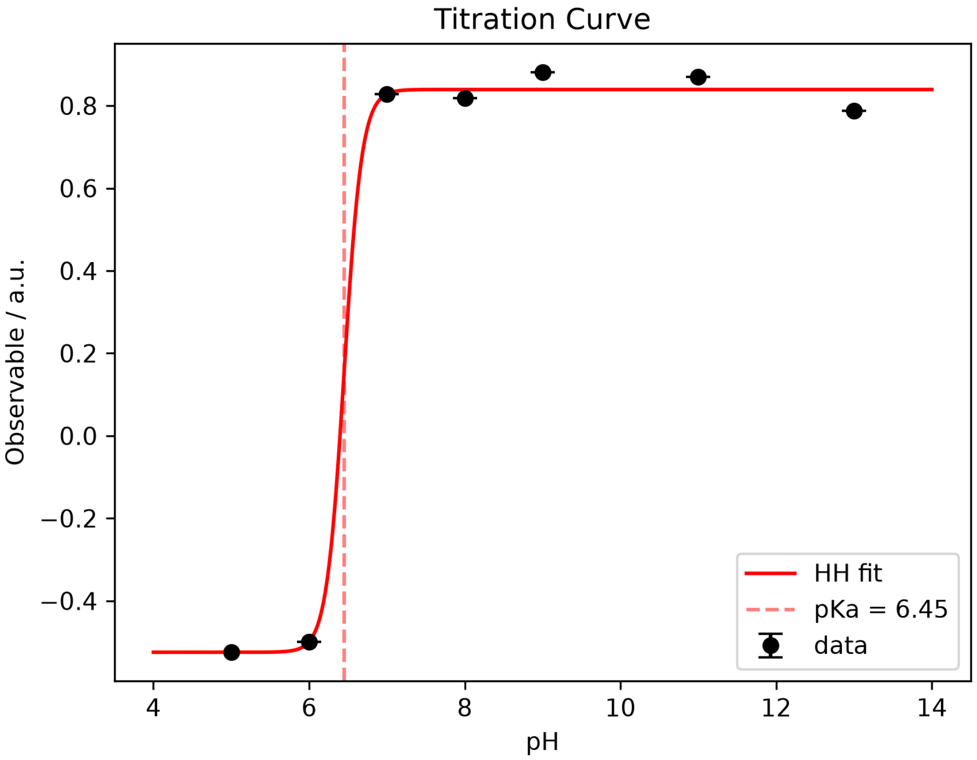


Figure 89: Titration curve of azelaoyl-PAF fitted using the COOH (Carbon atom C1 as reference) vs. Phoshporous atom of POPC distance between the peaks of the mass density profile. This measures how the prevalent population of PazePC localizes with respect of the POPC phosphate level. Negative values indicate that the COOH group is buried towards the membrane core (0.4 nm corresponds roughly to glycerol backbone level or slightly below), while positive value indicate exposure towards the bulk solvent.

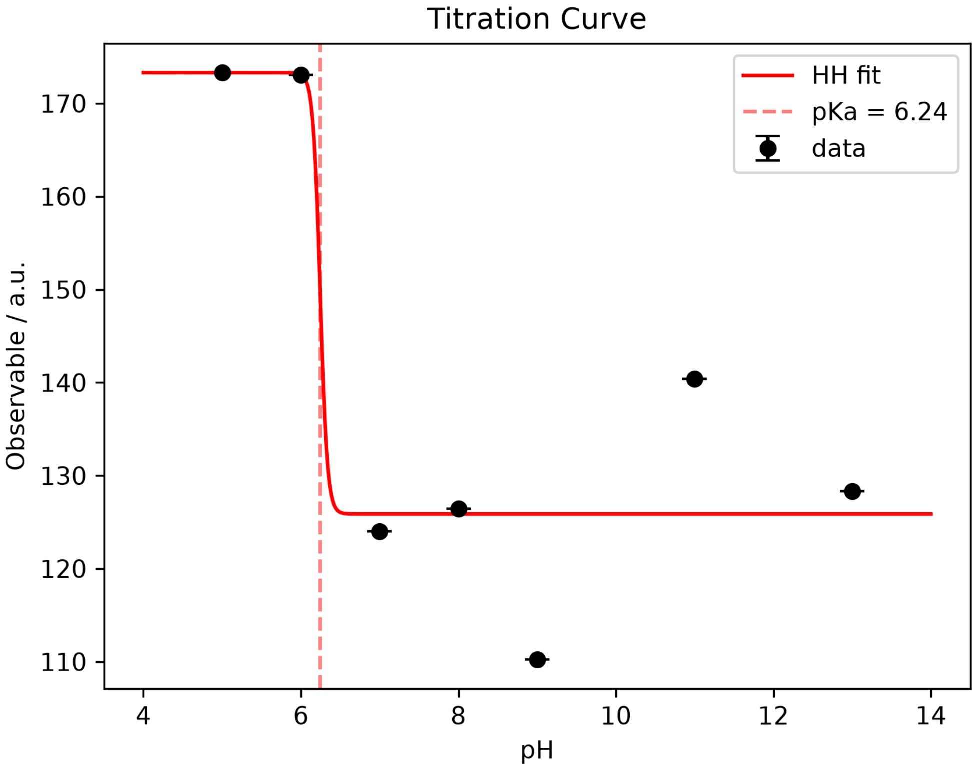


Figure 90: Titration curve of azelaoyl-PAF fitted using the area compressibility modulus of the membrane bilayer (the area compressibility modulus was calculated neglecting the first 200ns (20 percent of the simulation time) to let membrane area equilibrate, avoiding area drift to affect the compressibility modulus. The obtained p$K_{\mathrm{a}}^{\mathrm{app}}$is $\approx 6.2$ highlights that area compressibility reduction is consequential to pH changes.

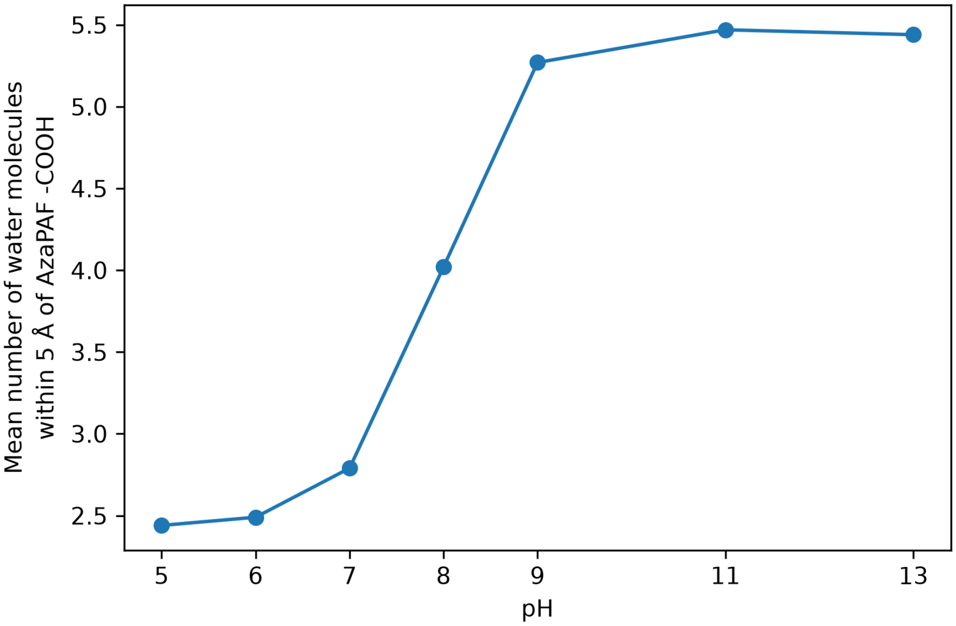


Figure 91: Number of water molecules, counted as the water oxygen atoms within a 5 Å radius from the C29 (carbon of the carboxylic group of azelaoyl-PAF), over the different simulated pH values. Hydration strongly increases upon deprotonation and exposure of the carboxylic moiety to the bulk solvent (acyl chain reversal), nevertheless there is still a notable amount of water molecules associated with the deeply buried carboxyl groups typical of the most acidic pH values (4-6), meaning that such polar groups in the membrane are likely contributing to the very high water permeability of the azelaoyl-PAF/POPC membrane at low pH values.

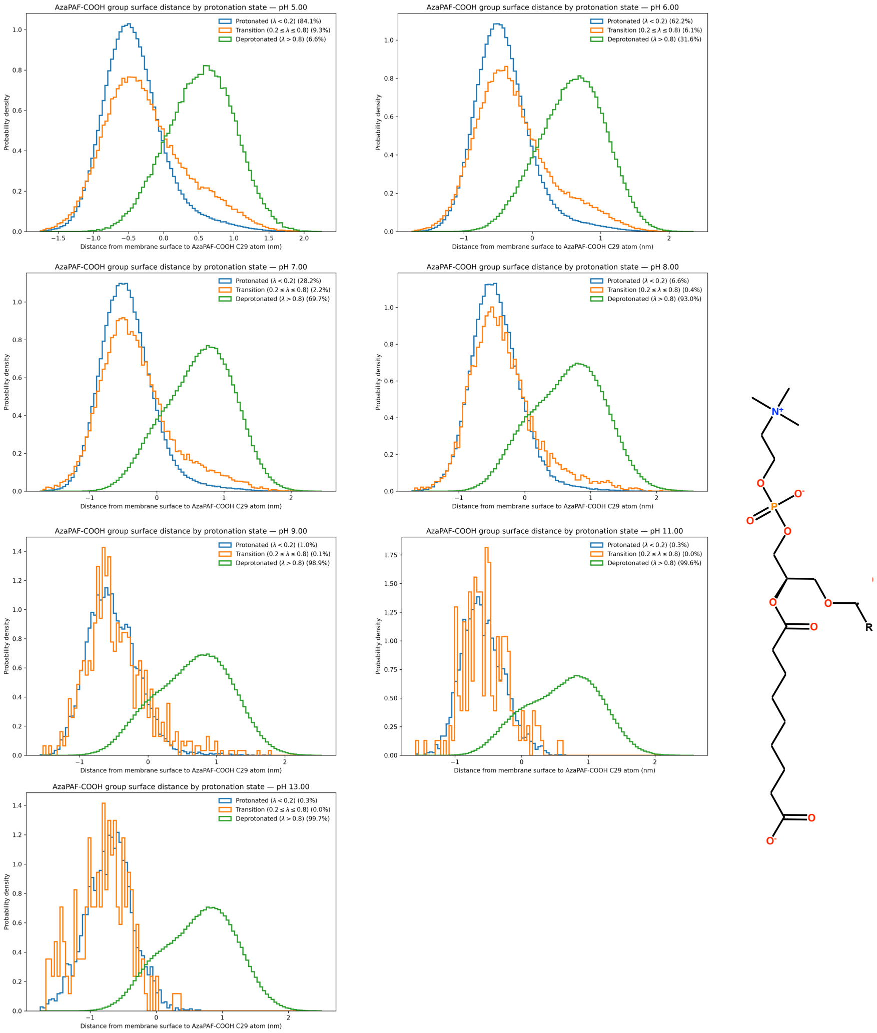


Figure 92: Histograms representing the position along the membrane normal of the Azelaoyl-PAF lipid carboxylic acid group, for the different Azelaoyl-PAF protonation states (Protonated, deprotonated and the unphysical $\lambda$-coordinate states in between, defined as transition states). The histograms are normalized to have area=1 and to be all visible, the population % is still present in the legend. For very high pH values, the sampling of the protonated state is very low ($\leq 1\%$), resulting in very rugged histograms for protonated and transiton states at pH $\geq 9$

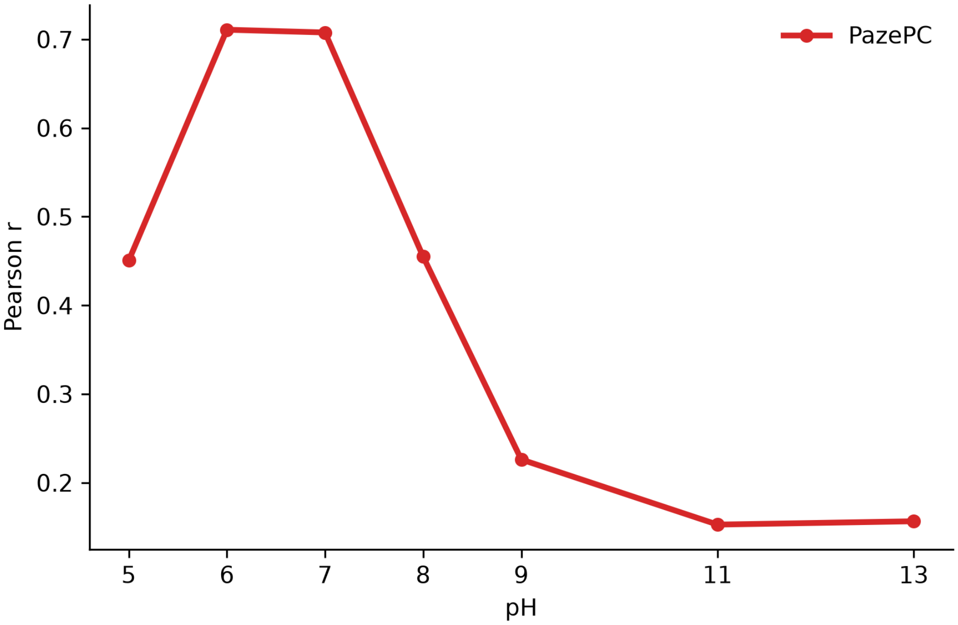


Figure 93: Pearson correlation between the value of the $\lambda$-coordinate and the position along the membrane normal of the Azelaoyl-PAF carboxyl group, along the different pH values: notably the correlation becomes very strong when both states are significantly represented, hence the lambda coordinate explores the -0.15 to 1.15 (while at basic pH the population with $\lambda \approx 1$ is strongly prevalent)

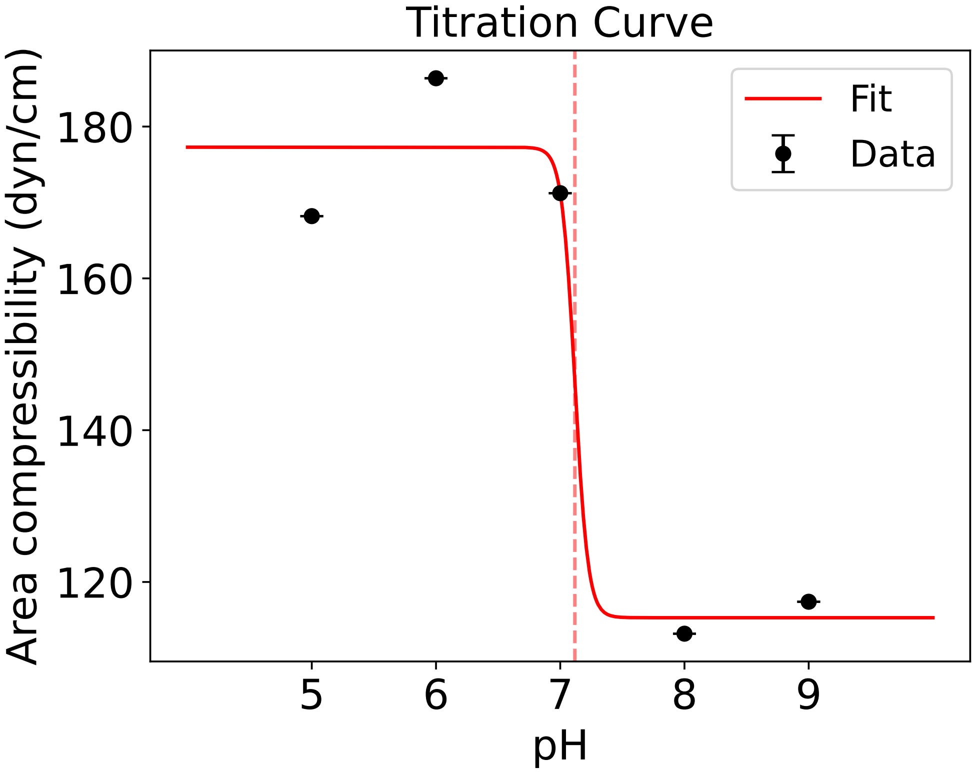


Figure 94: Titration curve of PazePC fitted using the area compressibility modulus of the membrane bilayer. The obtained $\mathrm{p}K_{\mathrm{a}}^{\mathrm{app}}$is $\approx$ 7.1 highlighting that area compressibility reduction is consequential to pH changes.

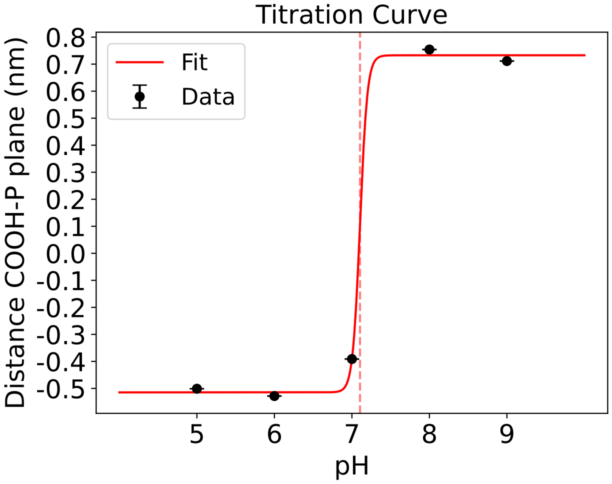


Figure 95: Titration curve of PazePC fitted using the COOH (Carbon atom C1 as reference) vs. Phoshporous atom of POPC distance between the peaks of the mass density profile. This measures how the prevalent population of PazePC localizes with respect of the POPC phosphate level. Negative values indicate that the COOH group is buried towards the membrane core (0.4 nm corresponds roughly to glycerol backbone level or slightly below), while positive value indicate exposure towards the bulk solvent. The obtained $\mathrm{p}K_{\mathrm{a}}^{\mathrm{app}}$is $\approx$ 7.1

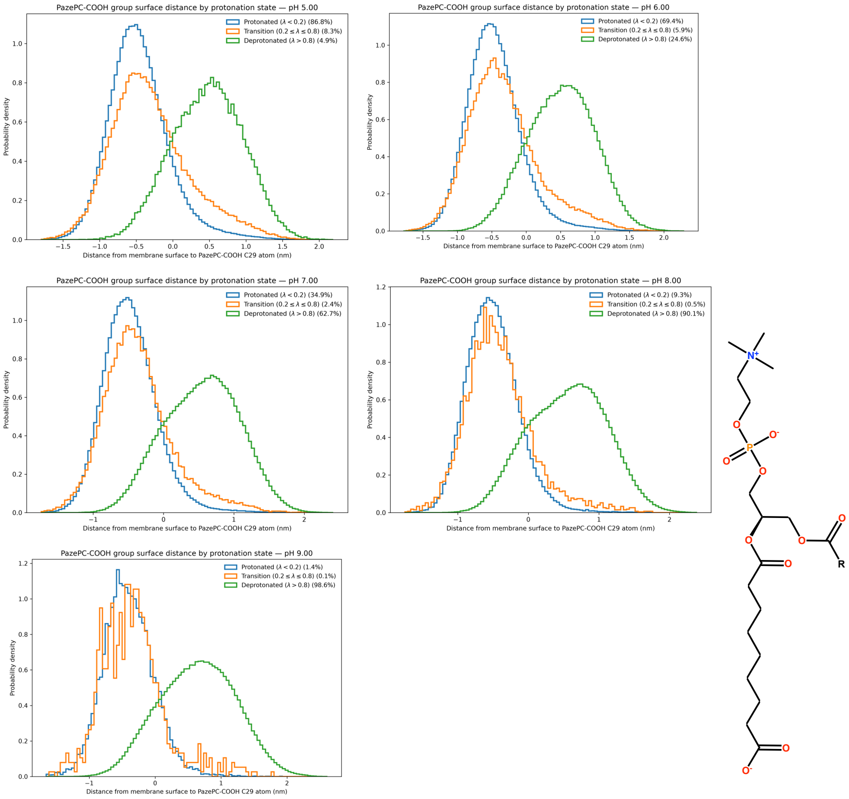


Figure 96: Histograms representing the position along the membrane normal of the PazePC lipid carboxylic acid group, for the different PazePC protonation states (Protonated, deprotonated and the unphysical $\lambda$-coordinate states in between, defined as transition states). The histograms are normalized to have area=1 and to be all visible, the population % is still present in the legend. For very high pH values, the sampling of the protonated state is very low ($\leq$ 1%), resulting in very rugged histograms for protonated and transiton states at pH $\geq$9

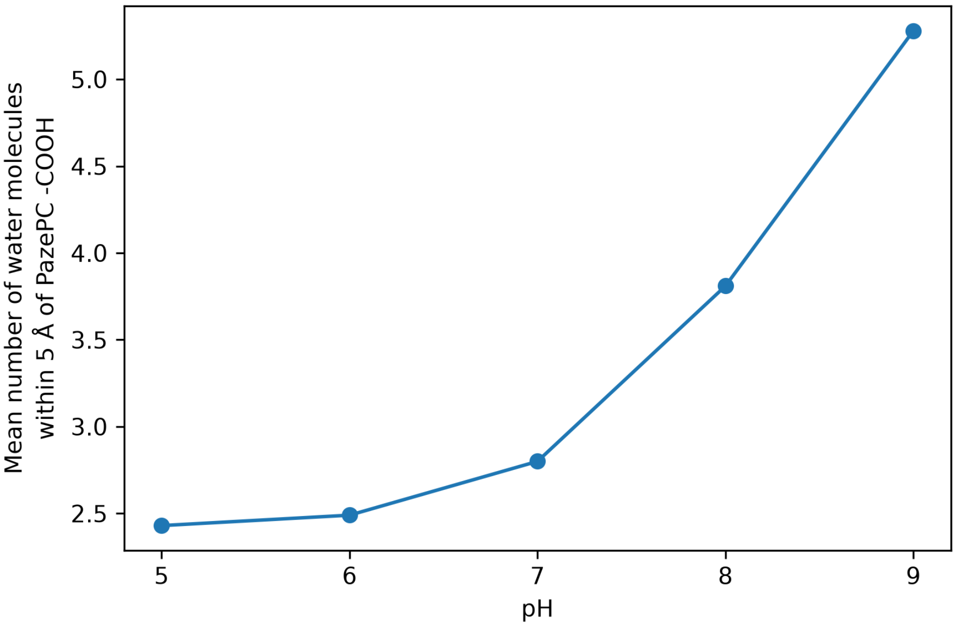


Figure 97: Number of water molecules, counted as the water oxygen atoms within a 5 Å radius from the C29 (carbon of the carboxylic group of PazePC), over the different simulated pH values. Hydration strongly increases upon deprotonation and exposure of the carboxylic moiety to the bulk solvent (acyl chain reversal), nevertheless there is still a notable amount of water molecules associated with the deeply buried carboxyl groups typical of the most acidic pH values (4-6), meaning that such polar groups in the membrane are likely contributing to the very high water permeability of the PazePC/POPC membrane at low pH values.

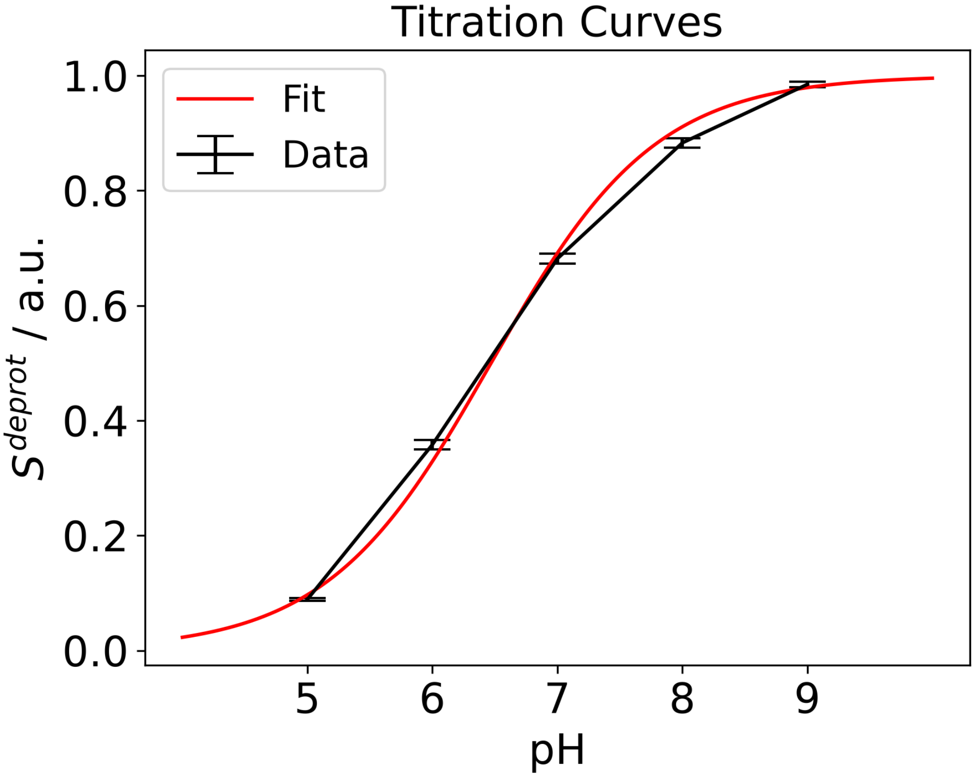


Figure 98: Titration curve of PazePC (30%) hosted by the mixture of POPC (40%) and cholesterol (30%).

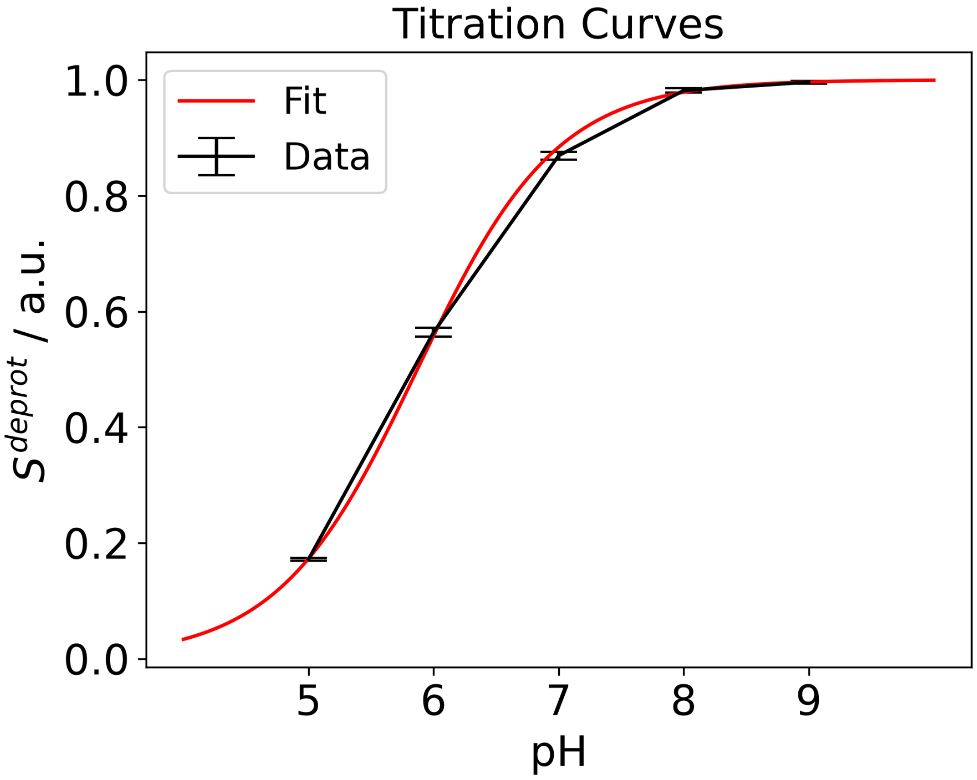


Figure 99: Titration curve of PGPC (1-palmitoyl-2-glutaryl-sn-glycero-3-phosphocholine, at 30% mol/mol concentration ) hosted by POPC, showing a p$K_{\mathrm{a}}^{\mathrm{app}}$of $5.87 \pm 0.02$.

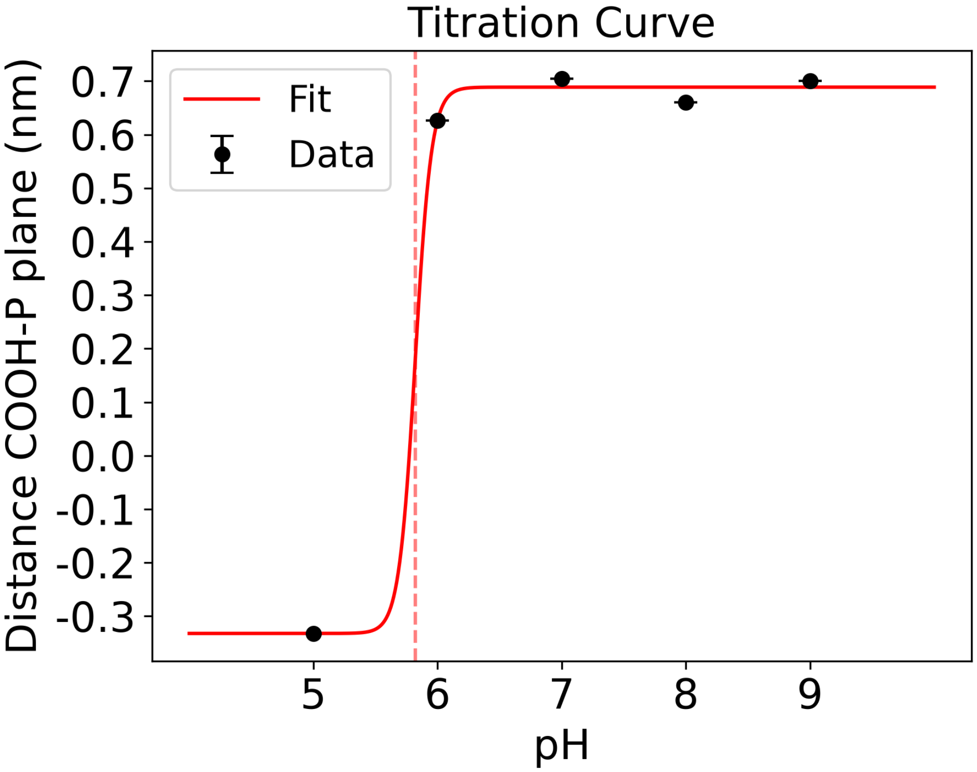


Figure 100: Titration curve of PGPC using the distance along the membrane normal between the mass density profile peaks of the titratable carboxyl group and the Phosphorous POPC atom. Negative values mean that the carboxyl group points towards the membrane core, whereas positive values mean that the carboxyl group snorkels towards the bulk solvent. The fitted $pK_a^{app}$ equates to $\approx 5.8$ highlighting that, also for the shorter glutaroyl tail, acyl chain reversal of carboxylated oxidized lipids is a shared mechanism.

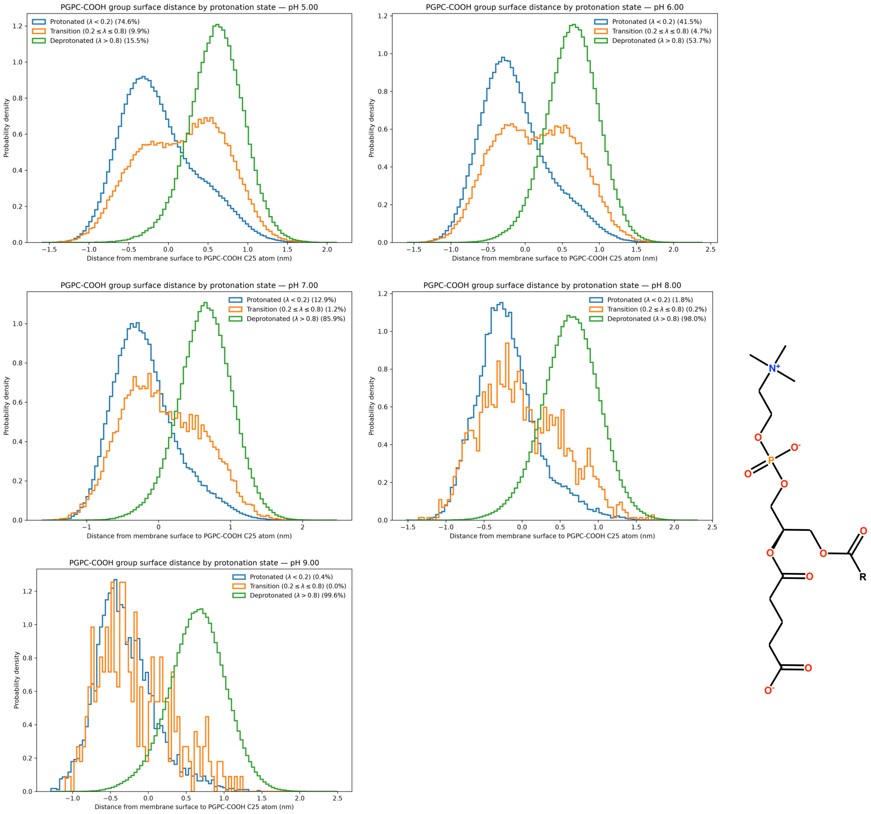


Figure 101: Histograms representing the position along the membrane normal of the PGPC lipid carboxylic acid group, for the different PGPC protonation states (Protonated, deprotonated and the unphysical $\lambda$-coordinate states in between, defined as transition states). The histograms are normalized to have area=1 and to be all visible, the population % is still present in the legend. For very high pH values, the sampling of the protonated state is very low ($\leq$ 1%), resulting in very rugged histograms for protonated and transiton states at pH $\geq$9

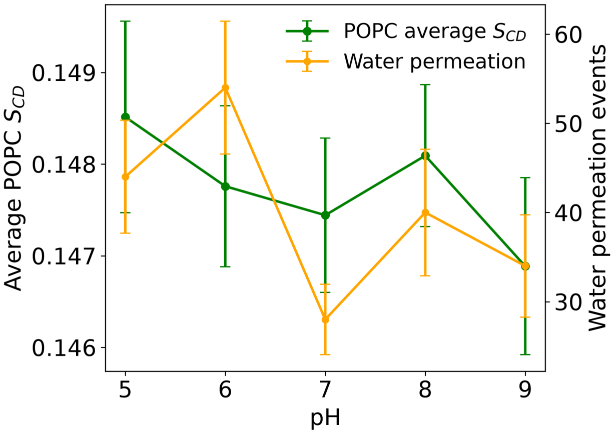


Figure 102: Water permeation and POPC (host lipid) $S_{CD}$ acyl chain order for the PGPC:POPC bilayer. The smaller glutaroyl chain does not embed deep in the membrane core and consequently is less capable in promoting water permeation. The smaller space occupied by the glutaroyl chain also means that POPC does not decrease its acyl chain order upon the glutaroyl chain snorkeling proper of neutral to basic pH values.

### Methods

Table 1: Composition of the simulated membrane systems, with the number of molecules for each individual components. Moreover for salt ($Na^{+}Cl^{-}$) we report the Molar concentration of the individual ion calculated using the number of water molecules (since a large fraction of the simulation box is occupied by membrane lipids, using water molecules number gives a better estimate of actual ionic strength).

| Titratable lipid | Titratable host lipid | Constant protonation host lipid | Na | Cl | BUF | TIP3P |
| --- | --- | --- | --- | --- | --- | --- |
| DOPA 20 | - | DOPC 180 | 30 (0.161) | 10 (0.054) | 31 | 10354 |
| DOPA 20 | - | DOPC 120 Chol. 60 | 25 (0.174) | 5 (0.035) | 31 | 7957 |
| LPA 20 | - | DOPC 180 | 47 (0.220) | 27 (0.126) | 31 | 11870 |
| DOPP 10 | - | DOPC 190 | 22 (0.132) | 12 (0.072) | 16 | 9216 |
| DOPP 10 | DOPE 94 | DOPC 96 | 20 (0.109) | 10 (0.055) | 25 | 10161 |
| POPI3P 10 | - | DOPC 190 | 41 (0.197) | 21 (0.101) | 16 | 11522 |
| POPI4P 10 | - | DOPC 190 | 41 (0.198) | 21 (0.101) | 16 | 11520 |
| POPI5P 10 | - | DOPC 190 | 41 (0.198) | 21 (0.101) | 16 | 11520 |
| POPI3P 10 | DOPE 96 | DOPC 94 | 36 (0.232) | 25 (0.161) | 16 | 8623 |
| POPI4P 10 | DOPE 96 | DOPC 94 | 41 (0.198) | 21 (0.101) | 25 | 11511 |
| POPI5P 10 | DOPE 96 | DOPC 94 | 41 (0.198) | 21 (0.101) | 25 | 11511 |
| POPE 60 | - | POPC 140 | 9 (0.042) | 9 (0.042) | 121 | 11875 |
| POPS 28 | - | POPC 172 | 14 (0.088) | 14 (0.088) | 43 | 8790 |
| POPS 30 | POPE 60 | POPC 110 | 7 (0.046) | 7 (0.046) | 46 | 8450 |
| Palmitic acid 80 | - | DOPC 120 | 9 (0.042) | 9 (0.042) | 121 | 11801 |
| Arachidic acid 80 | - | DOPC 120 | 9 (0.042) | 9 (0.042) | 121 | 11861 |
| Arachidonic acid 80 | - | DOPC 120 | 9 (0.042) | 9 (0.042) | 121 | 11801 |
| Palmitic acid 80 | - | DOPC 80 Chol. 40 | 9 (0.042) | 9 (0.042) | 121 | 11775 |
| Palmitic acid 80 | - | DOPC 80 Chol. 40 | 9 (0.042) | 9 (0.042) | 121 | 11775 |
| Palmitic acid 80 | - | DOPC 80 Chol. 40 | 9 (0.042) | 9 (0.042) | 121 | 11775 |
| Azeaolyl-PAF 60 | - | POPC 140 | - | - | 91 | 8995 |
| PazePC 60 | - | POPC 140 | - | - | 91 | 8823 |
| PazePC 60 | - | POPC 80 Chol. 60 | - | - | 91 | 11909 |
| PGPC 60 | - | POPC 140 | - | - | 91 | 9039 |
| BMP 200 | - | - | - | - | 301 | 23549 |

Table 2: Fitted parameters of the melting model (Eq. 1, main text). The 95% confidence intervals were estimated by bootstrapping entire simulation replicas ($N = 50{,}000$ resamples) and are reported symmetrically around the fitted values.

| **pH** | **k** | $\delta\mathbf{a}$ | $\mathbf{\Delta a}$ | $\delta\mathbf{a^g}$ | $\mathbf{a^0}$ | $\mathbf{T_m}$ |
|---|---|---|---|---|---|---|
| 5.10 | 0.657±0.128 | -0.003±0.002 | -0.109±0.015 | 0.001±0.002 | 0.129±0.714 | 320.189±0.572 |
| 7.00 | 0.459±0.251 | -0.001±0.002 | -0.119±0.071 | -0.000±0.002 | 0.469±0.566 | 318.845±1.722 |
| 8.00 | 0.380±0.193 | -0.002±0.002 | -0.129±0.058 | 0.000±0.003 | 0.313±0.966 | 317.273±1.923 |
| 9.00 | 0.420±0.150 | -0.001±0.003 | -0.131±0.068 | -0.000±0.004 | 0.466±1.336 | 316.668±1.875 |
| **pH** | **k** | $\delta\langle\mathbf{S_{CC}}\rangle$ | $\mathbf{\Delta}\langle\mathbf{S_{CC}}\rangle$ | $\delta\langle\mathbf{S_{CC}}\rangle^{\mathbf{g}}$ | $\langle\mathbf{S_{CC}}\rangle^{\mathbf{0}}$ | $\mathbf{T_m}$ |
| 5.10 | 0.639±0.130 | 0.001±0.001 | 0.075±0.008 | 0.001±0.000 | 0.174±0.144 | 320.213±0.607 |
| 7.00 | 0.471±0.196 | 0.001±0.001 | 0.088±0.034 | 0.001±0.001 | 0.236±0.230 | 318.637±1.579 |
| 8.00 | 0.375±0.207 | 0.002±0.001 | 0.100±0.053 | -0.000±0.002 | 0.465±0.713 | 316.556±2.040 |
| 9.00 | 0.451±0.227 | 0.001±0.001 | 0.086±0.048 | 0.001±0.002 | 0.254±0.598 | 316.629±1.469 |

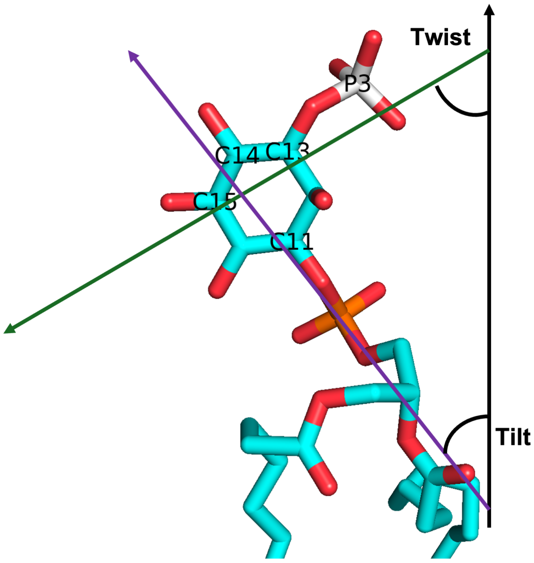


Figure 103: Scheme of the vectors observed for the PIxP conformational analysis: in green the vector“C11” $\rightarrow$ “C14”: the angle between the membrane normal (black arrow) and green vector is the tilt angle. Conversely the angle between the purple vector (“C13” $\rightarrow$ “C15”) is the twist angle.
